# A branching-process analysis of cancer relapse risk across treatment schedules

**DOI:** 10.64898/2026.12.30.777463

**Authors:** Rayan D. Peru, Johannes F. Medagbe

## Abstract

**Background:** Cancer relapses from rare cells that resist drugs or evade immune recognition, yet treatment schedules are usually judged by tumour burden and are rarely compared at equal drug exposure.

**Methods:** We built a stochastic branching-process model with eight cancer-cell genotypes defined by resistance to a cytotoxic drug, compensation of the growth cost of resistance and immune evasion, under cytotoxic, cytostatic and immune pressures. We compared constant, split, front-loaded and pulsed schedules on four objectives: escape of lineages arising during treatment, survival of cells present at the start, expected tumour burden at the end of treatment, and escape under a bone-marrow toxicity limit. We also extended the model to make predictions given a dynamic immune compartment and limited drug penetration in a large tumour.

**Mathematical Results:** Cancer relapse risk, measured in our model as the escape risk, is exactly additive across genotypes. We show that it is the sum of the number of cells of each genotype multiplied by the genotype weight. Tumours of equal burden but different clonal composition can therefore rank treatment schedules. For resistant lineages arising during treatment, constant drug administration is optimal at the equal drug exposure when the kill curve is concave. We proved this prediction for a single genotype and confirmed it in all simulations. For a single genotype already present at the start of treatment, front-loading is optimal when constraints depend only on total amounts. When multiple therapeutic agents share drug-free intervals rather than being alternated, the escape risk is higher at the same average killing pressure. If intermediate genotypes die out rather than expand, the expected number of newly established resistant lineages scales as *Nν*^*k*^, where *N* is the cancer cell number, *ν* is the mutation probability per division and *k* is the number of mutations needed. A poorly perfused region of a tumour wider than 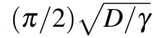, where *D* is cell diffusivity and *γ* the local net growth rate, is guaranteed to sustain a resistant population regardless of the treatment schedule. Drug penetration can therefore override the scheduling rules. Whether pulsed dosing is better under a bone-marrow toxicity limit depends on the relationship between the dosing period and the host recovery rate.

**Biological Implications:** Two tumours with the same burden can have different relapse risks and the risk varies with clonal composition. Splitting a fixed dose into smaller more frequent doses reduces the escape risk when the kill curve is concave. When pre-existing resistant cells are suspected, front-loading the drug concentration lowers the escape risk. An alternating schedule ensures that one drug is active while the other is paused and thus prevents escape in multiple therapies, especially when both drug concentration are low. A clinical trial that matches total drug exposure between schedules and estimates clonal composition can validate these predictions.

## 1 Introduction

Two cancer regimens can shrink a tumour to the same size yet leave very different odds of relapse, because relapse is driven by rare resistant or immune-evading cells, either present before treatment or arising during it. Trials nonetheless judge schedules by tumour burden, which the sensitive bulk dominates. In a previous phenotype-structured model of tumour progression under a cytotoxic drug, a high initial dose followed by sustained low dosing minimised mean burden, whereas maximal dosing at the end minimised final burden [4]. When cytotoxic and cytostatic drugs were combined, the schedule with a long constant phase followed by a short final phase showed the best outcome in terms of final burden [31]. The introduction of the elimination probability in the model’s objective changed the optimal strategies to continuous maximal dosing, no treatment, or treatment followed by a stop [39]. In a game-theoretic model of the interactions between cancer cells and the immune system, immunotherapy given before chemotherapy led to the most favourable outcome and optimised timing could further reduce the total dose [23]. Because these studies track the tumour burden, its final size or a single cancer population, they do not separate rare resistant cells present at the start from new resistant lineages that arise during treatment.

Alternative models score schedules by escape probability rather than burden. Branching-process models estimate the probability that resistance arises from a mutation under continuous or pulsed dosing [14] or under a general schedule with a toxicity constraint [15]. Others compare full administration of multiple therapies at once to sequential and alternating administration [6], and one measures how the time of the switch between treatments affects tumour extinction [28]. Each follows one population and one drug or drug pair. Optimal control has placed the extinction probability of a single tumour population inside a life-expectancy objective [39] and radiotherapy defines tumour control as the probability that no clonogenic cell survives [25]. In addition, trials cannot usually separate the effect of the dose from the effect of its timing. A pulsed schedule that also lowers the total dose cannot isolate what the timing contributed. For instance, the results on survival of the randomised intermittent schedules of BRAF and MEK inhibition in melanoma or of androgen deprivation in prostate cancer [3, 9, 20] reflect not only dose reduction but also changes in administration time.

We model biological dynamics in heterogeneous tumours under cytotoxic, cytostatic and immune pressure simultaneously, and write the escape risk as a sum over genotypes that is exactly linear in the genotype counts, under the independent-lineage approximation. The weights of the model generalise the reproductive values, which appear in invasion analysis as the left eigenvector of the mean matrix [2]^1^ and the adjoint in optimal control of cancer cell numbers [31]^2^. That eigenvector measures how much a cell of each type contributes to future generations, while the right eigenvector approximates the stable type distribution. We used the model’s results to identify the dosing schedule that minimises the escape probability of rare or new resistant lineages, with and without a toxicity limit.

Whether a constant or a pulsed schedule does better is classically a question of curvature. Jensen-type arguments showed that constant dosing maximises a concave response and uneven dosing a convex one, with unevenness helping a Hill response only below its inflection point [36]^3^. In experiments that involved different mouse cohorts, the convexity of the dose response predicted how fluctuations in the administered dose changed tumour response and promoted resistance [42]. Song and West [35] argues that if all cells share the same dose-response function and differ only by a scalar sensitivity, then for equal-mean schedules, the curvature-based ordering of schedules is preserved for any mixture of sensitivities. In other words, tumour composition does not change the best schedule. However, the outcome measured by the deterministic model of Song and West [35] was final tumour burden. Because cells with different genotypes respond differently to each type of pressure, tumour composition can change schedule ranking. We thus target a different outcome, the escape of resistant cells. We give curvature conditions for drug kill, drug arrest, immune killing and drug toxicity, each tied to a dose response that can be measured.

Our findings suggest that resistance acquisition to multiple pressures follows a sign rule. When double resistance is cheaper than the cost of two separate events of single resistance, the cell does better under simultaneous pressure. In contrast, when double resistance is disproportionately costly, the cell does worse under simultaneous pressure. The same sign rule appears in antimicrobial resistance, where the measured growth cost of double resistance is lower than the single costs predict [38, 41] and a hospital model found that combination therapy beats cycling except where double resistance arises fast and is much cheaper than the two single costs together [37]. The sign rule holds for reversible resistance but not for genetically fixed resistance. Spatial drug gradients also hasten resistance when low-drug pockets persist [17, 24]^4^. In cancer treatment, Primeau et al. [32] reported that the concentration of doxorubicin falls off with distance from vessels and promotes resistance. Finally, we derive the threshold width of a tumour sanctuary and show how the dose that clears it grows with depth.

## 2 Methods

### 2.1 Model Design

In our model, treatment acts on cancer cells through three pressures, also called channels. A cytotoxic drug raises the death rate of cells that are sensitive to it, whereas a cytostatic drug lowers the division rate of all cell types. Immune effectors kill cancer cells that still present antigen, at a rate that rises with the effector density and saturates. In the baseline configuration, one drug carries both the cytotoxic and the cytostatic effect, and immune pressure is held constant. Fig. 1 shows the pressures and genotypes.

**Fig. 1.**
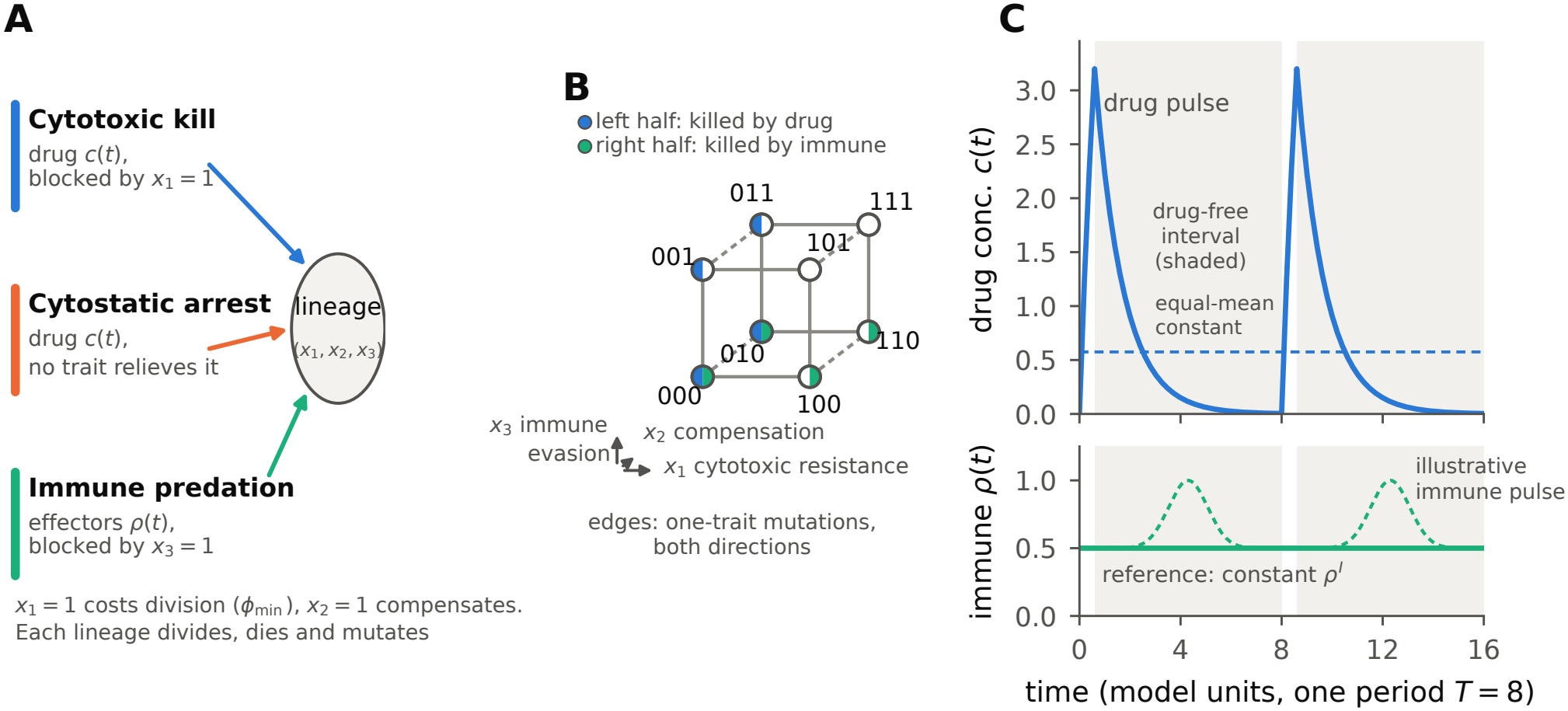
Model schematic. (A) Three pressures act on each cancer cell lineage. Cytotoxic kill is blocked by the resistance trait, cytostatic arrest is relieved by no trait, and immune kill is blocked by the immune-evasion trait. (B) The eight genotypes sit at the corners of a cube, joined by single-trait mutations. (C) One treatment period in model units under the reference schedule, showing the drug pulse and its drug-free interval against a constant reference immune pressure.

In the model, each cancer cell type carries three binary traits: the first confers resistance to the cytotoxic pressure and costs the cell part of its division rate; the second trait compensates that cost in cells that carry the first; the third enables at no growth cost immune evasion in particular through loss of antigen presentation^5^. The three traits determine the phenotype of the cell types at the corners of the cube for a total of eight possible genotypes. At each division, the parent cell keeps its genotype and adds one offspring which carries either the parent’s genotype with probability *m*_*gg*_ = 1 −*ν* or any of the three neighbours in the cube carrying single mutations with probability *m*_*gh*_ = *ν/*3. Without the drug in the system, cells with a specific genotype *g* divide at the rate *b*_*g*_ = *b* [*φ* (*x*_1_) + (1 − *φ* (*x*_1_))*x*_2_], with *φ* (0) = 1 and *φ* (1) = *φ*_min_.^6^

We assumed that rare cells do not change the drug level, crowding or immune state, so lineages founded by different cells evolve independently against a background set by the sensitive bulk and the schedule. A schedule is a time course of concentration in each pressure, produced from a dosing rate *r*(*t*) by one-compartment pharmacokinetics, *c*^′^ = −*K*_el_*c* + *r*(*t*). Using the model predictions, we compared three courses: constant administration, in which the drug runs without a break, pulsed administration, in which it is given as one or two boluses per period, and front-loading, in which it starts at a higher concentration and is tapered. Splitting a dose means dividing the same total into smaller and more frequent doses, which moves a pulsed course towards a constant one. Two schedules are at equal mean exposure when each pressure has the same time-averaged concentration. They are at equal mean hazard when each pressure produces the same time-averaged death rate, which differs from equal exposure whenever the dose response is curved.

### 2.2 Escape Probability And Model Calibration

A cell of genotype *g* = (*x*_1_, *x*_2_, *x*_3_) ∈ {0, 1} ^3^ divides at a rate *β*_*g*_(*t*) and dies at a rate *δ*_*g*_(*t*). Let *u*_*g*_(*t*) be the probability that one such cell present at time *t* founds a lineage that never dies out, so that 1− *u*_*g*_ is the chance that the lineage dies out, and let *M* = (*m*_*gh*_) be the matrix of offspring genotypes. Looking backward from the end of therapy, a lineage survives only if its founder divides before dying and leaves a descendant that itself survives.

This supplies the following rates and the backward equation of the model

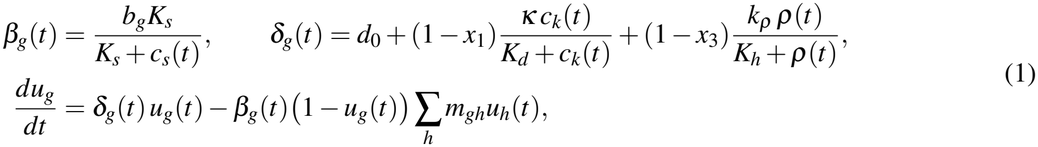

where *c*_*k*_ and *c*_*s*_ are the cytotoxic and cytostatic drug concentrations and *ρ* is the immune effector density. The cytotoxic and immune terms of *δ*_*g*_ are rates of death per unit time rather than fractions of cells killed, so a dose-response curve measured as the fraction killed over a fixed exposure has to be converted before its shape can be used here. For cells held at a constant concentration, the kill rate is the negative logarithm of the surviving fraction relative to an untreated control, divided by the length of the exposure.^7^ The weight of genotype *g* is *w*_*g*_ = −log(1− *u*_*g*_) and describes the relapse threat of a single cell of that genotype. For a tumour with *n*_*g*_ cells of genotype *g* at the start, the probability that no lineage escapes is *e*^−*R*^ with *R* = ∑_*g*_ *n*_*g*_*w*_*g*_. New resistant founders arising from the bulk of cells dividing add a second term built from the same survival probabilities. A new lineage that never dies out in this sense is said to become established.

The parameters of the baseline model are listed in Table 3 in Appendix A.1. The reference pulse administers the drug for 0.6 time units of each 8-unit period, with peak concentration 3.2 and mean 0.5748, and the probability per division that a daughter cell differs from its parent in one of the three traits is *ν* = 10^−2^. This is a probability of switching phenotype rather than a per-base mutation rate, because a trait can change by point mutation, by loss of the chromosome region that carries the gene or by a change in the expression of that gene [12]. These parameters were chosen so that in the absence of drug, a sensitive visible cell dies at rate *d*_0_ + *k*_*ρ*_*ρ/*(*K*_*h*_ + *ρ*) = 0.1 + 0.45 = 0.55 = *b*. The equality of the birth and death rates of sensitive visible cancer cells ensures that they have zero net growth rate or are exactly critical. This applies not only to cells with genotypes (0, 0, 0) and (0, 1, 0) but also to cells with the genotype (1, 1, 0) because for *x*_1_ = 1, *x*_2_ = 1, the cost is fully compensated and *b*_*g*_ = *b*. In our model, sensitive cells therefore neither expand nor shrink on their own, so differences between schedules cannot be attributed to the growth or shrinkage of the tumour before treatment but to the traits themselves, the division penalty paid by uncompensated resistant cells and the advantage gained by immune evasion, and to the timing, peak and trough of the dosing schedule. Appendix A.3.4 discusses the changes that take place when the untreated background is subcritical.

### 2.3 Schedule Comparison On The Baseline And Extended Model

Dosing schedules were evaluated against four objectives: (1) escape of lineages arising during treatment, (2) survival of cells present at the start, (3) expected tumour burden at the end of treatment, and (4) escape under a bone-marrow toxicity limit. Because all four objectives are derived from the same genotype-specific rates, and the escape objectives share the composition-weighted risk, we present the results by mechanism rather than objective.

We also extended the model to large tumours, vascular units in which drug falls off from blood vessels (Appendix A.3), and a dynamic immune compartment with bone-marrow toxicity (Appendix A.4). In that compartment, tumour-specific CD8 T cells pass from self-renewing progenitors to effectors, then reversibly to a dysfunctional state and from there to terminal exhaustion. The compartment also mirrors the activation of suppressor cells by drug-killed cancer cells, anti-PD-1 blockade of progenitors and drug depletion of T-cell pools. The resulting immune pressure *ρ*_eff_, scaled to 0.5 before treatment, replaced *ρ* in the death rate of cells with immune-visible genotypes. In the bone-marrow model of Friberg et al. [16], drug-suppressed precursors matured through three transit compartments into circulating neutrophils, with a docetaxel neutrophil transit time estimated at 88.7 hours by Puisset et al. [33]^8^.

No single dataset supplies all those parameters. Some were extracted from doxorubicin pharmacokinetics, others from docetaxel bone-marrow transit, mouse T-cell kinetics and prostate PSA growth. They are scenario values that bound realistic recovery regimes rather than a fit to a single patient. In particular, drug clearance and tumour growth in the baseline parameters cannot both match clinical values. We therefore report recovery results on two timescales with Θ the number of days per model unit. At Θ = 21*/*8, the drug matches a 21-day doxorubicin cycle, with a half-life of 2.0 days, and tumour growth is fast. At Θ = 10.9 (close to the prostate PSA kinetics), tumour growth is realistic and the drug clearance is slow with a half-life of 8.4 days and an 87-day period. The two timescales differed by about a factor of four in the ratio of drug elimination to tumour growth, and we did not reconcile them in this study. A result that holds at both does not vary with the choice, and one that changes depends on the ratio of the cycle length to the host recovery. At Θ = 10.9 the dosing period is 23.6 neutrophil transit times, far from the range of about four to eight where the ranking of schedules differs (Fig. 8 in Section 3.5.3). Appendix A.4.2 lists the derived rates and intervals at each value, and Appendix A.5 details the numerical analysis.

## 3 Results

### 3.1 Composition-Weighted Risk Analysis

#### 3.1.1 Immune-Evading Cancer Cells Are More Likely To Escape And Establish Resistant Lineages Than Drug-Resistant Cells

While drug-resistant and immune-evading cells are rare, each founds in our model a lineage whose fate does not depend on the other. A tumour escapes extinction unless every lineage it contains dies out, so the probability of no escape is a product over cells. Its negative logarithm, the risk *R* = ∑_*g*_ *n*_*g*_*w*_*g*_, is therefore exactly linear in the number of cells of each genotype (Theorem 1). Two tumours of equal size can carry very different risks, because aggregate burden hides the weight of each genotype.

Our risk analysis shows that an immune-evading cancer cell is far more dangerous than a drug-resistant one because the action of the drug eventually stops while the immune system stays active. Once the drug is cleared, a cell invisible to the immune system expands unchecked whereas a visible drug-resistant cell stays pinned down by T cells and other immune effectors. It escapes extinction only if a descendant also acquires an immune-evasion mutation. In the untreated background of the baseline model, the weights of these genotypes span four to five orders of magnitude (Fig. 2A). We define the weight *w*_*g*_ as the future relapse threat of a single cancer cell with genotype *g*, and it reduces to an ordinary reproductive value when survival probabilities are small (Theorem 6).

**Fig. 2.**
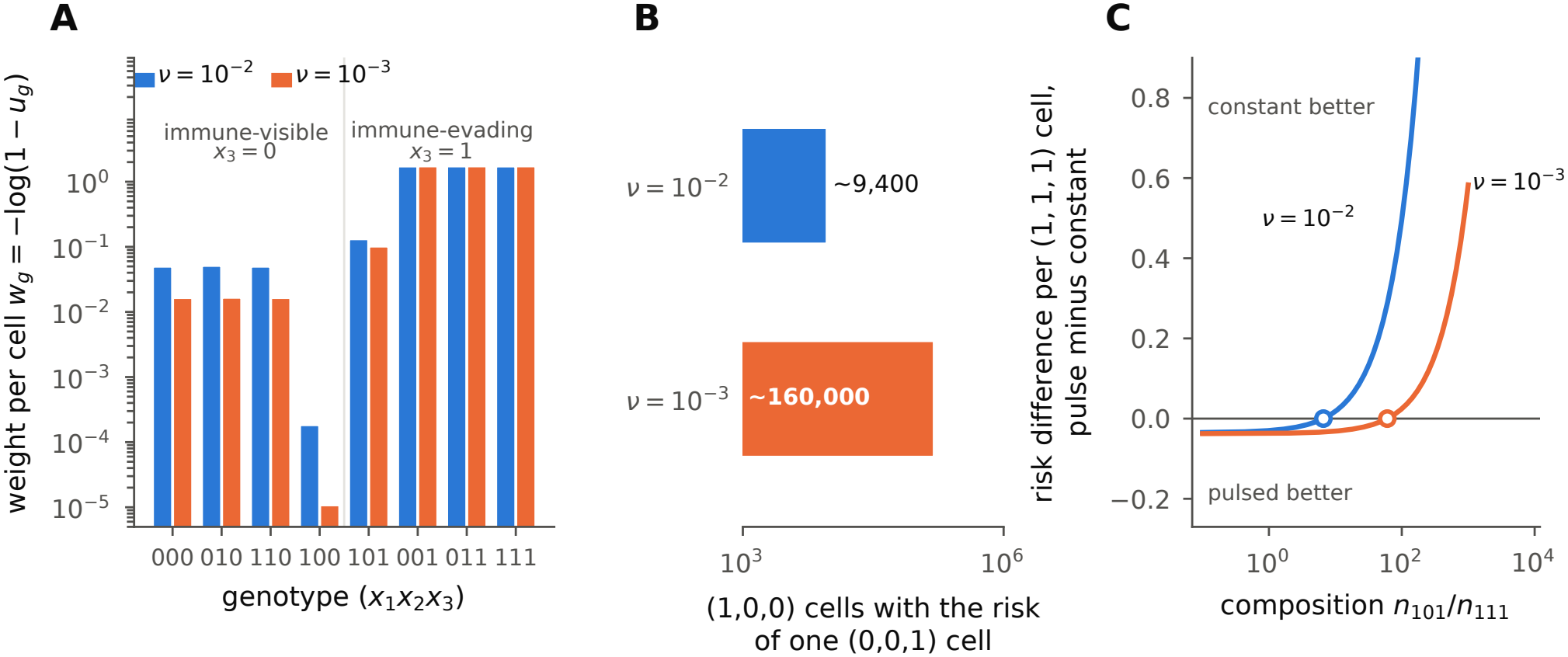
Composition sets the risk. (A) Weight per cell of each genotype (*x*_1_*x*_2_*x*_3_) in the untreated background of the baseline model at two mutation probabilities. (B) Number of visible and uncompensated drug-resistant cells that carry the risk of one immune-evading cell. (C) Risk under the pulsed schedule minus risk under the constant schedule at equal mean, for cells present at pulse onset with drug starting from zero, against the ratio of two genotypes. Below zero the pulse is better.

One immune-evading cancer cell then carries the risk of about 9,400 cells that are drug-resistant, uncompensated and visible to the immune system at *ν* = 10^−2^ and about 160,000 at *ν* = 10^−3^ (Fig. 2B). A slower rate of mutation makes the transition to the drug-resistant genotype harder, and immune-evading cancer cells dominate.

#### 3.1.2 Composition-Based Analysis Points To The Schedule With The Lowest Risk

Given that the probability that all lineages eventually die out is a martingale (Theorem 4), the expected risk of the cells never falls as a course proceeds and a treatment schedule lowers risk only through the weights of the cells present at a specific time. Two treatment schedules compete through the genotypes each suppresses best because risk is a weighted sum of cell counts. Schedule *a* beats schedule *b* exactly when 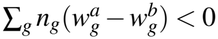. Our composition-based analysis revealed that only relative proportions decide the winning schedule and shrinking a tumour in proportion leaves the schedule ranking unchanged. Take a mixture of cells that are drug-resistant and also immune-evading at pulse onset, some uncompensated and some compensated. In the baseline model, the uncompensated and compensated genotypes respond to the same mean drug exposure in opposite directions, with Δ*w*_*U*_ *>* 0 for the *n*_*U*_ uncompensated cells and Δ*w*_*C*_ *<* 0 for the *n*_*C*_ compensated ones. The risk difference between the pulsed schedule and the constant schedule at equal mean drug exposure is

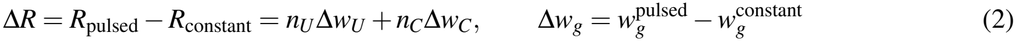

If the compensated genotype dominates the mixture, Δ*R <* 0 and the pulsed schedule carries the lower escape risk. If the uncompensated genotype dominates, Δ*R >* 0 and the constant schedule does. The difference vanishes at a ratio *n*_*U*_ */n*_*C*_ of 6.6 at a mutation probability of 10^−2^ and 60 at 10^−3^, so the pulsed schedule wins at equal mean only when the uncompensated cells are fewer than about 6.6 to 60 times the compensated ones (Fig. 2C). Averaged over the phase at which new cancer cells arise, the pulsed schedule loses for every genotype.

#### 3.1.3 Extra Drug Kill Does Not Reduce The Relapse Odds

Regardless of the schedule adopted, extra drug kill pays off only when cure is still realistic. Once a large resistant clone makes relapse nearly certain, extra kill of the sensitive clones by the drug barely changes the outcome. We established that extra kill of cancer cells of a specific genotype at a given time is worth the expected number of such cells in a course that succeeds times the odds that one of them would otherwise escape (Theorem 8).

Following that logic, the risk carried by a subclone just below a sequencing detection limit is bounded by the detection threshold multiplied by the genotype weight, and is not zero (Corollary 3).

The risk linearity holds when drug-resistant cancer cells represent a small fraction of the local population with rare lineages evolving independently. Theorem 43 bounds the error of this independence for large tumours when the environment is set by the bulk. When resistant clones alter their environment through crowding, antigen load or drug use, or when clearing the sensitive bulk releases them from competition, risk becomes nonlinear and tumours of equal burden can swap rank as burden falls. The statement that one more cycle never raises any weight (Corollary 25) also assumes that treatment worsens the rates of every genotype. Chemotherapies that remove immune effectors violate this, and immune-visible drug-resistant cells can then gain weight with further cycles (Section 3.5.3).

### 3.2 Schedule Comparison On The Baseline Model

#### 3.2.1 Constant Administration Reduces Escape Risk When The Kill Curve Is Concave

We first compared treatment schedules by averaging the escape probability over the phase at which resistance is developed by cancer cells. Because the probability of escape of each genotype varies with the schedule, the best schedule has to be assessed genotype by genotype.

Fig. 3 contrasts the drug exposure schedule with the dose-response curve. The first shows how the drug concentration varies over time, the second the kill achieved at a particular concentration. When treatment is ongoing, mutant clones emerge at random phases of the cycle. Regardless of the schedule, for a genotype whose division rate is not affected by the drug (cytotoxic drug), we showed that the mean survival rate over the phase where resistance arises is ⟨*u*⟩ = 1− ⟨*δ*⟩ */β*, provided ⟨*δ*⟩ *< β*, and is zero otherwise (Theorem 13). The schedule enters this expression only through ⟨*δ*⟩, so two schedules of equal mean exposure are ranked by their mean kill alone and the direction of the comparison follows from the curvature of the kill curve rather than from the division rate or the baseline death rate. On the constant schedule, the kill of cancer cells by the drug is constant over time. When the kill effect saturates (concave dose-response), more administration of the drug does not serve any purpose and only wastes it. The effect is stronger under the pulsed schedule, where the peaks of drug concentration are wasteful when the dose response is concave. We concluded that the constant schedule performs better than the pulsed schedule at fixed mean exposure. The finding reverses when the dose-response curve is convex. Spikes of drug concentration under the pulsed schedule then do more to prevent escape than constant exposure does.

**Fig. 3.**
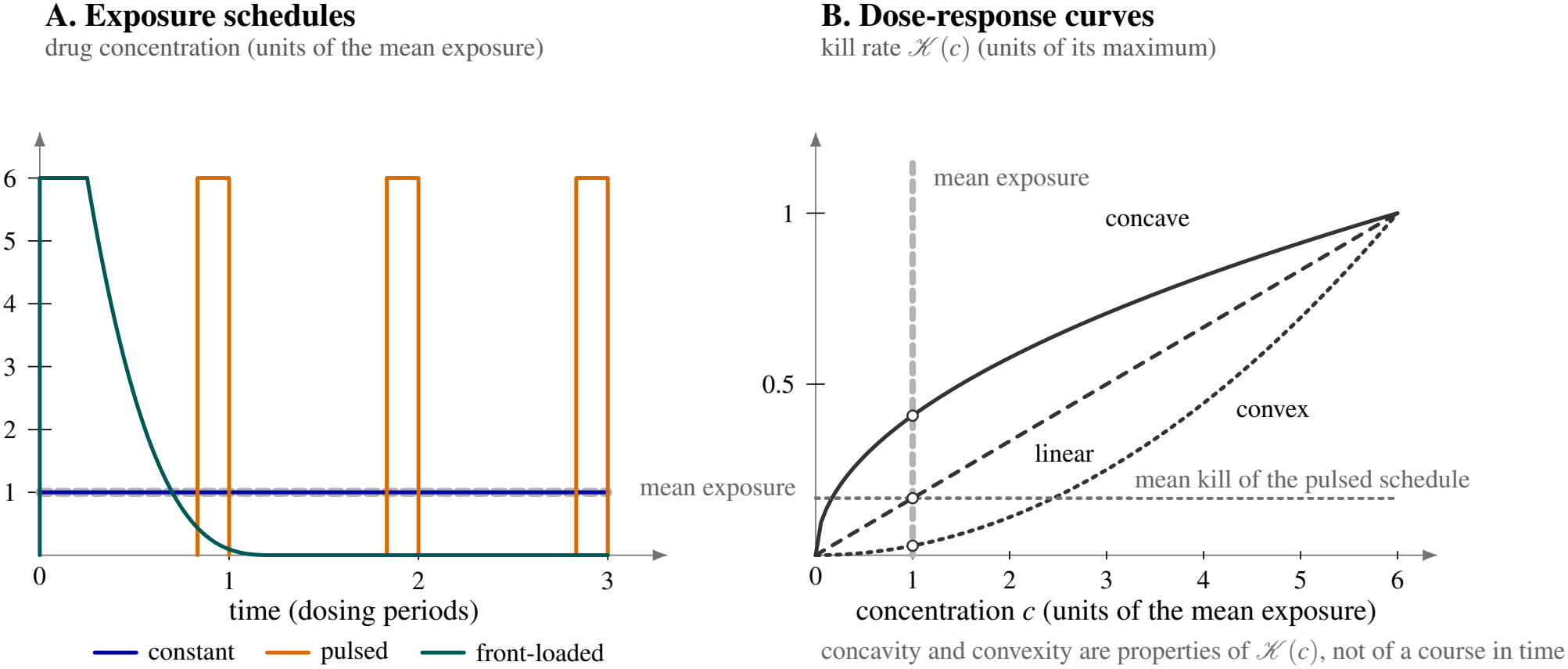
Exposure schedules and dose-response curves. (A) Drug concentration over three dosing periods at equal total dose, in units of the mean exposure: constant, one bolus at the end of each period, and a front-loaded course that holds the same peak at the start, tapers and stops. (B) Kill rate *K* (*c*) against concentration for a concave, a linear and a convex dose-response, each normalised to the same maximal kill at the highest concentration shown. The vertical axis of A is the horizontal axis of B. Hollow dots mark the kill of the constant schedule and the dotted line the mean kill of the pulsed schedule. Averaging *K* over a course gives each schedule its own dose-response curve, kill against mean exposure: for a fixed mean exposure, spreading the concentration about it lowers that curve for a concave *K*, raises it for a convex *K* and leaves it unchanged for a linear one, the size of the move being set by the duty, the peak and the taper. Front-loading, in contrast, is ranked by the timing of its doses (Section 3.2.2), and concavity and convexity describe *K* (*c*) and not a course in time.

In contrast, a cytostatic drug slows division and stretches the mean waiting time 1*/β* between divisions. The dose-response curve shows the arrest effect of the drug instead of the kill effect. At fixed mean exposure, the constant schedule minimises average survival when the mean time between divisions, 1*/β*, is a concave function of exposure, and maximises it when the division rate *β* is a concave function of exposure (Theorem 15). For three starting tumour compositions, the constant schedule carried no more risk than the pulsed schedule and cleared the bulk faster. Across all eight genotypes, this relationship held at seven mean exposures from a quarter to three times the reference exposure, though no proof covers the complete set of configurations. A local search over different periodic schedules of equal exposure also found none better (Appendix A.5).

#### 3.2.2 Front-Loading Is Favoured Over Constant Administration When Resistant Cells Are Present Before Treatment

We turn next to the three remaining objectives: resistant cancer cells present before treatment, expected tumour burden at the end of the course, and escape under a bone-marrow toxicity limit. If we consider only cancer cells having the same genotype and present at the start of the treatment (single-genotype scenario), the order in which the drug is given matters (Theorem 27). Every day such a cell survives is another chance to found a larger family tree, so an early drug dose lowers growth over the remaining course while a late one acts briefly. When the constraints do not depend on timing (the total dose over the course, the total dose per pressure channel and the maximum dose per administration), the doses can be reordered freely. Sorting the doses of each pressure channel from largest to smallest and treating all channels together does not increase the survival rate, and can lower it. We showed that no schedule can beat its front-loaded rearrangement if we consider only the evolution of the drug concentration over time. Sorting the doses in descending order improves the pulsed schedule and brings it close to front-loading. The constant schedule is a special case because it is already nonincreasing. The rationale is that if only the cytotoxicity channel is acted on and the kill effect is both strictly increasing (*K*^′^(*c*) *>* 0) and concave (*K*^′′^(*c*) *<* 0), an optimal dose profile must be nonincreasing. This is a necessary condition only and does not prove that an optimum exists or is unique (Proposition 29). The optimal dose profile therefore combines some of three features: a stretch at the dose cap, a smooth taper and a stop. In a single-genotype scenario, expected tumour burden at the end of the course depends only on the integrated kill effect of the drug when arrest is fixed (Proposition 30).

Our findings in the single-genotype scenario assume that the division rate of cancer cells is constant or varied only by a cytostatic drug, which is also held fixed. When the division and death rates both fluctuate, their covariance enters the phase average and the order of the relationship between the schedules can reverse. The constraint of bone-marrow recovery between doses can also negate the superiority of the front-loading schedule over the pulsed schedule. Weekly administration of docetaxel is the clinical form this exception would take^9^. Our model predicts that the front-loading schedule at equal total dose helps whenever most of the escape risk sits in cells present from the start of the treatment. The gain depends on how the taper is chosen. We summarised treatment recommendations for the best outcome given a specific objective in Table 1.

**Table 1.** Decision map for treatment scheduling by objective. The curvature is that of the kill response, except in the last row, where it is that of bone-marrow suppression and the pulsed schedule wins only when the dosing period is no longer than about four to eight neutrophil transit times.

| Objective | Dose-response | Optimal treatment schedule |
|---|---|---|
| Prevent establishment of resistant lineages arising during treatment | Concave | Constant schedule |
|  | Convex | Pulsed schedule |
| Target resistant lineages present before treatment | Concave | Front-loading schedule |
|  | Convex | Front-loading schedule |
| Reduce mean burden at the end of the treatment course | Concave | Constant schedule |
|  | Convex | Pulsed schedule |
| Limit escape risk under a bone-marrow toxicity limit | Linear | Constant schedule |
|  | Concave | Pulsed schedule |

### 3.3 Curvature Thresholds And Toxicity Limits On The Extended Model

We recall that the best treatment schedule depends on the shape of the dose-response curve. As established in Section 3.2.1, a concave dose-response gives diminishing returns because the peaks of the pulsed schedule spend the drug at levels where it achieves little kill of cancer cells. In contrast, a convex dose-response rewards higher concentration of the drug. With the kill rate of the drug taken as 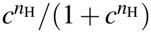 on one genotype, where *n*_H_ is the Hill exponent of that rate, the constant schedule wins for every concave kill, *n*_H_ ≤1. The pulsed schedule wins only for convex kill at mean exposure low enough to keep the pulse on the convex part of the curve and the boundary lies between Hill exponents of about 1.3 and 2.5 (Fig. 4A). Read instead as the rate implied by a fixed-exposure assay (Section 2), the same measured curve stays convex to a higher concentration and the boundary falls, to about 1.5 at duty 0.25 and about 1.3 at duty 0.5 at the reference mean exposure. The sign of the relationship between pulsed and constant schedule was proved for *n*_H_ ≤ 1 and for convex kill over the whole range, and we computed it numerically at the boundary (region where the sign changes). For a drug with cytostatic effect, the computed boundary lies between the two regions covered by Theorem 15 (Fig. 4B).

**Fig. 4.**
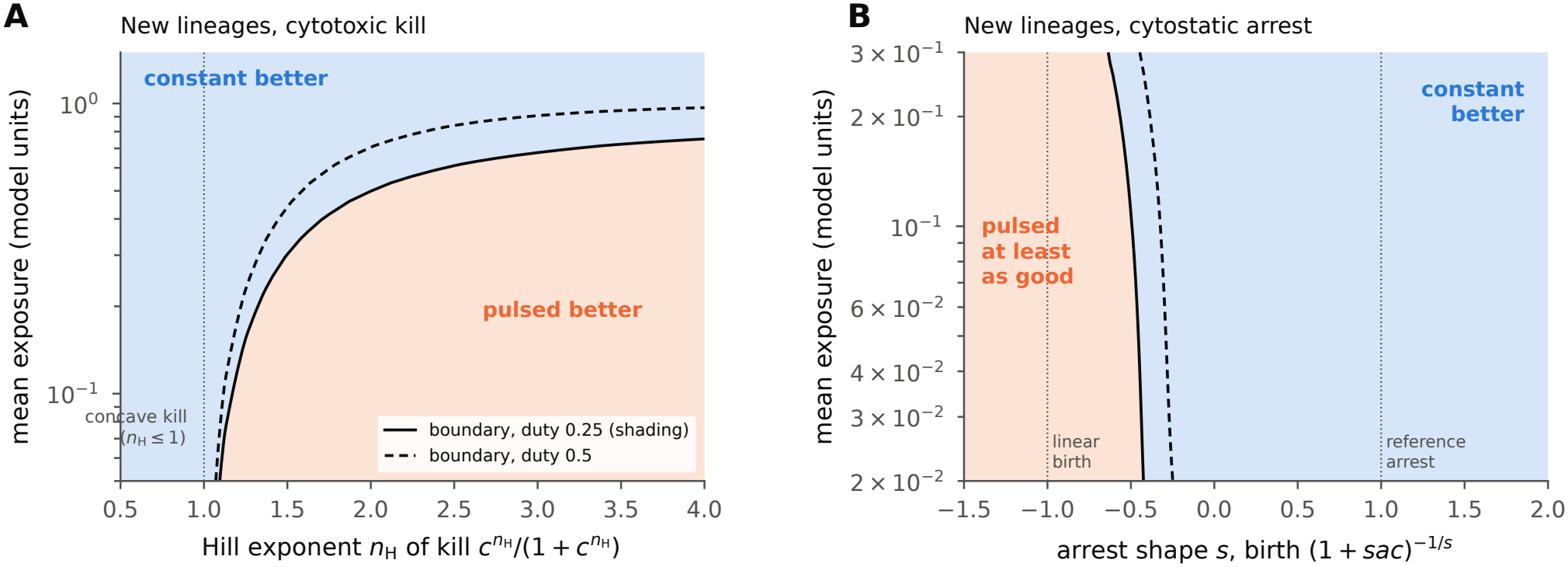
Schedule choice by response curvature, for new lineages averaged over their start time. (A) Regions where constant exposure or an equal-mean square-wave pulse gives lower establishment, against the Hill exponent of the kill rate and the mean exposure, with boundaries for duties of 0.25 and 0.5, the fraction of each period with the drug on. (B) The same comparison for cytostatic arrest, against the arrest shape. The average over start times is unweighted, which matches the rate at which founders appear only where the drug leaves the division rate of the bulk unchanged.

#### 3.3.1 Constant Administration Outperforms Front-Loading When The Kill–Toxicity Curve Is Concave

If drug exposure lowers risk, an optimal schedule that is below the dose threshold and still leaves a chance of relapse spends the whole toxicity budget (Theorem 32). The choice of schedule should thus be based on how the kill effect of the drug grows per unit of toxicity. Let Γ be that kill expressed as a function of the instantaneous toxic effect, whose time average is the toxicity. Our extended model predicts that constant exposure to the drug at the tolerated level is optimal when the kill effect saturates faster than toxicity, because Γ is then concave and large pulses add toxicity without killing. When toxicity saturates faster, Γ is convex and the optimal schedule should administer full dose for part of the time and nothing thereafter. In the latter case, front-loading thus beats constant administration at equal toxicity provided that it still leaves the cells with positive survival (Theorem 35). Computations in Section 3.5.3 followed the same logic, with the exception that the neutropenia nadir is defined as a transient trough rather than a time average.

#### 3.3.2 Predictions For Immunotherapy Scheduling Follow The Same Rules As Chemotherapy Scheduling

Immunotherapies target cancer cells and elicit the recruitment of immune effector cells [10]. Our extended model makes similar recommendations when the effector density, which immunotherapies promote, takes the place of the chemical drug concentration. For a genotype with a constant division rate, pulsed effector availability lowers the survival rate more than constant availability only when immune kill is strictly convex in effector density over the range used (Theorem 37). When the immune kill is concave, constant pressure beats pulsed pressure for every visible genotype. However, we observed survival gains of about 2% and 0.5% for two genotypes under a wide pulse in the drug-free interval in the latter case. Convex immune kill reversed this with pulsed pressure lowering survival rate by up to about 2.6-fold. Measures of tumour-cell kill against effector density are not documented but convex killing by cytotoxic T cells has been reported for virus-infected cells in mice^10^[18].

### 3.4 The Choice Between Simultaneous And Alternating Schedules Depends On The Cost Of Double Resistance

Combining two therapies opens an escape route that curvature cannot close. Resistance to both therapies usually passes through an intermediate lineage that resists one therapy and is killed by the other. This lineage survives treatment and acquires a second mutation only if all pressures drop at once. For an intermediate cancer cell with constant division whose descendants survive with a fixed probability, the constant schedule minimises its survival rate among all schedules at equal mean hazard (Theorem 17). A drug-free gap shared by the two therapies therefore raises the escape risk of the lineage. Assuming that the cell responds only to the total exposure hazard, an alternating schedule, in which the gap of one therapy is covered by a second therapy of equal hazard, restores minimum risk without adding exposure.

In a two-genotype simulation at equal hazard, the alternating schedule matched the constant schedule, whereas a shared gap raised the survival of the intermediate genotype 1.2 to 29-fold over periods of 2 to 24 model units (Fig. 5B). The eight-genotype model narrows the margin because the survival rate of the mutants also shifts with the schedule. Simultaneous on and off delivery of drug and immune pressure increased the escape risk of new resistant lineages by 1 to 24% compared with alternation (Fig. 5A). With two drugs sharing a holiday (pulsing), the escape risk of cells sensitive to both drugs was 1.03 to 5.4-fold higher still over the model periods 2 to 24.^11^ In the two-drug scenario, both schedules raised the escape risk over constant exposure of equal mean concentration, by about 6 to 16-fold with an alternating schedule and 6 to 96-fold with a simultaneous schedule. We concluded that drug alternation lowers the cost of drug pulsing without removing it.

**Fig. 5.**
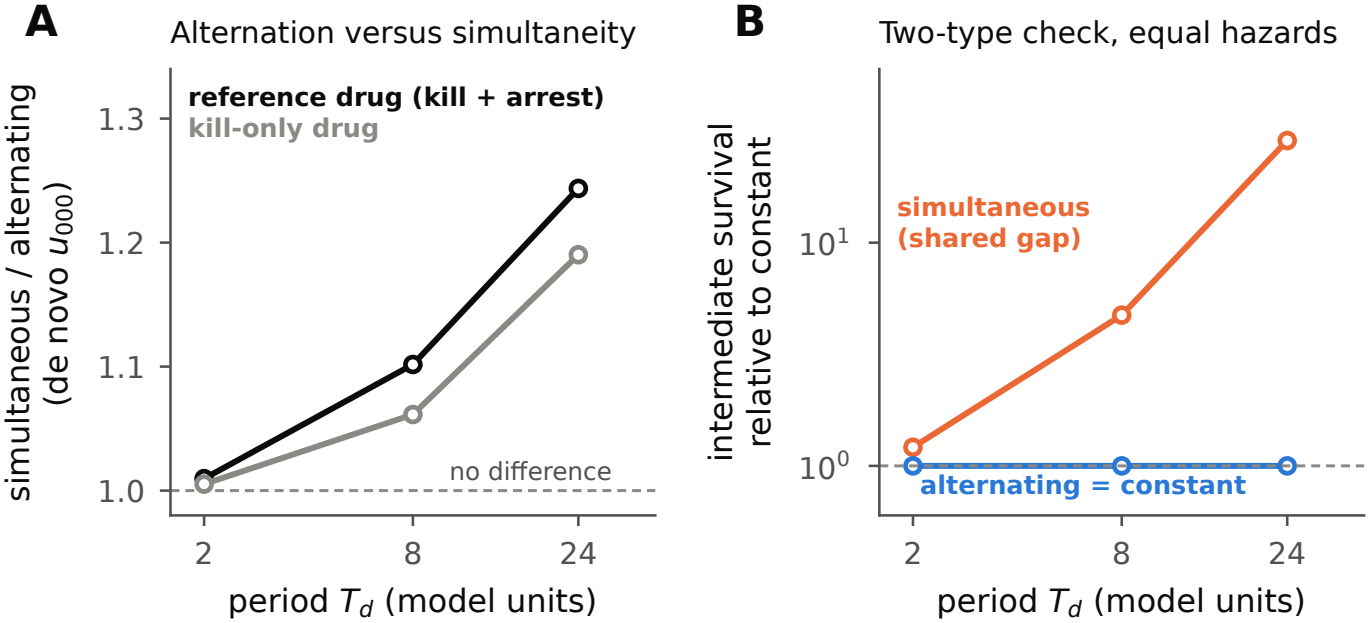
Shared gaps raise the escape risk. (A) Escape risk of new resistant lineages when drug and immune pressures are switched on and off together or alternated, against the period, for the reference drug and for a kill-only drug. Simultaneous delivery is worse at every period, and the gap widens as the period lengthens. (B) Two-genotype example with equal hazards. Alternation matches constant exposure, and a shared gap raises the survival rate of the intermediate genotype with the period.

These findings hold only at equal mean hazard. At equal mean exposure, concave kill is required because convex kill lets pulsing deliver more hazard than constant exposure, and this might change the schedule ranking. Drug-dependent resistant cells that grow worse off therapy fall outside these assumptions, since a holiday can help them. In addition, schedule timing cannot determine clone fitness for genetically fixed resistant mutants. These cells pay their fitness cost every day and their long-run growth depends only on the average kill they receive and not on the drug-free intervals of the drug and immune channels. In contrast, cancer cells with reversible resistance pay only for the pressure they currently face. Overlapping pulses from the two channels decide whether they pay a double-resistance penalty or not. Under strong pressure on both channels, simultaneous pressure suppresses the cells more when double resistance costs more than the two single resistances combined. Alternating pressure is more effective when double resistance costs less than that sum (Theorem 39).

### 3.5 Additional Insights And Extensions Of Scheduling Rules

#### 3.5.1 On Tumour Composition And Size

##### Pre-Existence Of Resistance Does Not Change The Composition-Based Scheduling Rules

A clinically detectable tumour is conventionally taken to hold about 10^9^ cells, although for most epithelial tumours an order of magnitude fewer is more realistic [11]. Either figure is large enough that even rare DNA alterations are likely to arise unless they require the accumulation of several modifications. When the mutation probability per division is low, the tumour large and the environment set by the bulk, the number of resistant lineages founded during treatment that gets established, follows a Poisson distribution with mean Λ equal to the rate of mutant divisions in the bulk weighted by each founder’s survival probability (Appendix A.3.2). The probability that no rare lineage establishes is approximately exp 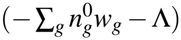, in which pre-existing resistant cells enter through their genotype weights and new founders through their survival probabilities. When the tumour environment is set by the bulk population and the pressure channels (drug concentration, crowding and immunity) are not controlled by rare clones, the composition-weighted risk is unchanged for large tumours. The best treatment schedule still depends on the starting clonal composition even if pre-existing resistant cells are present. However, feedback of rare clones on the bulk could shift the established count^12^.

##### For New Resistance, Tumour Size And Mutation Probability Should Be Considered Together

For large tumours, only the product of tumour size and mutation probability sets the expected number of newly established resistant lineages. If the tumour can be divided into independent fixed-size units with fixed microenvironments, then cure probabilities multiply across units and the log cure probability grows linearly with the number of units or tumour size. In such case, doubling the tumour is equivalent to increasing the effective mutation probability. If one probability *ν* drives every mutation on the path to resistance establishment and escape needs *k* mutations, the expected number of resistant lineages that arise and survive over the course of treatment scales with *Nν*^*k*^ for small *ν*^13^(Theorem 47). The ranking of schedules for preventing new resistance should thus depend on the mutation supply *Nν*^*k*^, not on tumour size alone. If two tumours have the same *Nν*^*k*^, the same scheduling rules apply. Large tumours do not therefore require a separate scheduling regime as long as the environment is set by the bulk.

##### Schedules Should Not Be Compared Only By Their Behaviour During Indefinite Treatment

Under indefinite treatment in the baseline model, the slope of log *u* against log *ν* for a sensitive founder is 3 for *ν* ≤10^−4^ and falls between 2.3 and 2.8 at *ν* = 10^−1^ (Fig. 11 in Appendix A.3). A founder that needs three more mutations for resistance establishment has an expected number of resistant lineages of order *Nν*^4^, and doubling the tumour has the effect of raising *ν* by a factor 2^1*/*4^. Stopping treatment alters our predictions when untreated sensitive cells have zero net growth or are critical (Section 2). While therapy clears intermediates, a mutant lineage dies within a few divisions unless it quickly gains the next mutation, which explains why the escape risk scales as *Nν*^*k*^. Once therapy stops, a critical intermediate no longer declines on average, so its lineage lingers by random drift and has more chances to mutate again, lowering the exponent. In our simulations, one critical intermediate lowered the exponent from 2 to 1 and two critical intermediates produced fractional values (Appendix A.3), with founding time becoming an important factor (Appendix A.3.4). Cancer cells present when treatment stops or founded within about one period of the stop showed a slope close to 1*/*2, whereas pre-existing founders in a six-period course showed a slope close to 1 over realistic *ν*. When the untreated intermediates are strictly subcritical, the *k*-mutation law holds after treatment as well, whereas supercritical intermediates make the escape risk from cells present at the stop large rather than small in *ν*. When the mutation probabilities are not low, the exact branching process replaces the Poisson distribution; when they have different orders, the sum over paths of the products of the per-step probabilities replaces *ν*^*k*^ (Proposition 48).

#### 3.5.2. On Tumour Heterogeneity And Drug Penetration

##### Tumour Sanctuaries Form When Cancer-Cell Proliferation Outpaces Loss By Diffusion

Even an optimal schedule fails if the drug cannot reach tumour pockets between vessels. No schedule within the tolerated range of the drug can push the survival of cells in a set of sites *S* below a floor proportional to *µ*_*S*_ whenever *µ*_*S*_ *>* 0. Here *µ*_*S*_ is the principal eigenvalue of the mean dynamics restricted to *S*, with cells that exit *S* treated as lost, evaluated under the most hostile environment: the maximal drug concentration allowed at each site, the highest immune pressure and the strongest crowding (Theorem 53). Such a set is a sanctuary^14^. Assuming that the division, death and movement rates are constant, a lineage establishes exactly when the principal eigenvalue is positive (Fig. 6C). Random movement or diffusion removes cells from a drug-free tumour pocket at a rate of order *D/ℓ*^2^, where *D* stands for the cell diffusivity and *ℓ* the half-width. In contrast, local division replenishes the tumour pocket at rate *γ*. Balancing the two gives the half-width at which the principal eigenvalue turns positive. A low-drug region of half-width *ℓ* around the midline becomes a sanctuary once *ℓ* exceeds 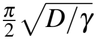, assuming a single genotype in a vascular unit supplied by one vessel, no movement of cells across the midline and a net growth rate of at least *γ* within the region. The width criterion is sufficient but not necessary: any wider region is guaranteed to sustain a resistant reservoir, whereas a narrower region may still do so or its cells may diffuse out into the surrounding drug-exposed tissue. Fast cell migration prevents small pockets from becoming sanctuaries. At a glioma-like motility and an assumed net growth of 0.1 per day, the required half-width is about 1.8 mm, far wider than a vascular unit, and units then act through their averaged rates.

**Fig. 6.**
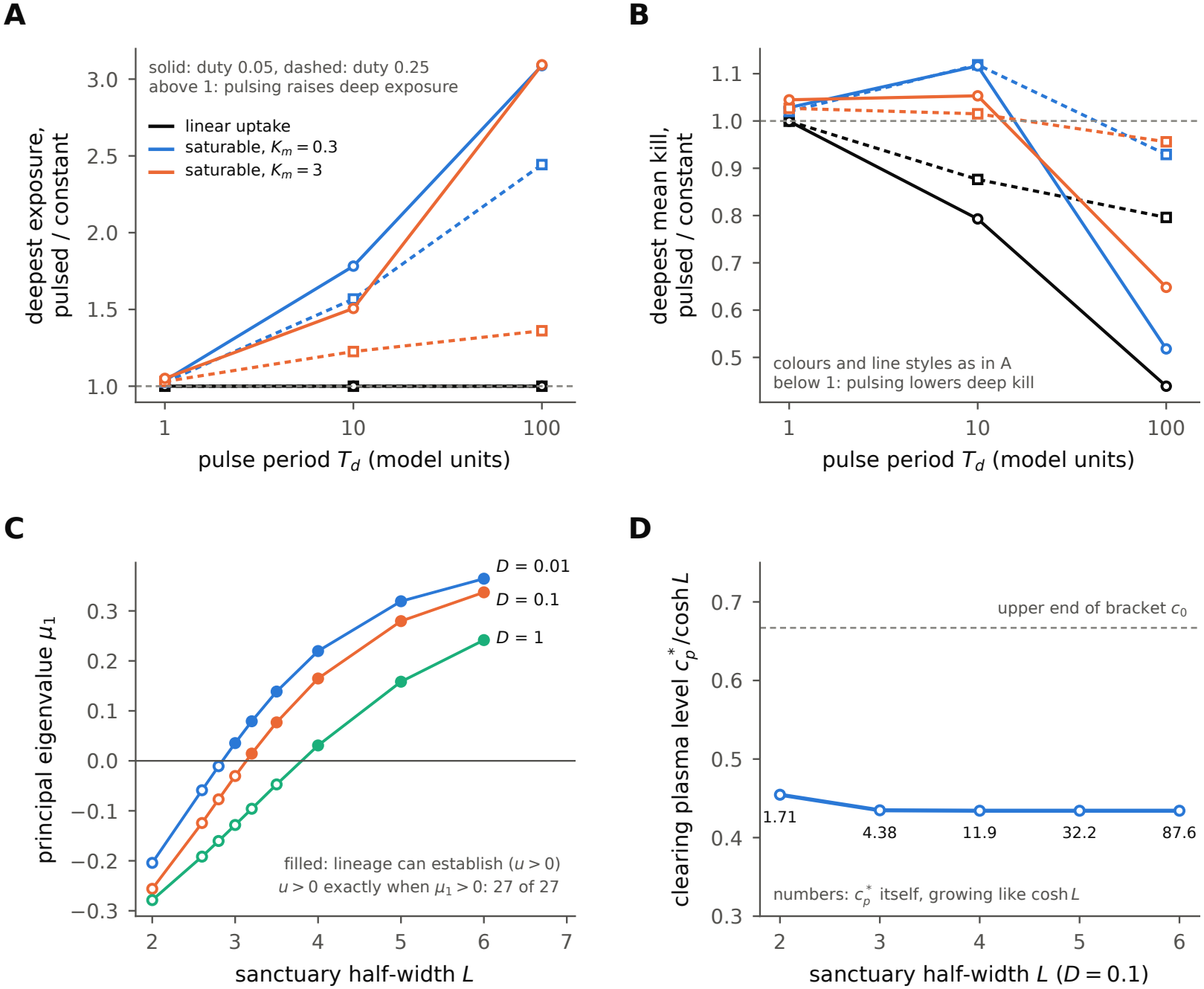
Drug penetration and sanctuaries. (A) Mean exposure at the deepest point between vessels under pulsed (square pulses) and constant schedule of equal plasma mean, against the period, for duty 0.05 (solid) and 0.25 (dashed). Linear uptake gives ratio 1 at every period, and saturable uptake raises depth exposure. (B) Mean saturating kill at the same point, which can fall while exposure rises. (C) A drug-free sanctuary lets a lineage establish exactly when its principal eigenvalue is positive. (D) The plasma level that clears the sanctuary grows like the hyperbolic cosine of its half-width.

##### Tumour Heterogeneity Can Change Scheduling Rules

Clearing a tumour sanctuary costs more drug, and the dose rises steeply with depth (Appendix A.3.6). Under linear uptake of the drug by the tumour, the minimum drug concentration in the blood plasma needed to eliminate every sanctuary grows like cosh(*L/λ* ), where *L* is the half-width and *λ* the drug penetration length (Fig. 6D).

Because normal-tissue toxicity limits the maximal tolerated dose, any vascular unit deeper than a certain threshold retains a sanctuary, and that threshold increases only logarithmically with the maximal dose. The clearing plasma concentration and the tissue depth threshold cannot yet be translated into real tissue exposures until drug diffusivity, tissue uptake, tumour-cell motility and local net growth rate are measured independently^15^. Under saturable uptake, the tumour cannot remove drug in proportion to its concentration at high levels, so more of it reaches deeper tissue. As a result, the plasma concentration needed to clear a sanctuary grows only quadratically with depth, as opposed to the hyperbolic cosine expected under linear uptake.

The shape of the drug-uptake response determines whether a pulsed schedule delivers more or less drug to depth than a constant schedule of the same mean exposure (Appendix A.3.7). Under linear uptake, both diffusion and uptake act linearly on the drug concentration. The time average of the drug concentration in the tumour therefore equals the concentration produced by the time-averaged plasma level. Schedules with the same mean plasma concentration thus give the same mean concentration at every depth of the tumour. In particular, the oscillations of a pulsed schedule are attenuated as the drug diffuses into the tumour, but its mean exposure is unchanged (Fig. 6A). When drug concentration in the tumour equilibrates quickly relative to the dosing interval, the concentration at any fixed depth follows the same time course as the plasma concentration, reduced by a factor that depends only on depth. A lineage that remains at that depth therefore experiences the plasma concentration simply scaled down. Under saturable uptake, a sharp pulse overwhelms the drug-binding capacity of perivascular cells and favours deeper drug diffusion in the tumour. Tissue exposure becomes thus convex in plasma concentration and the pulsed schedule raises mean exposure at depth. The effect is stronger when the dosing period is longer and the pulse duration shorter. This holds for any bounded plasma concentration including square pulses. If drug uptake is convex rather than saturable, the effect reverses and the pulsed schedule reduces mean exposure at depth. The increase in mean exposure at depth does not necessarily translate into more killing of cancer cells. If a pulse spikes above the concentration at which cytotoxic kill saturates, the extra drug adds little kill. With saturating kill, the pulsed schedule lowered mean kill at the midline in one simulation although it raised mean exposure, and raised kill in others (Fig. 6B).

#### 3.5.3 On Bone-Marrow Toxicity And Immune Recovery

##### Bone-Marrow Toxicity Favours Pulsing At Dosing Periods Comparable To Neutrophil Maturation

Under bone-marrow toxicity constraints, neutrophils recover more quickly than T cells. T-cell recovery depends on the progenitor T-cell pool: the progenitors must survive, expand and differentiate into effector cells. In contrast, neutrophil precursors in the bone marrow mature through a few transit compartments and enter the circulation within a few days. A single dose produces a neutrophil nadir (lowest circulating count) about 8 to 10 days later (Fig. 7A). When schedules are compared at equal neutrophil nadir, the choice depends on the curvature of bone-marrow suppression (Section 3.3). With a suppression linear in drug concentration, the constant schedule is best at every nadir limit from 0.1 to 0.5 of baseline. When bone-marrow suppression is saturable or concave, the constant schedule wins at Θ = 10.9 for every reachable nadir of an 87-day cycle of about 24 transit times (Fig. 7B). At Θ = 21*/*8, the pulsed schedule with two boluses per period beats the constant schedule by a factor of 1.03 to 1.9 across nadir limits from 0.5 to 0.2 for a 21-day cycle of about six neutrophil transit times (1.06 to 2.1 if the limit is placed on a smoothed minimum instead of the pointwise one, Appendix A.4.5). Across periods and forms of toxicity, the pulsed schedule with two boluses wins only when bone-marrow toxicity saturates at low concentration and the period is no longer than about four to eight transit times (Fig. 8). We concluded from our simulations that pulsing pays off only when the dosing period is comparable to bone-marrow maturation^16^.

**Fig. 7.**
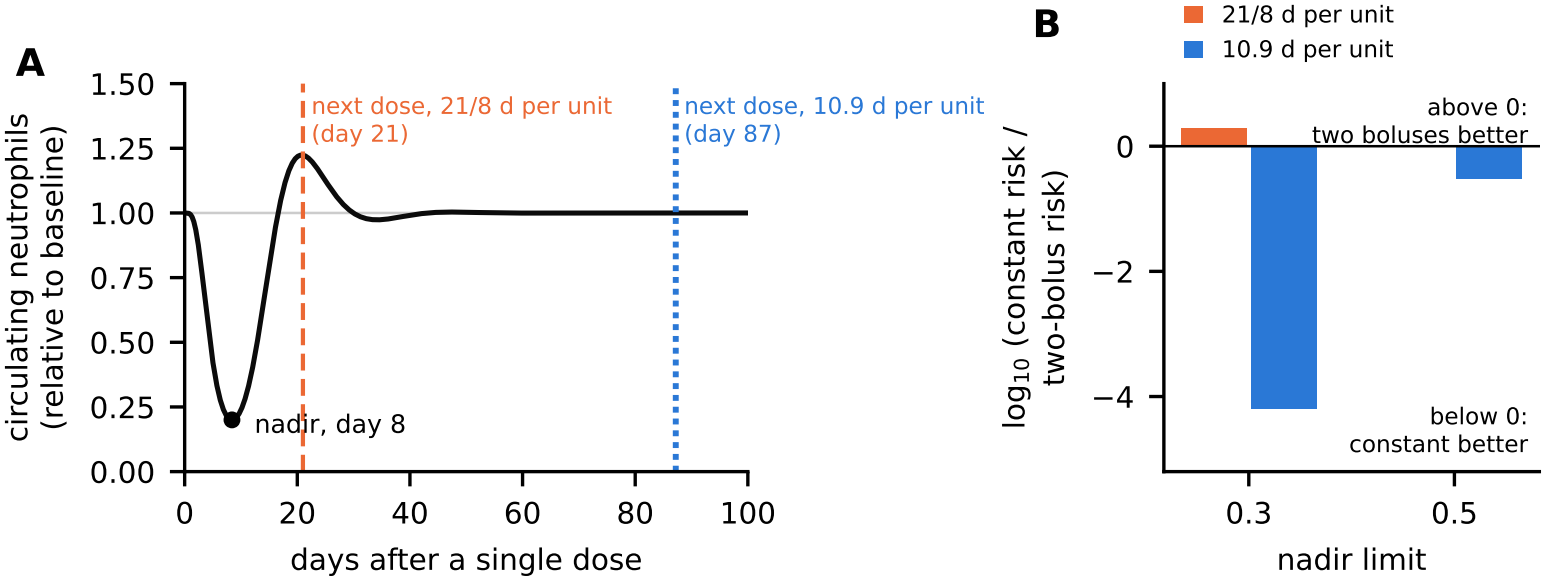
Bone-marrow toxicity under the two timescales. (A) Neutrophils after a single dose, with the next dose marked at day 21 for Θ = 21*/*8 and at day 87 for Θ = 10.9. (B) Risk under constant administration relative to pulsed administration with two boluses per period at an equal nadir, at nadir limits 0.3 and 0.5 under both timescales. Nadir 0.2 is omitted because neither schedule reaches it under the 87-day timescale.

**Fig. 8.**
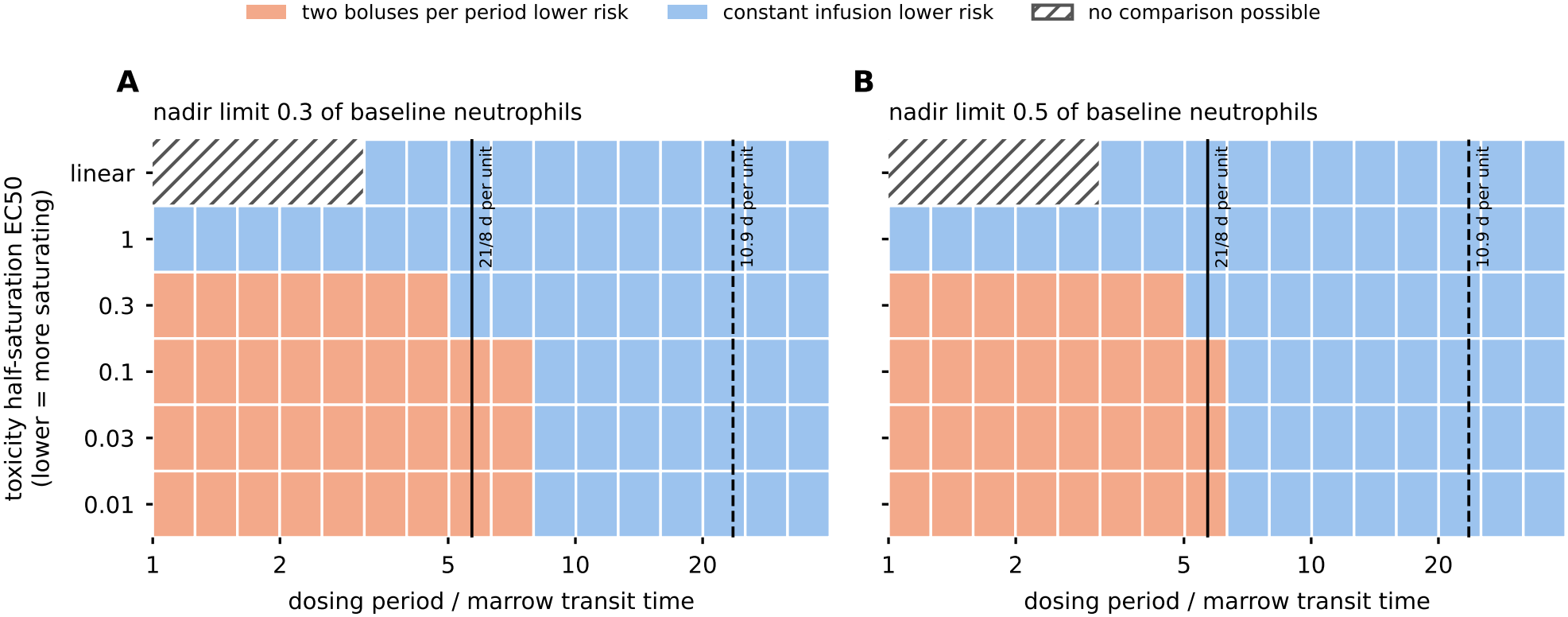
Toxicity regimes. Each cell compares the constant and pulsed schedule with two boluses per period at an equal neutrophil nadir against the dosing period relative to the neutrophil transit time and the concentration at which bone-marrow toxicity saturates. Vertical lines mark the period under the two timescales. Nadir limits are 0.3 (A) and 0.5 (B). Each period is obtained by changing Θ with the neutrophil transit time held fixed and the toxicity strength is recalibrated so that the reference pulse gives a nadir of 0.2. Hatched cells have no comparison because linear toxicity would then need an effect above complete suppression at the peak of the reference pulse.

##### Slow T-Cell Recovery Increases The Escape Risk Of Resistant Lineages

Effective immune pressure took 24 to 60 days to regain 90% of its pre-treatment level after a strong pulse at Θ = 21*/*8, longer than the 21-day period in every setting with a dip above 10%. Immune pressure therefore does not recover before the next dose and declines further with each successive cycle (Table 6 and Fig. 9A). With Θ = 10.9, the period is 87 days and immune pressure regained 90% before the next dose in 4 of 12 settings, after 52 to 84 days, and not in the other 8 (Table 7 in Appendix A.4.5). In our model, the T-cell compartment had a dysfunctional state X and an effector state E that are reversible. Recovery of dysfunctional T cells was assumed to take 50 to 500 days but was not measured. This exceeds the 19-day drug-free interval at every assumed rate and also the 81-day interval unless the recovery rate is above 0.012 per day. T-cell recovery cannot therefore take place between doses at Θ = 21*/*8. At Θ = 10.9, whether it does during the 81-day interval remains undetermined (Fig. 9B). This matters most for cancer cells with the drug-resistant and immune-visible genotype whose killing relies on immune pressure. At equal exposure, lymphodepletion raised its survival 2.4 to 87-fold depending on the depletion dose response. Pulsing beat constant administration only when lymphodepletion saturated at low concentration, or at intermediate saturation with Θ = 10.9.

**Fig. 9.**
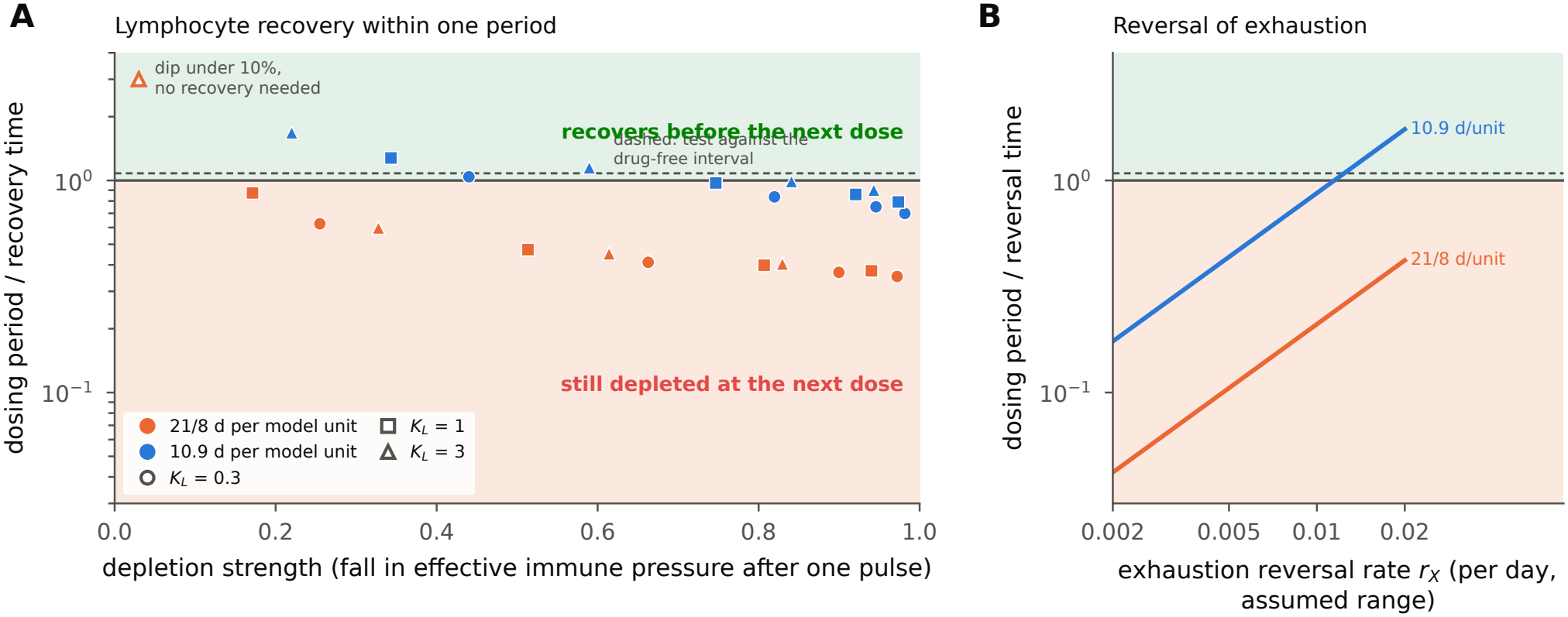
Drug-free interval and immune recovery. (A) Recovery of immune pressure after one pulse, counted from the start of the pulse and compared with the dosing period, against the depth of depletion, under both timescales. Points above 1 recover before the next dose. (B) Drug-free interval relative to the recovery time of dysfunctional T cells against the recovery rate for both timescales. Values above 1 mean the interval is long enough.

##### Administering Antibodies Weeks Before The Drug Reduces The Escape Risk Of Rare Lineages

Unlike T cells, antibodies are not tied to the dosing schedule. With a half-life of about 16 days, an anti-PD-1-type antibody keeps the receptor occupancy above 0.7 for nearly two months after a single dose. The only scheduling choice is therefore when to start the antibody relative to the chemotherapy. Since the antibody persists through the weeks when chemotherapy depletes lymphocytes, giving it first lets progenitor T cells expand and build an effector reserve before depletion. Starting the antibody three weeks before chemotherapy reduced the survival probability of rare lineages present at the start to 0.4 to 0.9 times the concurrent values in each of 16 regimes (Table 8 and Fig. 10). A six-week delay raised it 2.1 to 6.2-fold, and chemotherapy with no antibody at all raised it 2.6 to 31-fold. These findings rely on T-cell expansion data from mice, an assumed relationship between immune kill and effector density, a mixture of mouse and human parameter values and a constant antigen load. They also leave out any extra depletion that early blockade might cause in a large tumour.

**Fig. 10.**
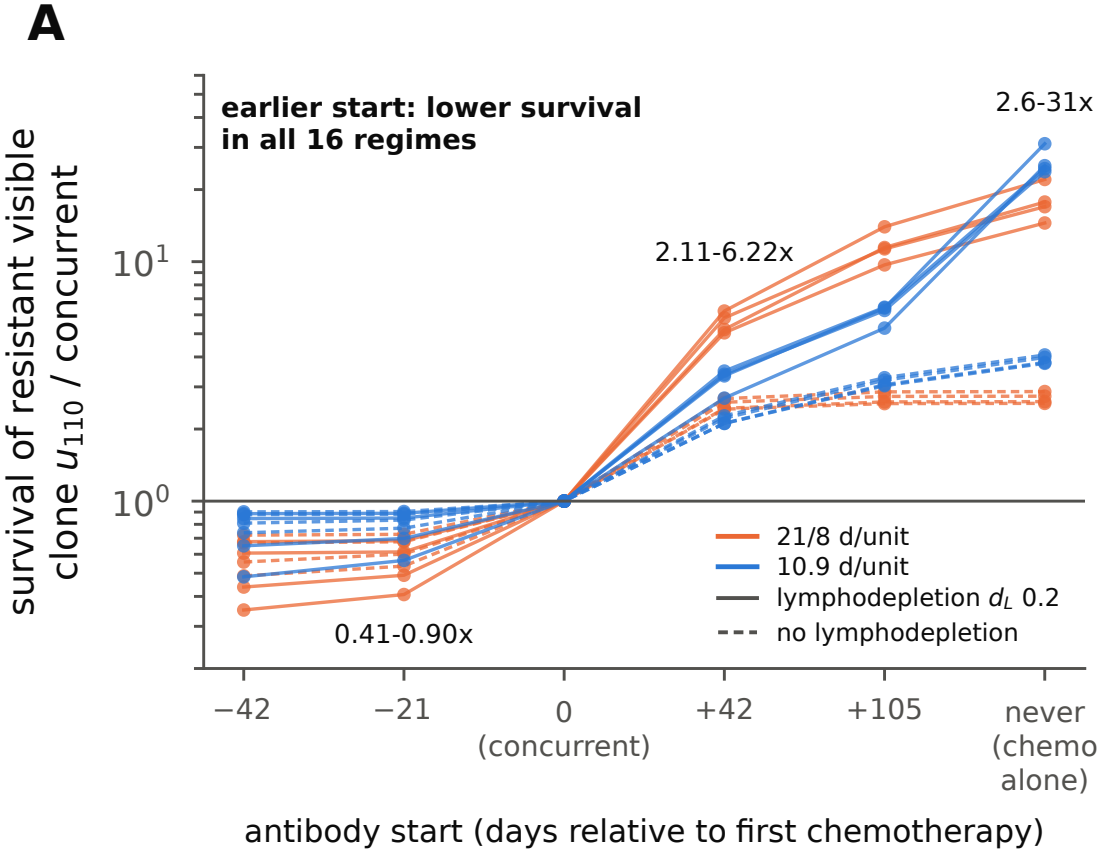
Antibody treatment start date. Survival of a rare drug-resistant and immune-visible lineage against the start date of the antibody treatment relative to the first chemotherapy schedule as a ratio to concurrent start in 16 combinations of timescale, lymphodepletion, priming and progenitor cap. Earlier start lowers survival in all of them.

**Fig. 11.**
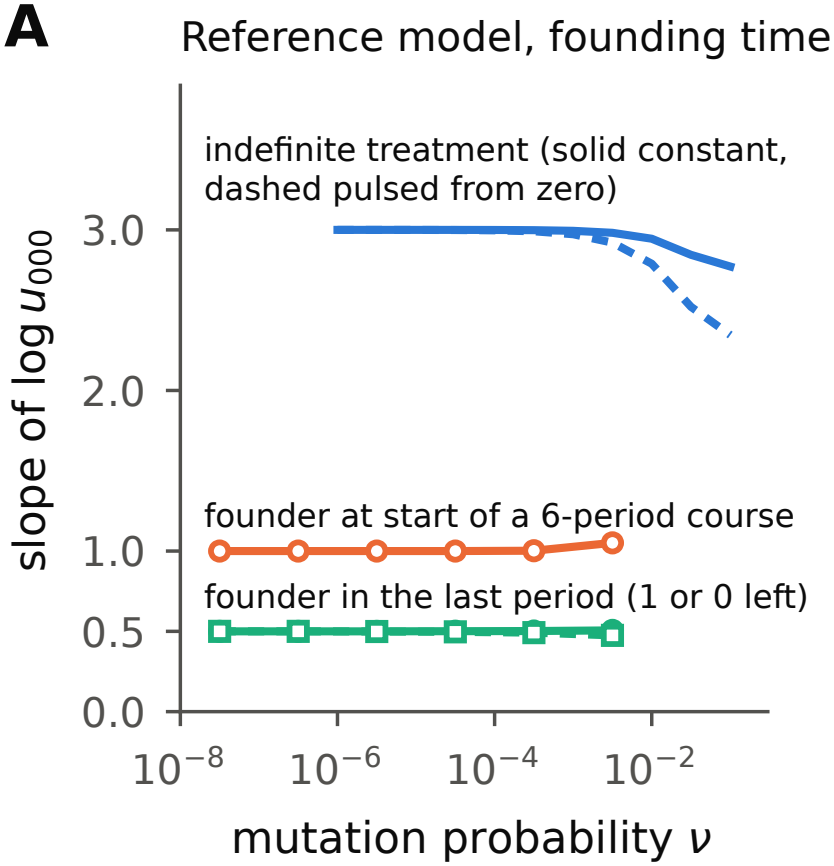
The size law depends on when the founder arises. Local slope of log *u*_000_ against log *ν* for a fully sensitive founder in the baseline model. Under indefinite periodic treatment the slope is 3, the number of mutations still needed by the founder. For a founder at the start of a six-period course followed by the untreated background it is about 1, and for a founder in the last period about 1*/*2.

## 4 Discussion

### 4.1 Testable Predictions

In this study, we built a stochastic branching-process model of a heterogeneous tumour with eight genotypes defined by drug resistance, compensation of growth cost and immune evasion, under cytotoxic, cytostatic and immune pressures. Three predictions were made from the model. The first two require two cohorts under different schedules but the third can be tested with a single cohort in which clonal composition is measured.

First, splitting a fixed dose into smaller and more frequent doses should reduce the probability that resistant lineages arising during treatment become established, wherever the drug kill curve is concave in concentration over the clinical range (Section 3.2). The proof covers one cell type with a constant division rate and a drug whose only effect is killing, and numerical calculations across all eight genotypes at equal exposure agree. A convex kill curve, as at low concentrations on a steep Hill curve, reverses the prediction and the presence of resistant cancer cells before treatment calls for a front-loading schedule instead. The test of this prediction would pair a kill curve measured at fixed drug concentrations in cells of the relevant lineage with a comparison of escape events between split and unsplit schedules at equal total dose. If a drug has a concave kill curve but the unsplit or more pulsed schedule still shows fewer escape events than the split schedule, our prediction would be refuted.

Second, consider a trial comparing two schedules at equal mean hazard where one alternates the two drugs so that one covers the other’s drug-free interval (alternating schedule) and the other gives both drugs together with a shared drug-free holiday (simultaneous schedule). If clonal composition is measured at progression, the group under simultaneous schedule should relapse with more resistant lineages because intermediate cell lineages that resist one drug but not the other survive the shared holiday (Section 3.4). When the schedules are matched by drug concentration rather than by mean hazard, this prediction holds only for a concave drug kill. Our prediction would be contradicted if a relapse with more resistant lineages is observed under the alternating schedule.

Third, two tumours with the same detectable burden but different proportions of pre-existing resistant or immune-evading cells should have different risks of relapse, ranked by the genotype weights. Because risk is linear in cell counts, its ranking is preserved when all cell counts fall by the same proportion. However, the weights themselves change with the treatment schedule and the tumour background. Whether the ranking persists through treatment is thus a prediction of the model and not an absolute proof. The test would compare baseline circulating tumour DNA composition with time to relapse within groups of patients with equal tumour burden. The prediction would fail if groups differing in high-weight genotypes had the same relapse rate or if the ranking reversed as burden fell. The latter would suggest competition between clones.

### 4.2 Perspectives And Recommendations

Two treatment schedules compared in a clinical trial may reduce tumour burden by the same amount yet leave very different risks of relapse (Section 3.1). We argue that both tumour burden and composition should be measured for accurate schedule comparison. We propose that the clonal composition of a tumour be estimated before treatment and again at progression within existing trial designs using circulating tumour DNA sequencing, provided the assay is sensitive enough. This method has been shown to resolve resistance mutations as they rise and fall [13, 26].

We also recommend studying the dose-response curve in clinical trials. While clonal composition tells us which cell types a treatment needs to suppress, the shape of the dose-response curves decides how to time it (Section 3.3). These curves describe how drug concentration affects cancer-cell killing (drug kill), how it slows cell division (cytostatic arrest), how that killing rises with bone-marrow toxicity (kill as a function of toxicity), and how immune killing rises with effector-cell density (immune kill). Each curve can be measured in cultured cells or explanted tumour tissue at fixed drug concentrations before a trial begins, yet no study comparing treatment schedules measured these curves.

Recovery adds a third component that neither clonal composition nor dose-response curvature captures. Neutrophils recovered by day 21 after doxorubicin [30], whereas depletion-associated chromatin marks in T cells persisted for 60 to 80 weeks after the treatment of chronic hepatitis C in four patients [43]. A drug-free interval can restore bone-marrow or immune function only if it outlasts the recovery time. In our model, lymphocyte recovery after a strong pulse already took longer than the drug-free interval of a standard 21-day cycle (Section 3.5.3). Measuring host recovery alongside the length of the drug-free interval would show whether a schedule allows marrow and immune function to recover between cycles.

### 4.3 Limitations

Our model leaves out several mechanisms known to affect resistance. Resistant and sensitive clones do not compete here, so the competitive release on which adaptive therapy relies is absent. The model also does not include drug dependence of resistant cells, cell killing that requires division, or collateral sensitivity where resistance to one drug increases sensitivity to another. Each one of these could reverse some of our results on schedule comparisons. In addition, the shape of the immune kill curve has not been measured, the two mappings from model time to days (Θ = 21*/*8 and Θ = 10.9) are not reconciled with each other, and several parameter values come from mouse studies. The numerical values should therefore be read as illustrations of the mechanisms rather than as clinical predictions.

No published trial yet provides a direct test of our predictions because none reports all the quantities on which they are built. Table 11 in Appendix A.6 compares the model with each reported trial effect. Because Θ was set to 10.9 by matching two parameters to two published medians, that agreement is a calibration and not an independent validation. Our model suggests that longer treatment before stopping leaves fewer residual tumour cells, but only in the variant with crowding. Trials reported neither the dose-response curve nor the baseline clonal composition, so we cannot verify our findings. In particular, we did not reproduce the result of the dose-dense course in any variant of the model, even though a benefit was predicted when tumour kill is concave in drug concentration or when most of the risk lies in cells already present at the start of treatment (Section 3.2). Other comparisons were limited by the unavailability of experimental data (plasma drug concentration scales, detection thresholds for circulating mutations and immune measurements).

## 5 Conclusion

A clinical trial that varies drug dose and administration timing together cannot identify the factor that changes the outcome. An experimental design that matches the total drug exposure of the standard schedule with patients stratified by the clonal composition of circulating tumour DNA before treatment would separate the effects of dose from those of timing. We simulated those conditions in a stochastic branching-process model and made scheduling recommendations based on the clonal composition. Splitting the dose reduces the escape risk when the drug kill is concave. Front-loading the drug concentration produces the best outcome when resistant cells are suspected before treatment begins. For multiple therapies, alternating them closes the shared drug-free interval through which intermediate lineages escape.

## Acknowledgements

The authors developed the model, carried out the analysis and wrote the manuscript. Claude Sonnet and Claude Opus (Anthropic) were used afterwards, mainly for proofreading, and to cross-check the algebraic derivations of Appendix A.2 and re-implement the numerical experiments of Appendix A.5 independently. The authors reviewed every statement and take full responsibility for the content.

We thank Dr. Sammy Wambua (Head of the Pwani University Biosciences Research Centre), Prof. Halimu Shauri (Deputy Vice-Chancellor for Research and Extension), Prof. Wilton Mbinda (Director Research and Outreach) and Prof. James Kahindi (Vice-Chancellor) for their continued support during this study. We are grateful to Prof. Gabriel Katana of Pwani University (Department of Physics), Dr. Steve Bidii of the University of Kansas Medical Center and Dr. Jeffrey West of the Moffitt Cancer Center for their feedback and encouragements.

## Author Contributions

Rayan D. Peru is the main author. He is responsible for the model conceptualisation and the mathematical analysis. Johannes F. Medagbe contributed to the formulation of the model and to the biological interpretation of its results. Both authors contributed substantially to the writing of the manuscript.

## Statements And Declarations

The authors declare no competing interests.

## Ethics

This study is theoretical and computational. It does not involve human participants, animal subjects or clinical data collection. All parameter values are taken from summary statistics reported in the literature. No ethical approval was required.

## Data Availability

All numerical results were produced and logged as described in the Supporting Materials (Appendix A). Code and logs are available from the authors on request.

## A Supporting Materials

### A.1 Definitions and notations

Table 2 lists the notations and Table 3 the parameters of the baseline model, whose rates and backward equation are those of equation (1).

**Table 2.** Notation.

| Symbol | Meaning |
|---|---|
| *g* = (*x*<sub>1</sub>, *x*<sub>2</sub>, *x*<sub>3</sub>) | Genotype. *x*<sub>1</sub> cytotoxic resistance with a division cost, *x*<sub>2</sub> compensation of that cost, *x*<sub>3</sub> loss of antigen presentation. In Appendix A.2 the letters *x*, *y* index types (genotypes) and are unrelated to *x*<sub>1</sub>, *x*<sub>2</sub>, *x*<sub>3</sub>. In Appendix A.3 *x* is depth in tissue |
| *M* = (*m*<sub>*gh*</sub>) | Offspring matrix, *m*<sub>*gg*</sub> = 1 − *ν* and *m*<sub>*gh*</sub> = *ν*/3 for the three neighbours of *g* on the cube |
| *b*<sub>*g*</sub> | Untreated division rate, *b*[*ϕ*(*x*<sub>1</sub>) + (1 − *ϕ*(*x*<sub>1</sub>))*x*<sub>2</sub>] with *ϕ*(0) = 1, *ϕ*(1) = *ϕ*<sub>min</sub>, crowding included in *b* |
| *β*<sub>*g*</sub>(*t*), *δ*<sub>*g*</sub>(*t*) | Division and death rates of genotype *g* |
| *c*<sub>*k*</sub>, *c*<sub>*s*</sub>, *ρ* | Cytotoxic and cytostatic concentration and effector density. In the baseline configuration *c*<sub>*k*</sub> = *c*<sub>*s*</sub> = *c* and *ρ* is constant |
| *r*(*t*), *K*<sub>el</sub> | Dosing rate and elimination rate, *c*′ = −*K*<sub>el</sub>*c* + *r*(*t*) |
| *T*<sub>*d*</sub> | Period of a periodic schedule |
| 𝒜, 𝒩, 𝒬 | Target types, the other types, and the matrix 𝒬<sub>*ay*</sub> = *β̄* 𝒯̄ *m*<sub>*ay*</sub> of Proposition 48 |
| *ν*, *ν*<sub>*e*</sub> | Mutation probability per division, and probability that a division of a bulk cell founds a rare lineage, equal to *ν* where the two coincide (Appendix A.3) |
| Λ, *µ*<sub>*S*</sub>, *ω*<sub>*S*</sub> | Expected number of established resistant lineages, and principal eigenvalue and eigenvector of the mean dynamics on a set of sites *S* (Appendix A.3) |
| *λ*, *ℓ*, *L*, *D*, *D*<sub>drug</sub>, *k*<sub>u</sub>, ϒ(*c*) | Drug penetration length, region half-width, vascular half-width, cell diffusivity, drug diffusivity, linear uptake rate and saturable uptake rate in Appendix A.3 |
| *r*, *s* in proofs | Dummy time variables, unrelated to the dosing rate *r*(*t*) and the symbols *r*<sub>*P*</sub>, *s*<sub>*P*</sub> |
| 𝒦(*c*), *j*(*ρ*) | Cytotoxic kill rate at concentration *c* and immune kill rate at effector density *ρ* |
| *τ*(*c*), Γ = 𝒦 ∘ *τ*<sup>−1</sup> | Instantaneous toxicity effect and kill as a function of that effect |
| *n*<sub>b</sub>, Δ<sub>b</sub> | Number and length of dosing bins |
| ℰ(*r*), *J* | exp ∫<sub>0</sub><sup>*r*</sup>(*δ* − *β*) and the Kendall cost *J* = 1/*u*(0) of Theorem 11 |
| Ψ(*t*), *η* | Value of kill at time *t* and the budget multiplier in Proposition 29 |
| *n̄*, *ñ* | Mean population and its version conditioned on extinction |
| *ζ*, *ω* | Exponential growth rate of the mean population under periodic rates (the Floquet exponent of *A*) and the positive periodic solution of *ω*′ = *A*<sup>⊤</sup>*ω* − *ζω* |
| *χ*<sub>10</sub>, *χ*<sub>01</sub>, *χ*<sub>11</sub>, *f*, *G* | Growth costs of resistance, duty fraction and best growth rate in Theorem 39 |
| *B*(*t*), *t*<sub>p</sub>, *d*<sub>sen</sub>, *g*<sub>res</sub> | Burden, progression time, regression rate of sensitive cells and regrowth rate of resistant cells |
| Dosing bins | Equal intervals of a horizon on which the dose rate is constant |
| Equal exposure | Same time-averaged concentration in each pressure |
| Equal mean hazard | Same time-averaged death rate in each pressure. It coincides with equal exposure only for linear responses |
| *u*<sub>*g*</sub>(*t*), *q*<sub>*g*</sub> = 1 − *u*<sub>*g*</sub> | Probability that the lineage of one *g*-cell present at *t* never dies out, and its complement |
| *w*<sub>*g*</sub> = −log *q*<sub>*g*</sub> | Weight of genotype *g* |
| *R* = ∑<sub>*g*</sub> *n*<sub>*g*</sub>*w*<sub>*g*</sub> | Risk of a configuration *n*, with *e*<sup>−*R*</sup> the probability that every lineage dies |

**Table 3.**
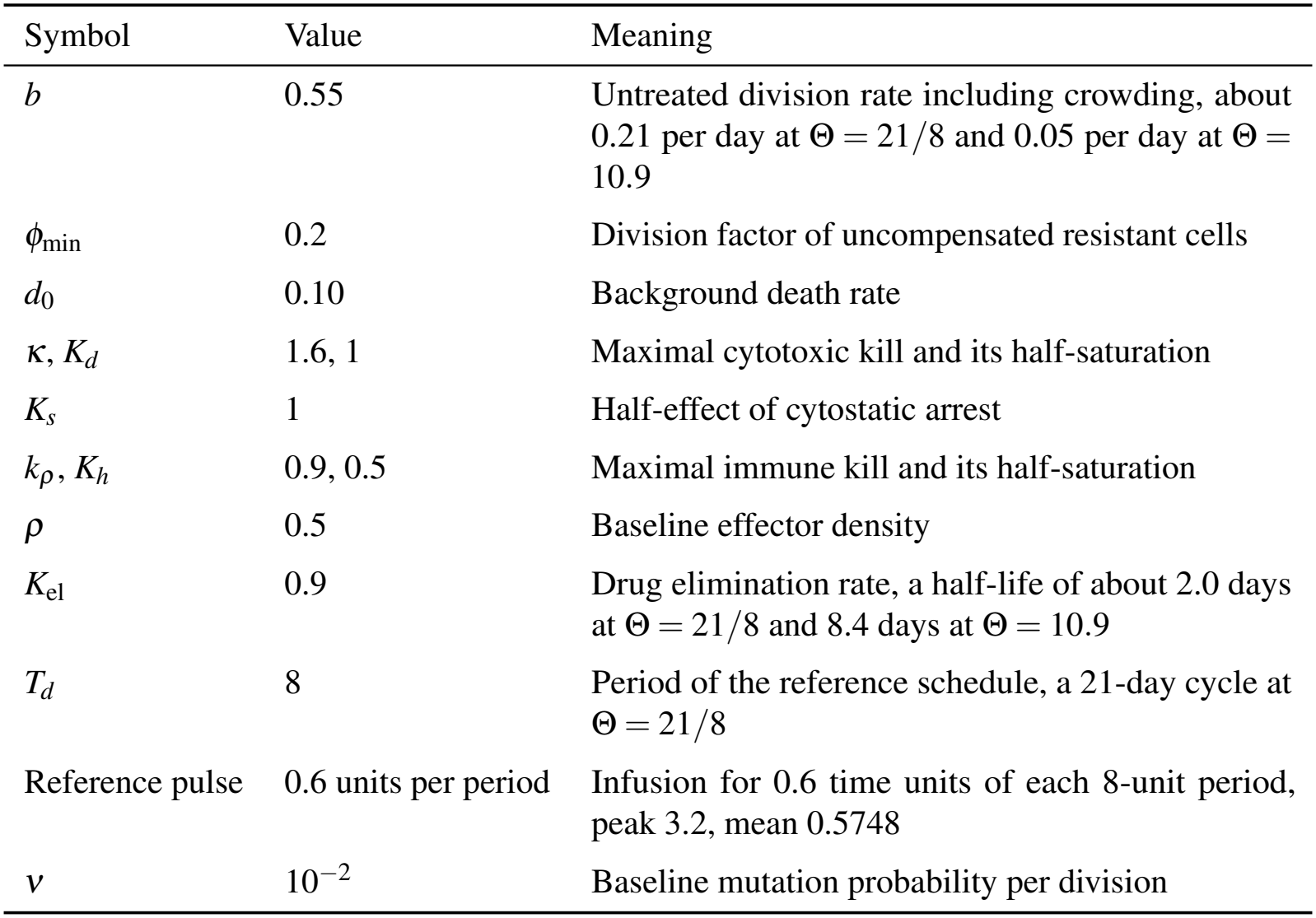
Parameters of the baseline model. Rates are per model unit and concentrations are in units of *K*_*s*_.

| Symbol | Value | Meaning |
|---|---|---|
| *b* | 0.55 | Untreated division rate including crowding, about 0.21 per day at Θ = 21/8 and 0.05 per day at Θ = 10.9 |
| *ϕ*<sub>min</sub> | 0.2 | Division factor of uncompensated resistant cells |
| *d*<sub>0</sub> | 0.10 | Background death rate |
| *κ*, *K<sub>d</sub>* | 1.6, 1 | Maximal cytotoxic kill and its half-saturation |
| *K<sub>s</sub>* | 1 | Half-effect of cytostatic arrest |
| *k<sub>ρ</sub>*, *K<sub>h</sub>* | 0.9, 0.5 | Maximal immune kill and its half-saturation |
| *ρ* | 0.5 | Baseline effector density |
| *K*<sub>el</sub> | 0.9 | Drug elimination rate, a half-life of about 2.0 days at Θ = 21/8 and 8.4 days at Θ = 10.9 |
| *T<sub>d</sub>* | 8 | Period of the reference schedule, a 21-day cycle at Θ = 21/8 |
| Reference pulse | 0.6 units per period | Infusion for 0.6 time units of each 8-unit period, peak 3.2, mean 0.5748 |
| *ν* | 10<sup>−2</sup> | Baseline mutation probability per division |

### A.2 Theorems and proofs

#### A.2.1 Setting and standard results

Cells carry one of finitely many types *x* ∈ *G* . A cell of type *x* alive at time *t* divides at rate *β*_*x*_(*t*) and dies at rate *δ*_*x*_(*t*), independently of all other cells. At a division the parent keeps its type and adds one offspring of type *y* with probability *m*_*xy*_ ≥ 0, where ∑_*y*_ *m*_*xy*_ = 1. The rates are bounded and piecewise continuous in time with finitely many breaks on every bounded interval, with *β*_*x*_ ≥ 0 and *δ*_*x*_ ≥ *δ*_min_ *>* 0. Let 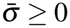 bound the total rate at which a cell moves between sites, which is 0 in this appendix because cells do not move. Appendix A.3 adds movement, so that the states are pairs of a type and a site and (3) gains the term ∑ _*j*_ *σ*_*x*_(*i, j*) (*u*_*x*_( *j*) − *u*_*x*_(*i*)) with *σ* ≥ 0. The arguments of Theorems 1, 4 and 23 and of Corollary 25 use only the independence of lineages and the cooperative structure of the equation, and they are unchanged by this term apart from the constant in the bound on *q*_*x*_. Drug, immune and crowding levels are prescribed functions of time, so rare lineages do not change their own environment.

Three properties of the branching process are taken as given. Lineages of distinct cells evolve independently given the configuration at a time *s*. The survival vector solves the backward equation

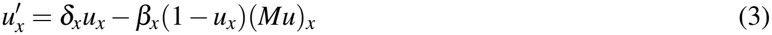

on every interval where the rates are continuous, and for periodic rates *u* is the largest periodic solution with values in [0, 1]. For one type with periodic rates, *u >* 0 if the mean net growth rate is positive and *u* ≡ 0 otherwise. These are standard properties of branching processes with bounded time-dependent rates, and the theorems below are proved directly for solutions of the backward equation.

*A*(*t*) = diag(*β*)*M* − diag(*δ*) is the mean matrix, with nonnegative off-diagonal entries. A solution of a differential equation is a continuous function that satisfies the equation at every point where the coefficients are continuous, unless it is stated to be absolutely continuous.

#### A.2.2 Composition risk

##### Theorem 1

(Linearity of risk in composition). *For any configuration n at time t, the probability that the whole population dies out is* 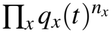 . *Hence R* = −log P(*extinction*) = ∑_*x*_ *n*_*x*_*w*_*x*_(*t*).

*Proof*. The lineages of the *n*_*x*_ cells of each type are independent, and the population dies out exactly when every lineage does. Taking logarithms gives the sum. The weights are finite because 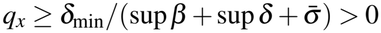, the probability that the first event of a founder is a death. □

*Remark* 2. If lineages interact, as through local crowding or rare clones that change the immune state, the product form fails and risk is not linear in composition.

##### Corollary 3

(Half-space and undetected types). *(a) For two schedules a and b, R*^*a*^(*n*) *< R*^*b*^(*n*) *exactly when* 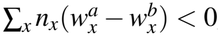, *so the compositions that favour a form an open half-space through the origin. (b) If the counts n*_*x*_ *of a set U of undetected types are known only to satisfy* 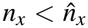, *their share of the risk satisfies* 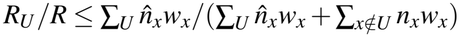.

*Proof*. Part (a) is Theorem 1 applied to both schedules. For (b), the share *R*_*U*_ */R* is increasing in each *n*_*x*_ with *x* ∈ *U*, so it is largest at 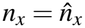. □

##### Theorem 4

(Martingale). *The process Z*_*t*_ = exp(−∑_*x*_ *n*_*x*_(*t*)*w*_*x*_(*t*)) *is a martingale and equals the conditional probability of eventual extinction given the history up to t. In particular the expected risk* E∑_*x*_ *n*_*x*_(*t*)*w*_*x*_(*t*) *never decreases in time*.

*Proof*. Let *ℱ*_*t*_ be the natural filtration. Extinction is an event of the future, and the process is Markov, so by Theorem 1 applied at time *t* the conditional probability of eventual extinction given 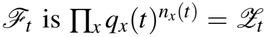. The conditional expectation of a fixed bounded random variable along a filtration is a martingale by the tower property. The risk *R*_*t*_ = −log *Z*_*t*_ is integrable, since *R*_*t*_ ≤ max_*x*_ *w*_*x*_ ∑_*x*_ *n*_*x*_(*t*) with *w*_*x*_ bounded by the argument of Theorem 1 and the mean population finite because the rates are bounded. For *s* ≥ *t*, Jensen’s inequality for the convex function −log gives E[*R*_*s*_ | *ℱ*_*t*_] ≥ −log E[*Z*_*s*_ | *ℱ*_*t*_] = −log *Z*_*t*_ = *R*_*t*_, and taking expectations gives E*R*_*s*_ ≥ E*R*_*t*_.

*Remark* 5. For the first-moment approximation *v*^′^ = − *Av*, the pairing of the mean population with *v* is exactly constant (Theorem 6), whereas the exact risk is conserved only through *e*^−*R*^.

##### Theorem 6

(Invariant pairing and logarithmic weights). *(a) If* 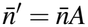 *and v*^′^ = −*Av on an interval, then* 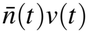 *is constant. (b) If q solves* 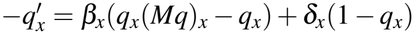 *with values in* (0, 1], *then w* = −log *q solves* 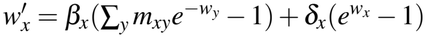.

*Proof*. (a) The product rule gives 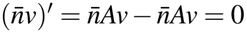 between breaks, and 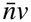 is continuous. (b) Use the chain rule with 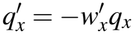 and divide by *q*_*x*_ *>* 0.

*Remark* 7. Under the assumption *δ*_min_ *>* 0 the weights are finite. If a type had no death (*δ* = 0) its survival could be 1 and its weight would be infinite.

##### Theorem 8

(Gradient of risk). *Fix a horizon* [0, *T* ], *a terminal survival vector u*(*T* ) = *u*_*T*_ ∈ [0, 1)^*G*^ *that does not depend on the schedule, and an initial composition n*^0^, *and let* 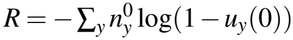. *Let the rates depend on a parameter p, with break points that do not move with p, and with the rates and their p-derivatives continuous in* (*t, p*) *on each interval between breaks. Then*

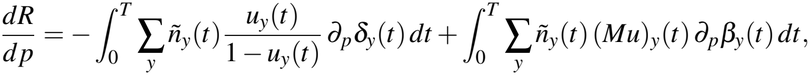

*where q* = 1 − *u and ñ solves* 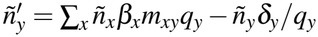 *with ñ*(0) = *n*^0^.

*Proof*. Differentiate (3) in *p*. Pair the variation *ξ* = *∂*_*p*_*u* with the solution *ψ* of the adjoint equation *ψ*^′^ = − (*∂*_*u*_*F*)^⊤^*ψ, ψ*(0) = *n*^0^*/q*(0), where *F* is the right side of (3) and *∂*_*u*_*F* its Jacobian in *u*. Here *q >* 0 on [0, *T* ] because *u*_*T*_ *<* 1. Then (*ψ* ·*ξ* )^′^ = *ψ* ·*∂*_*p*_*F*, and integration gives the formula after the substitution *ψ*_*y*_ = *ñ*_*y*_*/q*_*y*_, which solves the equation defining *ñ*. Differentiability of *u* in *p* holds on each interval where the coefficients are continuous by the theorem on differentiable dependence of solutions of ordinary differential equations on parameters and initial values, since the right side of (3) is polynomial in *u* and continuously differentiable in *p*, and it carries across the finitely many breaks because the value at each break is the initial value for the next interval.

##### Remark 9.

The vector *ñ* is the mean of the population conditioned on extinction, which branches with birth rates *β*_*x*_*m*_*xy*_*q*_*y*_ and death rates *δ*_*y*_*/q*_*y*_. Conditioning on extinction is a Doob transform with the space-time harmonic function 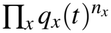, which gives these rates.

##### Remark 10.

If the terminal survival depends on the schedule, for example when drug or immune effects persist beyond the horizon, an extra boundary term appears.

#### A.2.3. Single-genotype identities

##### Theorem 11

(Kendall identity). *Let T >* 0, *let β, δ be bounded and piecewise continuous on* [0, *T* ], *and let u* : [0, *T* ]→(0, ∞) *solve u*^′^ = (*δ* − *β* )*u* + *βu*^2^. *With* 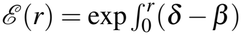,

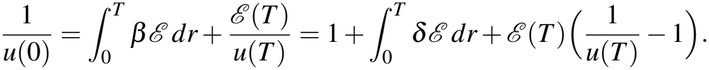

*Proof*. The function *Y* = 1*/u* satisfies *Y* ^′^ = (*β* −*δ* )*Y* − *β* between breaks, and *ℰ* ^′^ = (*δ* −*β* ) *ℰ* . Hence (*Y ℰ*)^′^ = −*β ℰ*, and integration over [0, *T* ] gives the first form. Since *β ℰ* = *δ ℰ* −*ℰ* ^′^, 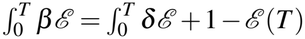, which gives the second.

##### Remark 12.

If *u*(*T* ) = 0 the lineage is already doomed at the horizon and the identity has no meaning.

##### Theorem 13

(Periodic single type). *Let one type have T*_*d*_*-periodic rates with mean net growth*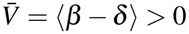, ⟨*β* ⟩ *>* 0 *and β* ≥ 0. *(a)* 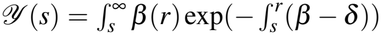 *dr is finite, positive and periodic, and is the only bounded solution of Y* ^′^ = (*β* −*δ* )*Y* −*β. (b) A positive periodic solution of u*^′^ = (*δ* −*β* )*u* + *βu*^2^ *equals* 1*/Y* . *(c) Every positive periodic solution satisfies* 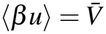. *If birth is constant*, ⟨*u*⟩ = 1 −⟨ *δ*⟩ */β, which depends on the schedule only through the mean death rate*.

*Proof*. Put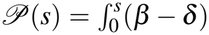. Then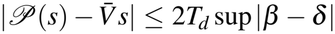, so the integrand of *Y* is bounded by a constant times 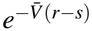, which gives finiteness. Periodicity follows from the substitution *r* ↦*r* + *T*_*d*_, positivity from ⟨*β*⟩ *>* 0, and the equation by differentiating under the integral sign, which gives *Y* ^′^ = (*β* − *δ* )*Y* − *β* . Two bounded solutions differ by *z*(*s*) = *z*(0)*e*^*P*(*s*)^, which is unbounded unless *z*(0) = 0. Part (b) holds because 1*/u* is a bounded solution. For (c), divide the equation by *u >* 0 to get (log *u*)^′^ = *δ* − *β* + *βu*, integrate over a period and use periodicity of log *u*.

##### Remark 14.

If 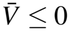 there is no positive periodic solution and the lineage dies out with certainty. If birth varies in time, ⟨*u*⟩ = 1 −⟨*δ* ⟩*/*⟨*β* ⟩ −Cov(*β, u*)*/*⟨*β* ⟩, and the timing of kill matters through the covariance.

##### Theorem 15

(Two-sided bound for a cytostatic pressure). *Let one type have constant death δ >* 0 *and periodic birth β with* inf *β >* 0 *and* ⟨*β* ⟩ *> δ, and let u be its positive* periodic *survival. Then*

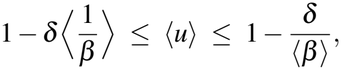

*with equality on either side only if β is constant. At equal mean cytostatic exposure, constant exposure therefore gives the lowest average survival when* 1*/β is concave in exposure, and the highest when β is concave in exposure*.

*Proof*. Put 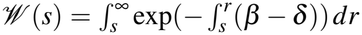, finite, positive and periodic as in Theorem 13, with *W* ^*′*^ = (*β* − *δ* )*W* − 1. Then 1 + *δ W* is a bounded solution of *Y* ^*′*^ = (*β* − *δ* )*Y* − *β*, so *u* = 1*/*(1 + *δ W* ). For the upper bound put *λ* = 1*/W* . Then *β* − *δ* = *W* ^*′*^*/W* + *λ* and ⟨*W* ^*′*^*/W* ⟩ = 0, so ⟨*λ* ⟩ = ⟨*β* ⟩ − *δ* . Since *u* = *λ/*(*λ* + *δ* ) and *λ* ↦ *λ/*(*λ* + *δ* ) is strictly concave, Jensen’s inequality gives ⟨*u*⟩ ≤ ⟨*λ* ⟩*/*(⟨*λ* ⟩ + *δ* ). For the lower bound put *ξ* = 1 + *δ W* and *z* = *W* ^*′*^. Then *β W* = *ξ* + *z >* 0, *δ/β* = (*ξ* − 1)*/*(*ξ* + *z*) and 1 − *u* = (*ξ* − 1)*/ξ* . The identity

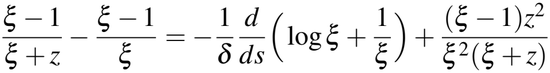

has a first term with zero average and a second term that is nonnegative, and zero only when *W* is constant. Averaging gives ⟨*δ/β*⟩ ≥ ⟨1− *u*⟩ . The consequence follows from Jensen’s inequality applied to 1*/β* or *β* as functions of exposure. For example 1*/β* is affine in exposure for the baseline cytostatic arrest. □

##### Remark 16.

If death also varies in time, birth and survival can be negatively correlated and the upper bound fails. Immune kill timed to coincide with high birth, for example in the drug holiday, gives such a case at small amplitude. If inf *β* = 0 the lower bound can become vacuous.

#### A.2.4 Intermediates and common holidays

##### Theorem 17

(Constant hazard minimises the survival of an intermediate). *Let an intermediate type divide at a constant rate β*_*a*_ *>* 0, *keep its own type at a division with probability m* = *m*_*aa*_ *∈*[0, 1), *and produce mutants whose lineages survive with a probability* ū_mut_ *>* 0 *that does not change in time, so that* (*Mu*)_*a*_ = *mu* + *ϖ with the constant ϖ* = (1 − *m*) ū_mut_ *>* 0. *Let its death rate δ*_*a*_ *>* 0 *be periodic. (a) A periodic survival u with values in* (0, 1) *exists and is the only positive periodic solution of u*^*′*^ = *δ*_*a*_*u* − *β*_*a*_(1 − *u*)(*mu* + *ϖ* ). *(b) If u*_*c*_ *is the survival under the constant death rate* ⟨*δ*_*a*_⟩, *then* ⟨*u*⟩ ≥ *u*_*c*_, *with equality only when δ*_*a*_ *is constant*.

*Proof*. Write Ξ(*v*) = (1 −*v*)(*m* + *ϖ/v*) on (0, 1]. Then Ξ^*′*^(*v*) = −*m* −*ϖ/v*^2^ *<* 0, Ξ^*′′*^(*v*) = 2*ϖ/v*^3^ *>* 0, Ξ(*v*) →∞ as *v* →0 and Ξ(1) = 0. For existence note that in reversed time the right side is *β*_*a*_*ϖ >* 0 at *u* = 0 and −*δ*_*a*_ *<* 0 at *u* = 1, so [0, 1] is invariant and the continuous period map sends [0, 1] into (0, 1) and has a fixed point. Uniqueness holds because two positive periodic solutions that differ at one time differ everywhere, say *u*_1_ *> u*_2_. Then (log *u*_1_ −log *u*_2_)^*′*^ = *β*_*a*_(Ξ(*u*_2_) −Ξ(*u*_1_)) *>* 0, which contradicts periodicity. This proves (a). Since Ξ is a continuous strictly decreasing map of (0, 1] onto [0, ∞) and ⟨*δ*_*a*_⟩ *>* 0, there is exactly one *u*_*c*_ ∈ (0, 1) with *β*_*a*_Ξ(*u*_*c*_) = ⟨*δ*_*a*_⟩ . The constant *u*_*c*_ solves the equation with the constant death rate ⟨*δ*_*a*_⟩, so by part (a) applied to that rate it is the survival under constant hazard. For minimality, dividing by *u* gives (log *u*)^*′*^ = *δ*_*a*_ *−β*_*a*_Ξ(*u*), and averaging gives ⟨*δ*_*a*_⟩ = *β*_*a*_⟨ Ξ(*u*) ⟩ ≥ *β*_*a*_Ξ(⟨*u* ⟩) by Jensen’s inequality. Since *β*_*a*_Ξ(*u*_*c*_) = ⟨*δ*_*a*_⟩ and Ξ is decreasing, ⟨*u* ⟩≥ *u*_*c*_. Equality forces *u*, and hence *δ*_*a*_, to be constant. □

##### Remark 18.

Because the theorem holds mean hazard fixed, comparing schedules at equal concentration brings in dose-response curvature, and strongly convex kill can let pulses outperform constant dosing despite a shared holiday. Likewise, when the mutants’ survival varies across the cycle, as for the corner genotypes of the eight-genotype model, the gap penalty narrows.

##### Theorem 19

(Per-type balance). *If u is a periodic solution of* (3) *with values in* (0, 1], *then* ⟨*β*_*x*_(1−*u*_*x*_)(*Mu*)_*x*_*/u*_*x*_⟩ = ⟨*δ*_*x*_⟩ *for every type*.

*Proof*. Divide (3) by *u*_*x*_ and integrate (log *u*_*x*_)^*′*^ over a period. □

##### Remark 20.

If some type has zero survival at some time, the identity loses meaning for that type.

##### Theorem 21

(Periodic Floquet identity). *Let ω be a periodic solution of ω*^*′*^ = *A*^⊤^*ω* −*ζω, where ζ is the exponential growth rate of the mean population (the Floquet exponent of A), and u a periodic solution of* (3). *Then*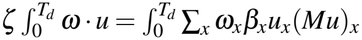. *If in addition ω >* 0, *u >* 0, *β* ≥ 0 *and some β*_*x*_ *has positive integral, then ζ >* 0, *so a lineage can survive a periodic schedule only if the mean population grows*.

*Proof*. Equation (3) can be written *u*^*′*^ = −*Au* + *β* ° *u* °*Mu*. Differentiate *ω* · *u*, integrate over a period and note that the terms in *A* cancel. For positivity, (*Mu*)_*x*_ *>* 0 because the rows of *M* are probability vectors. □

##### Remark 22.

Suppose the graph of *M* is strongly connected and every *β*_*x*_ has positive integral, as for *ν >* 0 on the cube. The monodromy matrix of *ω*^*′*^ = *A*^⊤^*ω* is then nonnegative and irreducible, so the Perron-Frobenius theorem gives *ω >* 0 and a real *ζ* with 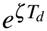 its spectral radius. At *ζ* ≤0 the only periodic solution in [0, 1] is then *u*≡0, since a nonzero such *u* is positive by irreducibility.

#### A.2.5 Comparison

##### Theorem 23

(Comparison lemma). *Let* 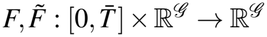 *be measurable in time and Lipschitz in the state with constant L*_*F*_ ≥ 0 *in the maximum norm, uniformly in time. Assume that each F*_*x*_ *is nondecreasing in every coordinate other than x and that* 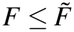. *Let v*, 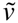 *be absolutely continuous with v*^*′*^ = *F*(*t, v*) *and* 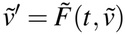 *almost everywhere, and* 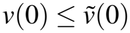. *Then* 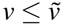*on* 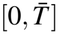. *The same holds if v is only a subsolution, v*^*′*^ ≤ *F*(*t, v*) *almost everywhere, and* 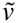 *only a supersolution*, 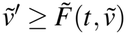.

*Proof*. Fix *ς >* 0 and let 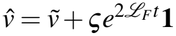. Suppose 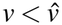 fails somewhere, and let *t*^∗^ *>* 0 be the first time at which some coordinate *x* has 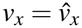. Put 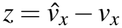, positive before *t*^∗^ and zero at *t*^∗^. For almost every *t* shortly before *t*^∗^, the Lipschitz bound, 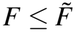 and the monotonicity in other coordinates give, using only the inequalities *v*^*′*^ ≤ *F* and 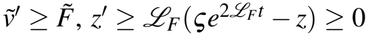. An absolutely continuous function with nonnegative derivative almost everywhere is nondecreasing, so *z*(*t*^∗^) *>* 0, a contradiction. Let *ς* → 0. □

##### Remark 24.

Without monotonicity in other coordinates the order can be lost. With *F*(*v*) = (− *v*_2_, 0), *v*(0) = (0, 0) and 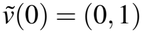, the first coordinate of 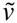 becomes negative while that of *v* stays at 0.

##### Corollary 25

(Monotonicity in the vital rates). *If one schedule gives every type a lower birth rate and a higher death rate than another at all times, with the same terminal survival, every type survives less often under it. In particular, one more cycle never raises the risk of regrowth when treatment worsens the rates of every type*.

*Proof*. Apply Theorem 23 to the backward equation in reversed time, after replacing every *u*_*x*_ in its right side by min {1, max {0, *u*_*x*_} }. The modified field is globally Lipschitz and cooperative, it is ordered in the same way as the rates, and it equals the original on [0, 1]^*G*^, where the solutions stay. □

##### Remark 26.

The conclusion can fail when treatment improves the rates of some type, as when chemotherapy removes immune effectors that would otherwise kill visible cells.

#### A.2.6 Schedules under a fixed budget

##### Theorem 27

(Front-loading in dosing bins). *Divide* [0, *T* ] *into n*_b_ *bins of length* Δ_b_. *Let one type have birth β* (*a*_*i*_) *and death d*_0_ + *K* (*c*_*i*_) + *j*(*ρ*_*i*_) *in bin i, with β positive and nonincreasing, K, j* ≥ 0 *nondecreasing, d*_0_ ≥ 0, *and terminal survival u*_*T*_ ∈ (0, 1] *that does not depend on the schedule, and suppose the constraints depend only on the multiset of doses in each pressure channel. Then sorting each pressure channel’s doses into decreasing order never raises the survival of a cell present at time 0. With linear kill, a dose cap c*_max_ *and a budget* 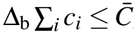, *the schedule* 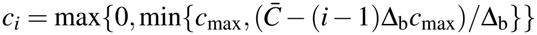*is optimal*.

*Proof*. By Theorem 11 the survival is 1*/J* with 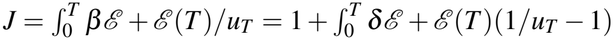. Each form needs the other rate held fixed, so the two sortings are applied one after the other. For a step function *f* with decreasing rearrangement *f* ^↓^ and *r* = *k*Δ_b_ + *s* with *k* an integer and 0 ≤ *s <* Δ_b_,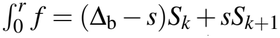, with *S*_*k*_ the sum of the first *k* values, and any *k* values sum to at most the *k* largest. Hence 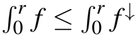 for every *r*.

Sorting arrest decreasingly makes birth increasing and lowers 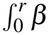 for every *r*, which raises ℰ pointwise and, by the second form with *δ* ≥0 and *u*_*T*_ ≤1, raises *J*. Sorting the kill channels then raises 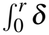 for every *r*, which raises ℰ and, by the first form, raises *J*. For linear kill, let *S*_*k*_ be the sum of the first *k* doses of a sorted admissible schedule. Then 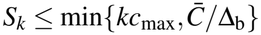for every integer *k*, with equality for every *k* for the stated schedule. By the formula for 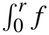 above, 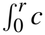is then largest for the stated schedule at every *r*, so 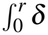 is largest, ℰ is largest, and by the first form *J* is largest. □

##### Remark 28.

Constraints that depend on timing, such as bone-marrow recovery between doses, are not of this kind, and front-loading can then be beaten. Weekly docetaxel, which lowered neutropenia relative to three-weekly dosing in a meta-analysis of randomised trials in metastatic breast cancer [40], is the clinical form this exception would take. For lineages that arise during treatment at random times the relevant objective is the phase average, to which Theorems 13 to 17 apply.

##### Proposition 29

(Taper under concave kill). *In continuous time, under the hypotheses of Theorem 27 with arrest held fixed so that only the cytotoxicity channel varies, a budget*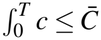 *with* 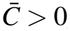, *a cap c*_max_ *and kill K that is continuously differentiable with K* ^*′*^ *>* 0 *and K* ^*′*^ *strictly decreasing*, 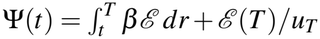, *which is positive and strictly decreasing. Every optimal schedule either equals c*_max_ *almost everywhere or uses the whole budget, and there is a constant η >* 0 *such that, for almost every t*,

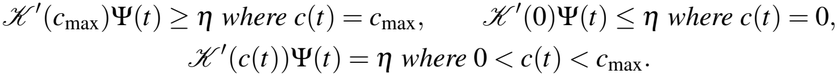

*Equivalently c*(*t*) *maximises K* (*c*)ψ(*t*) − *ηc over* [0, *c*_max_], *so*

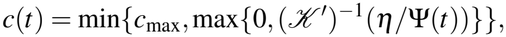

*with the conventions* (*K* ^*′*^)^−1^(*y*) = *c*_max_ *for y* ≤*K* ^*′*^(*c*_max_) *and* (*K* ^*′*^)^−1^(*y*) = 0 *for y* ≥ *K* ^*′*^(0). *Any optimal schedule is therefore nonincreasing, equal to the cap on an initial interval, a continuous strictly decreasing taper in between, and zero on a final interval, any of which may be empty. The proposition does not show that an optimal schedule exists*.

*Proof*. By the first form in Theorem 11, a perturbation Δ of the death rate with 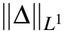 small changes *J* by 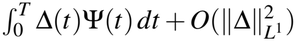, because *J* depends on *δ* through the cumulative integrals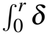 and 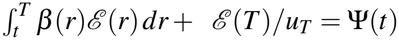 by Fubini’s theorem. Since ψ^*′*^ = −*β* ℰ *<* 0, ψ is strictly decreasing, and ψ *>* 0. If the budget is slack and *c < c*_max_ on a set of positive measure, raising *c* there raises *J* because *K* ^*′*^ *>* 0 and ψ *>* 0, so an optimum uses the whole budget unless *c* = *c*_max_ almost everywhere. Fix *ς*_0_ *>* 0 and disjoint sets *V*_1_ ⊂ *{c > ς*_0_} and *V*_2_ ⊂ *{c < c*_max_ *−ς*_0_} of equal measure *a*. Lowering *c* by *ς* ≤ *ς*_0_ on *V*_1_ and raising it by *ς* on *V*_2_ keeps the schedule admissible and changes *J* by 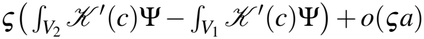, using the mean value theorem for *K* and the continuity of *K* ^*′*^. At an optimum this is at most 0 for all such sets. Shrinking *V*_1_ and *V*_2_ to Lebesgue points of *K* ^*′*^(*c*)ψ, which exist almost everywhere by the Lebesgue differentiation theorem, and letting *ς*_0_ → 0 gives *K* ^*′*^(*c*(*t*_2_))ψ(*t*_2_) ≤*K* ^*′*^(*c*(*t*_1_))ψ(*t*_1_) for almost every *t*_1_ ∈ {*c >* 0} and *t*_2_ ∈ {*c < c*_max_} . With *η* the essential infimum of *K* ^*′*^(*c*)ψ over {*c >* 0}, this says *K* ^*′*^(*c*)ψ ≥*η* almost everywhere on {*c >* 0} and *K* ^*′*^(*c*)ψ ≤*η* almost everywhere on {*c < c*_max_ }, which are the three conditions. Because *K* is strictly concave, *c⟼ K* (*c*)ψ(*t*) −*ηc* has a unique maximiser on [0, *c*_max_], characterised by the same three conditions, and it is the stated expression. As ψ decreases, *η/*ψ(*t*) increases, so the maximiser is nonincreasing in *t* and continuous where it lies strictly between 0 and *c*_max_. The conditions are necessary only, since *J* is not concave in *c*. □

##### Proposition 30

(Burden at the end of a course). *For one type with fixed birth and death d*_0_ + *K* (*c*), *the mean number of cells at time T is n*_0_ exp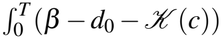, *which depends on the schedule only through*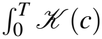. *At equal exposure* 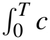, *with the cap respected, the constant schedule maximizes*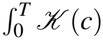*when K is strictly concave and is the only maximiser up to null sets, so it minimises the mean burden at T* .

*Proof*. The mean solves a linear equation with rate *β* −*d*_0_ −*K* (*c*), which gives the formula. Jensen’s inequality in its strict form gives the rest. □

##### Remark 31.

Rearranging a schedule into decreasing order leaves this objective unchanged, so for final burden front-loading has no advantage.

##### Theorem 32

(The toxicity budget binds). *Suppose that raising exposure by a small amount on any set of positive measure where it is below the cap strictly lowers the risk of every schedule with positive survival, and that the toxicity measure is continuous along such increases. If an optimal schedule is below the dose cap on a set of positive measure and gives positive survival, it uses the whole toxicity budget*.

*Proof*. If the budget were not used up, raising exposure by a small amount where it is below the cap would keep the schedule feasible and strictly lower the risk. □

##### Remark 33.

The hypothesis on risk is a condition on the model and not a consequence of the theorem. It holds for one type with constant division and kill that rises strictly with exposure, since by Theorem 13 the average survival is then 1 −⟨*δ*⟩ */β* . It can fail when more exposure also protects some cells, for instance by selecting a resistant state, and the theorem then says nothing.

##### Remark 34.

Strict monotonicity is established for one genotype with constant division. For coupled genotype networks Corollary 25 gives only weak monotonicity, so this argument does not show that the budget is used up, and neither does it for schedules that already achieve *u≡* 0.

##### Theorem 35

(Kill against toxicity). *Let one type have constant birth β and death d*_0_ + *K* (*c*), *with K continuous and nondecreasing, and restrict to schedules with β >* ⟨*d*_0_ + *K* (*c*) ⟩, *so that average survival* 1 −⟨*d*_0_ + *K* (*c*) ⟩ */β falls as the mean kill* ⟨*K* (*c*) ⟩*rises (Theorem 13). Let toxicity be the average* ⟨*τ*(*c*) ⟩ *of an instantaneous effect τ, continuous and strictly increasing with τ*(0) = 0, *and let the budget be* 0 *< τ*_0_ *< τ*(*c*_max_). *Write* Γ = *K* ∘ *τ*^−1^. *If* Γ *is concave and the constant schedule with τ*(*c*) = *τ*_0_ *satisfies β > d*_0_ + ⟨*K*⟩, *it maximises the mean kill among the admissible schedules. If* Γ *is convex and the schedule that is at the cap for a fraction τ*_0_*/τ*(*c*_max_) *of the time and at zero otherwise satisfies the same inequality, it maximises the mean kill. Otherwise no schedule in the class attains the supremum, which is β* − *d*_0_ *and is approached by scaling the exposure down*.

*Proof*. Put *z* = *τ*(*c*). The constraint is ⟨ *z* ⟩≤*τ*_0_ and the objective is ⟨ Γ(*z*) ⟩, with Γ nondecreasing. If Γ is concave, Jensen’s inequality gives ⟨ Γ(*z*) ⟩ ≤ Γ(*τ*_0_), attained by the constant schedule. A convex Γ lies below its chord on [0, *τ*(*c*_max_)], so ⟨ Γ(*z*) ⟩ ≤ Γ(0) + *τ*_0_(Γ(*τ*(*c*_max_)) −Γ(0))*/τ*(*c*_max_), attained by the on and off schedule. Each of the two schedules is in the class by assumption, so it is the maximiser within it. If the named schedule has mean kill at least *β* − *d*_0_, scaling its exposure by a factor below 1 gives a schedule in the class whose mean kill is arbitrarily close to *β* − *d*_0_, and every schedule in the class has mean kill below *β* − *d*_0_, so the supremum is not attained. □

##### Remark 36.

With mixed curvature the optimum uses only the levels at which the concave envelope of Γ touches Γ. For a neutropenia nadir, which is a transient minimum rather than an average of an instantaneous effect, computations follow the same rule only in the regimes of Section 3.5.3, and the statement is not proved. Drugs that also slow division are not covered.

##### Theorem 37

(Immune pulsing). *Let one type have constant birth and immune kill j*(*ρ*(*t*)) *with j continuous, and compare each schedule of effector availability with values in an interval I against the constant schedule of the same mean, over all mean densities in I, with every schedule giving positive survival. Pulsed availability gives lower average survival than constant availability for every nonconstant schedule if and only if j is strictly convex on I*.

*Proof*. By Theorem 13 average survival is 1 − ⟨*δ*⟩/*β*, so the comparison is between ⟨*j*(*ρ*)⟩ and *j*(⟨*ρ*⟩). Strict convexity gives the strict inequality for every nonconstant schedule. Conversely, applying the hypothesis to two-level schedules with values *a, b* ∈ *I* and all fractions *p* ∈ (0, 1), whose means run over *I*, gives *p j*(*a*) + (1 − *p*) *j*(*b*) *>j*(*pa* + (1 − *p*)*b*) for *a*≠ *b*, which is strict convexity. At a single mean the hypothesis gives less: for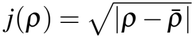 every nonconstant schedule of mean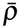 beats the constant one, yet *j* is concave on each side of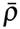. □

##### Remark 38.

Where immune kill saturates in effector density, constant availability wins. No tumour data yet give the shape of immune kill against effector density.

#### A.2.7 Reversible resistance and progression time

##### Theorem 39

(Cost additivity decides between simultaneous and alternating pressure). *Let resistance be a fast reversible state. A cell resisting the drug, the immune channel or both pays growth costs χ*_10_, *χ*_01_, *χ*_11_ ≥0 *and is fully protected from the corresponding kill. Let G*(*k*_*c*_, *k*_*I*_) = −min{*k*_*c*_ + *k*_*I*_, *χ*_10_ + *k*_*I*_, *χ*_01_ + *k*_*c*_, *χ*_11_} *be the best growth rate relative to unchallenged growth at kill levels* (*k*_*c*_, *k*_*I*_), *so that G*(0, 0) = 0. *Then G is convex. In a simultaneous schedule both kills are at levels* 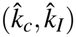 *during a fraction f of the time and zero otherwise. In an alternating schedule the drug acts alone at level* 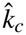 *during a fraction f and the immune channel alone at level* 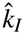 *during a disjoint fraction f, with* 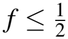, *so both channels have the same duty and mean kill in both schedules. The simultaneous schedule exceeds the alternating one in mean growth by f* Δ*G, where*

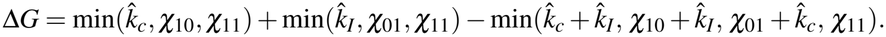

*Under strong pressure*, 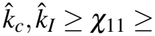 max(*χ*_10_, *χ*_01_), *this equals χ*_10_ + *χ*_01_ − *χ*_11_.

*Proof. G* is a maximum of affine functions of the kill levels and hence convex. The mean growth is 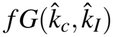 for the simultaneous schedule and 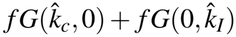 for the alternating one, and the formula for Δ*G* follows by evaluating the four minima, using 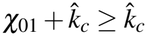 and 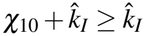, and each minimum simplifies as stated under strong pressure. □

##### Remark 40.

Under strong pressure, simultaneous pressure is better for the treater when double resistance costs more than the two single costs together, and alternation when it costs less. For genetically fixed resistance the long-run growth rate of every clone depends only on the mean kill, so timing between channels does not change which clone is fittest.

##### Theorem 41

(Progression time). *Let burden be* 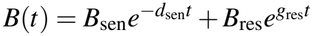 *with B*_sen_, *B*_res_, *d*_sen_, *g*_res_ *>* 0, *and let t*_p_ *satisfy B*(*t*_p_) = *B*^*^ *and B*^′^(*t*_p_) *>* 0. *Then*

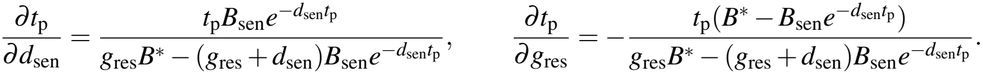

*When sensitive cells are a small fraction of the burden at progression, progression time depends on the regrowth rate and hardly on the regression rate*.

*Proof*. Differentiate 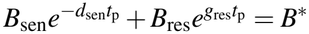 implicitly. □

##### Remark 42.

If the crossing is tangential the progression time is not differentiable in the rates.

### A.3 Large tumours and tissue structure

#### A.3.1 Setting

Tissue is a finite set *S* of sites, each holding of order *N* cells, so the tumour holds about *N* |*S*|cells. Bulk types *ℬ* are abundant and rare types *ℛ* are mutants. Given its environment, a cell of type *g* at site *i* divides at rate *β*_*g*_(*i*, **e**), dies at rate *δ*_*g*_(*i*, **e**) and moves to site *j* at rate *σ*_*g*_(*i, j*), independently of other cells. The environment **e**(*i,t*) collects crowding, local drug concentration, effector density and immune state, and is a causal functional of the density path and of the dosing schedule. When a bulk cell divides, a rare founder of type *r* is added with probability 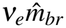, and the bulk path does not depend on it. Divisions among rare types follow a row-stochastic matrix *M*.

The bulk limit is the deterministic system for the bulk densities *z*_*b*_(*i,t*) in the environment they generate. A rare clone in that environment survives with probability *u*_*r*_(*i,t*), the solution of

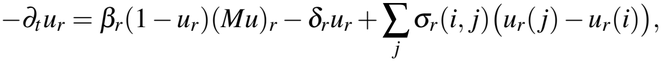

and its weight is *w*_*r*_ = −log(1 − *u*_*r*_). The expected number of established resistant lineages is

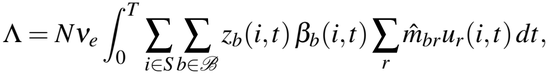

where the division rate appears because *ν*_*e*_ is a probability per division. Where *ν* is used for the same probability, as in Theorem 47, *ν*_*e*_ = *ν*. Write 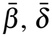 and 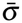 for the suprema of the division rates, the death rates and the total movement rates ∑ _*j*_ *σ*_*g*_(*i, j*), and *T* for the horizon of treatment. The hypotheses are the following.

(H1) The rates are bounded.

(H2) The rates are Lipschitz in the environment.

(H3) The environment is Lipschitz in the density path, uniformly up to each time.

(H4) Rare types do not produce bulk offspring and do not affect the bulk environment.

(H5) The bulk initial densities *z*^*N*^(0) are within *χ*_*N*_ of the limit densities *z*(0), with *χ*_*N*_ → 0.

(H6) The bulk limit stays inside a bounded region at distance at least Δ_0_ *>* 0 from its boundary, and 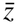 bounds the total bulk density at a site.

#### A.3.2 Poisson reduction

##### Theorem 43

(Poisson reduction). *Assume (H1) to (H6) with a fixed number of sites, and let the environment be computed from the bulk alone. Let W*^*N*^ *be the number of rare founders created during treatment whose lineages establish, where establishment means survival to a fixed horizon or reaching a fixed number of target cells before it. Survival after treatment is included by giving u the terminal value at T of the survival probability in the post-treatment bulk limit, taken as given and Lipschitz in the environment, so that the coupling in the proof runs on* [0, *T* ] *only. As N* →∞ *with Nν*_*e*_ *fixed, so that ν*_*e*_→ 0, *with rare founders independent of the bulk given its path, W*^*N*^ *converges in total variation to a Poisson variable with mean* Λ. *The distance is bounded by the sum of a term of order* 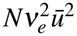, *with ū* = sup *u*_*r*_, *a term of order Nν*_*e*_(*χ*_*N*_ + *N*^−1*/*2^), *and a term of order* 1*/N for the event that the bulk leaves the bounded region. With Nν*_*e*_ *fixed the bound tends to zero, at rate N*^−1*/*2^ *when χ*_*N*_ = *O*(*N*^−1*/*2^). *In the limit, the numbers of established founders whose types, sites and birth times fall in finitely many disjoint sets are independent Poisson variables, whose means are the integrals over those sets of the intensity* 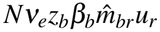, *and the probability that no rare lineage establishes is* exp(−⟨*n*^0^, *w*(0)⟩ −Λ), *with an error of order* |*n*^0^|(*χ*_*N*_ + *N*^−1*/*2^) *from the pre-existing cells that also tends to zero if* |*n*^0^| *grows slowly enough with N*.

*Proof*. Constants *C* depend only on the bounds in (H1) to (H6), on *T*, |*S*| and the number of bulk types. Let Δ_0_ be the margin of (H6), *K* a common Lipschitz constant for the bulk drift and for the dependence of the rates on the density path (by (H2) and (H3)), and Δ_*N*_ = sup_*t*≤*T*_ |*Z*^*N*^(*t*) − *z*(*t*)| for the bulk densities *Z*^*N*^.

The bulk path is built first and the founders are marks on it. At the *j*th bulk division, of type *b* _*j*_ at site *i* _*j*_ and time *t* _*j*_, a founder of type *r* is added with probability 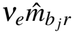, independently of everything else given the bulk path. By (H4) the environment **e**^*N*^ is a functional of the bulk path, so given the path the founders’ lineages are independent branching processes with time-dependent rates. Let *u*^*N*^ be the establishment probability in **e**^*N*^ and 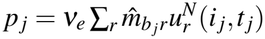. Given the path, *W*^*N*^ = ∑ _*j*_ *ξ*_*j*_ with independent Bernoulli variables *ξ*_*j*_ of means *p* _*j*_. Let *D*_*N*_ be the number of bulk divisions up to the horizon *T* .

The establishment probability changes little with the environment. Let *η* bound the difference between two environments on [0, *T* ]. Run lineages in both from the same randomness. Every living cell carries a clock ringing at the dominating rate 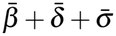, with 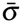 a bound on the total movement rate, and every ring carries a uniform mark that selects division, death or a move according to the current rates. Offspring types are drawn from *M*, which does not depend on the environment, with the same randomness. The two lineages coincide until a mark falls between their rate profiles. By (H2) this happens at a rate at most *Cη* per living cell, and the expected number of living cells at time *s* is at most 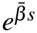. So the lineages differ on [0, *T* ] with probability at most 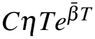. Establishment, whether survival to the horizon or reaching a fixed number of target cells before it, is determined by the path of the lineage together with the terminal value at *T*, which is Lipschitz in the environment by assumption, hence |*u*^*N*^ − *u*| ≤ *Cη*.

Next we control the bulk. Write 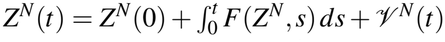, where *F* is the drift of the densities and *V* ^*N*^ a martingale. Every event changes one density by 1*/N* and occurs at rate at most *CN*, so the predictable quadratic variation of *V* ^*N*^ up to the exit time below is at most *CT/N*. Let *τ* be the first time |*Z*^*N*^ − *z*| ≥ Δ_0_, so that the path stays in the bounded region of (H6) before *τ*. Doob’s inequality gives Esup_*t*≤*T*_ |*V* ^*N*^(*t* ∧ *τ*)|^2^ ≤ *C/N*. By (H2) and (H3), *F* is *K*-Lipschitz in the path on the region, and Gronwall’s inequality gives sup_*t*≤*T* ∧*τ*_ |*Z*^*N*^ − *z*| ≤ (*χ*_*N*_ + sup_*t*≤*T*_ |*V* ^*N*^(*t* ∧ *τ*)|)*e*^*KT*^ . Let *O*_*N*_ = {*τ > T* }. Then

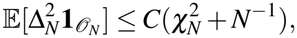

and for *N* large enough that 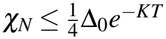, Chebyshev’s inequality gives 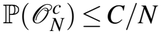. On *O*_*N*_ the environments **e**^*N*^ and **e** differ by at most *K*Δ_*N*_. The division count is dominated by the number of births in a pure birth process with rate 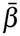 started from *CN* cells, so E*D*_*N*_ ≤ *CN* and 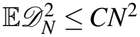.

We now compare the founder count with a Poisson variable. Put Λ_*N*_ = ∑ _*j*_ *p* _*j*_. Le Cam’s inequality [21] bounds the distance between the conditional law of *W*^*N*^ and the Poisson law with mean Λ_*N*_ by 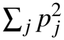, and the distance between Poisson laws with means *a* and *b* is at most |*a* − *b*|. Integrating over the bulk path,

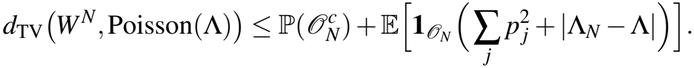

On 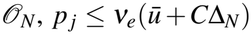 by stability, so 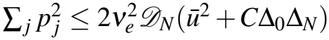. By the Cauchy–Schwarz inequality, 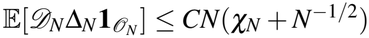, and as *ν*_*e*_ ≤ 1 the expectation of the sum is at most 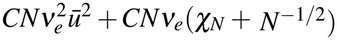.

It remains to compare the random mean with Λ. Let 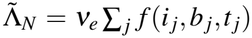 with 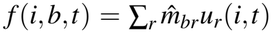, which uses the limit *u* and is deterministic. Then 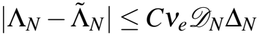 on *O*_*N*_, whose expectation is at most *CNν*_*e*_(*χ*_*N*_ + *N*^−1*/*2^) as above. The divisions of bulk type *b* at site *i* have predictable intensity 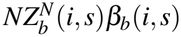 with the rate computed in **e**^*N*^, so ∑_*j*_ *f*(*i*_*j*_, *b*_*j*_, *t*_*j*_) is the integral of this intensity against *f* plus a martingale of second moment at most *CN*. Comparing with 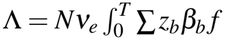 *dt* and using the Lipschitz bounds, 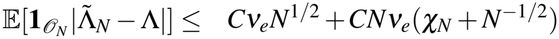. Collecting the terms gives the three terms of the theorem.

The statement about founder counts follows by the same steps with the Bernoulli marks replaced by indicator vectors over *m* disjoint cells of types, sites and birth times together with their complement. Le Cam’s inequality for such vectors gives the same bound 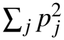, since each mark falls in at most one cell, and the means of the cells differ from their limits by at most the sum of the errors above, in which only the martingale term grows, by a Factor 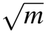. The bound therefore holds with *C* replaced by *C* 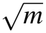 for a fixed number of cells. This is convergence of the finite-dimensional distributions of the counts, which is the form stated in the theorem. For the last statement, given the bulk path the pre-existing rare lineages are independent of the founders, so the probability that none establishes is exp(−⟨*n*^0^, *w*^*N*^(0)⟩) ∏ _*j*_(1 − *p* _*j*_) with the weights computed in **e**^*N*^. By stability *w*^*N*^ → *w*, and the product is within the bound above of *e*^−Λ^, with an error of order |*n*^0^|(*χ*_*N*_ + *N*^−1*/*2^) from the weights, which gives exp(−⟨*n*^0^, *w*(0)⟩ −Λ) in the limit.

##### Remark 44.

Pre-existing cells are weighted by *w* and new founders by *u*. A mutation probability that is not small makes the first error term large, and the exact multitype branching process then applies directly. When few cells share a crowding neighbourhood, the branching approximation of a founder’s fate carries a bias that falls as the neighbourhood grows. Large Λ keeps the Poisson form and means that many independent resistant clones are expected.

*Remark* 45 (Feedback of rare clones). Rare clones that change their own environment, through crowding, antigen load or drug consumption, may shift the established count. A coupling by thinning suggests a shift of at most the order of the rare mass per site divided by *N*, though this is not proved and no lower bound is available. Simulations and a heuristic argument suggest that at fixed *ν*_*e*_ this fraction does not shrink as *N* grows.

#### A.3.3 Size law and mutation count

##### Proposition 46

(Dependence on size). *Fix the internal mutation matrix M. In the limit of Theorem 43, the law of the number of newly established lineages depends on tumour size and entry probability only through Nν*_*e*_, *and* log ℙ (*no new resistant lineage*) = −*Nν*_*e*_Λ_1_ *with* Λ_1_ *independent of N. If the tumour consists of independent units of fixed size whose microenvironments follow a fixed histogram*, log ℙ (*cure*) *is exactly additive over units and so linear in N, without any Poisson step. If units exchange neither cells nor environment*, Λ *is the sum of the expected numbers for the units*.

*Proof given Theorem 43*. The expected number of established lineages in Theorem 43 is *Nν*_*e*_ times an integral that does not depend on *N*, and it is additive over units that do not interact. If the tumour consists of *N/N*_u_ non-interacting units of *N*_u_ cells whose microenvironments follow a fixed histogram, additivity gives Λ = (*N/N*_u_) ∑ _*j*_ *p* _*j*_Λ _*j*_ and 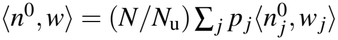, where *p* _*j*_ are the histogram weights and Λ _*j*_, 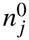 the expected number of established lineages and pre-existing population of a unit of kind *j*, so log P(cure) = −⟨*n*^0^, *w*⟩ − Λ is linear in *N*.

##### Theorem 47

(Mutation count). *Suppose one probability ν drives every mutation and escape needs k mutations, where k* − 1 *is the smallest number of further mutations from an entry type to a target type. Assume that establishment means survival forever under a fixed post-treatment environment or reaching a fixed number of target cells (H7), that the same-type clone of every type other than a target type dies out with probability one with expected total cell-time bounded by* 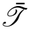 *(H8), that this bound holds uniformly as ν* → 0 *(H8*^′^*), and that the total mutation probability per division is at most ν (H9). Then for small ν*

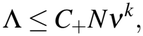

*and an intermediate type a that lies* dist(*a*) *mutations from a target satisfies* 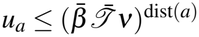 *when* 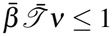, *while a type that cannot reach a target has u*_*a*_ = 0. *If in addition each step of a shortest path has probability at least a fixed multiple of ν, cells on the path divide at a rate bounded below, the bulk parent of the entry type is present at a density bounded below, divides at a rate bounded below and gives an offspring of the entry type with probability bounded below, on a set of times of positive measure in the founding window, an established target survives with probability bounded below and, when establishment means reaching target cells, founding happens a fixed margin before the horizon, all with bounds that do not depend on ν, on the site or on the time within the window, then also* Λ ≥ *C*_−_*Nν*^*k*^. *Condition (H8*^′^*) holds when the expected total cell-time of the same-type clone of every intermediate at ν* = 0 *is finite, as it is when that clone’s long-run mean net growth rate after treatment is negative*.

*Proof of the upper bound*. Put 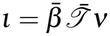 and take *ν* small enough that *ι* ≤ 1. Read (H8) as holding for a clone started at any site and time. For *m* ≥ 0 let *û*_*m*_ be the supremum of *u*_*y*_ over all types *y* with dist(*y*) ≥ *m*, all sites and all starting times, where types that cannot reach a target have infinite distance and *u*_*y*_ = 0. Then *û*_0_ ≤ 1, and we show *û*_*m*_ ≤ *ιû*_*m*−1_ for *m* ≥ 1, which gives *û*_*m*_ ≤ *ι*^*m*^ and so *u*_*a*_ ≤ *ι*^dist(*a*)^. A type that cannot reach a target has *u*_*y*_ = 0, because every descendant of such a type is again of such a type, and its clones form a branching process whose mean offspring number is at most *ι* ≤ 1 and in which no clone is certain to produce a mutant, so the lineage dies out.

Let dist(*a*) ≥ *m* ≥ 1. The clone of a founder of type *a* dies out with probability one and, since *a* is not a target type, it holds no target cells, so the lineage establishes only if the lineage of some mutant offspring of the clone does. When establishment means reaching several target cells, read the implication and the bound below with establishment replaced throughout by the production of one target cell, which is the more likely event. Given its type, site and birth time, the lineage of each mutant offspring has the law of a lineage started from one such cell, by the branching property. The union bound gives

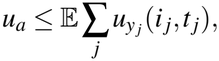

where the sum runs over the mutant offspring of the clone, of types *y* _*j*_ born at sites *i* _*j*_ and times *t* _*j*_. The number of divisions in the clone is a counting process with intensity at most 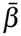 times the number of living cells, and each division gives a mutant offspring with probability at most *ν* by (H9). Hence the expected number of mutant offspring is at most 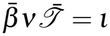 by (H8). A mutant *y* _*j*_ has dist(*y*_*j*_) ≥ *m* − 1, since otherwise *a* would be fewer than *m* mutations from a target, so 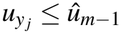. Therefore *u*_*a*_ ≤ *ιû*_*m*−1_, and taking the supremum over *a* gives the claim. For the upper bound on the expected number of established lineages, every entry type *r* has *u*_*r*_ = 0 or dist(*r*) ≥ *k* −1, so *u*_*r*_ ≤ *û*_*k*−1_ ≤ *ι*^*k*−1^. With 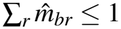 and a bound 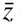 on the total bulk density at a site from (H6),

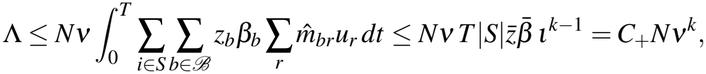

with 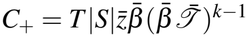.

*Proof of the lower bound and of (H8*^′^). Let *r* = *a*_0_ →*a*_1_ → · · · → *a*_*k*−1_ be a shortest path from an entry type *r* to a target type. By hypothesis there are constants *c*_1_, *β*_min_, *c*_2_, *s*_1_ *>* 0, none depending on *ν*, the site or the starting time *t* in the founding window, such that 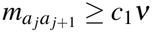 and 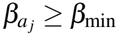 along the path, and a target cell born at any time up to (*k* − 1)*s*_1_ after *t* establishes with probability at least *c*_2_. When establishment means reaching target cells, the window ends at least (*k* − 1)*s*_1_ before the horizon. Also there are a bulk type *b* with 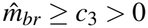, a site *i* and a set *J* of times in the founding window of positive measure on which *z*_*b*_*β*_*b*_ ≥ *c*_4_ *>* 0.

A cell of type *a* _*j*_ has a division as its first event, within time *s*_1_, with probability at least 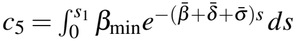 *ds*. At that division the offspring has type *a* _*j*+1_ with probability at least *c*_1_*ν*. By the branching property the offspring continues independently, so a founder of type *a*_0_ at a time in the window yields a target cell within time (*k* − 1)*s*_1_ with probability at least 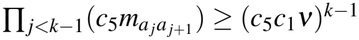, and that cell establishes with probability at least *c*_2_. Hence

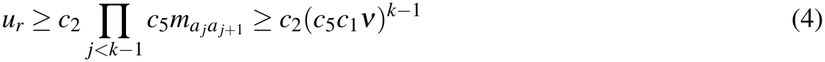

on the window. The same argument along any path *a*_0_ → · · · → *a*_*n*_ for which the constants exist, shortest or not, with *ns*_1_ in place of (*k* − 1)*s*_1_, gives 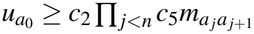. Keeping only the term for *b, r* and *i* in the formula for Λ and integrating over *J* gives Λ ≥ *Nν*|*J* |*c*_4_*c*_3_*c*_2_(*c*_5_*c*_1_*ν*)^*k*−1^ = *C*_−_*Nν*^*k*^.

For (H8^′^), fix the environment. The same-type clone at *ν >* 0 is then a thinning of the same-type clone at *ν* = 0, because at *ν* = 0 every division gives a same-type offspring, whereas at *ν >* 0 some offspring are mutants and leave the clone, so its expected total cell-time is no larger. The bulk limits for different *ν* differ by *O*(*ν*), since the mutation loss perturbs the drift by that much, and by (H2) and (H3) so do the environments. A finite value at *ν* = 0 with a strictly negative long-run growth rate therefore gives a bound uniform in *ν* for small *ν*. The expected number of living cells of the clone solves a linear mean equation with nonnegative off-diagonal entries, so its integral over time is finite when the long-run growth exponent of that equation after treatment is negative, and over the treatment period it is finite because the rates are bounded.

##### Proposition 48 (Unequal mutation probabilities)

*Let M be any row-stochastic matrix, with m*_*ay*_ *the probability that a division of a cell of type a gives an offspring of type y* ≠ *a. Let A be the set of target types and N the set of the other types, and assume (H7) and (H8) with the bound* 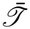 *for the same-type clone of every type in N, started at any site and time, and (H8*^′^*) in part (c), where the order is taken as ν* → 0. *Put* 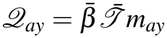 *for a* ∈ *N and y* ≠ *a, let Q be the matrix with these entries for a, y* ∈ *N and zero diagonal, and put* b_*a*_ = ∑_*y*∈*A*_ *Q*_*ay*_. *(a) If the spectral radius of Q is below 1, then for every a* ∈ *N the supremum of u*_*a*_ *over sites and times is at most* ∑_*n*≥0_(*Q*^*n*^b)_*a*_, *the sum over walks a* = *a*_0_, *a*_1_, …, *a*_*n*_ *in N followed by a step into A of the product of the entries Q along the walk. (b) Along every path a*_0_ → · · · → *a*_*n*_ *from an entry type to a target type for which the constants of the lower bound in Theorem 47 exist*, (4) *holds. (c) If m*_*ay*_ *is between two positive multiples of* 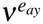 *with e*_*ay*_ *>* 0 *for the steps that occur, and the constants are as in (b), then* Λ *is of order Nν*_*e*_*ν*^*s*^ *as ν* → 0, *where s is the least value of* 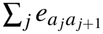 *over paths from an entry type to a target type*.

*Proof*. (a) Put *U*_*a*_ = sup *u*_*a*_ over sites and times, so that *U*_*y*_ ≤ 1 for *y* ∈ *A* . The union bound in the proof of the upper bound of Theorem 47 gives 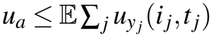 over the mutant offspring of the clone of a founder of type *a* ∈ *N*, and the expected number of those of type *y* is at most 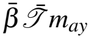. Hence *U*_*a*_ ≤ ∑_*y*≠*a*_ *Q*_*ay*_*U*_*y*_ ≤ b_*a*_ + ∑_*y* ∈ *N*_ *Q*_*ay*_*U*_*y*_. Iterating, *U* ≤ ∑_*n<K*_ *Q*^*n*^b + *Q*^*K*^*U* for every *K*, and *Q*^*K*^*U* → 0 because *U* ≤ 1 and the spectral radius is below 1. (b) is the argument that gives (4). (c) Every walk has total exponent at least *s*, the number of walks of a given length is bounded and the terms fall geometrically for small *ν*, so the sum in (a) is at most a constant times *ν*^*s*^. The path of least exponent sum gives a lower bound of the same order by (b). Putting both into the formula for Λ gives the order.

We solved the backward equation numerically for chains of two to four types on one to three sites, with and without movement, with shortcut and back mutations, with step exponents 1, 3*/*2 and 2, and with both definitions of establishment. The bound in (a) exceeded the computed supremum of *u*_*a*_ in all 150 cases, by a factor of at least 1.1 and usually about 3. The bound (4) held in all 138 cases and along each of 160 further paths. Between *ν* = 10^−5^ and 10^−6^ the slope of log *u*_*r*_ against log *ν* matched the least exponent sum *s* to within 0.003. The path bound is conservative, and more so for longer paths, because *c*_5_ counts only the divisions in the first stretch *s*_1_ of each clone’s life.

###### Remark 49.

A critical intermediate at *ν* = 0 makes 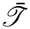 grow like 1*/ν*, so the first-moment bound is useless for that step. Computations give a gain that is a fractional power of *ν* (Observation 51), which the theorem does not cover, while an intermediate close to critical shows the exponent *k* only for *ν* much smaller than its distance from criticality. If establishment means being alive at the horizon, founders born near it count as established whatever their type, and the *ν*^*k*^ law is lost. When the steps have probabilities of different orders, Proposition 48 replaces *ν*^*k*^ by the sum over paths of the products of the per-mutation probabilities.

##### Numerical observation 50

Computations show that one critical intermediate gives exponent 1 in place of 2, and two critical intermediates give fractional exponents.

#### A.3.4 Founding time when treatment stops

In the baseline model the untreated background is set exactly critical for the sensitive type as a benchmark, so that escape reflects the traits and the schedule rather than growth of the untreated bulk.

Once sensitive cells have fallen well below the progression threshold, the time to progression is set by the regrowth rate of the resistant cells and hardly by how fast the sensitive cells regressed (Theorem 41).

##### Numerical observation 51

When the reference pulse, started from zero drug, stops into the untreated background, the exponent of *ν* in the weight *u* of a sensitive founder depends on when the founder arose. For cells present when treatment stops, or founded within about one dosing period of the stop, it is close to 1*/*2. Founders early in a six-period course show an exponent close to 1 over realistic *ν*, approaching 1*/*2 only as *ν* → 0. Heuristically, a critical type one mutation from a supercritical type escapes with probability of order 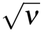 once treatment ends, but that route must first survive the remaining treatment, of length *T*_rem_, and its weight decays roughly like 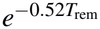 in the baseline model. Another route, of order *ν*, runs through direct mutation to the immune-evading type and keeps a bounded weight. The two cross at a value of *ν* that falls exponentially with *T*_rem_, so early founders show exponent 1 over realistic *ν*. The 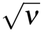 law for a critical type is itself only observed numerically.

###### Remark 52.

If the untreated intermediates are strictly subcritical, (H8^′^) holds and Theorem 47 applies with *k* mutations. Supercritical intermediates after treatment make escape from cells present at the stop large, not small in *ν*.

#### A.3.5 Sanctuary threshold

##### Theorem 53

(Sanctuary floor). *Assume that kill is nondecreasing and division nonincreasing in local concentration, that kill is nondecreasing in immune pressure and division nonincreasing in crowding, that every admissible concentration lies below a worst-case field, which under linear uptake follows from the plasma cap, that immune pressure and crowding have known upper bounds, that division is positive at every site and that survival is measured to a fixed horizon. Fix the most hostile admissible environment, the largest tissue concentration the dose cap allows at each site, the highest immune pressure and the strongest crowding. Let µ*_*S*_ *be the principal eigenvalue of the backward mean operator restricted to a set of sites S, the operator that acts on survival probabilities and whose transpose is the forward mean generator for population vectors, with cells that leave S removed. Let the restricted operator be irreducible, and let ω*_*S*_ *be its positive eigenvector, which is the left eigenvector of the forward generator, normalised to maximum 1. If µ*_*S*_ *>* 0, *every admissible schedule gives*

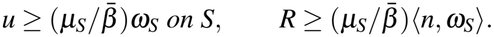

*For one type in a vascular unit with no flux at the midline, a net rate at least γ over a region of half-width l at the midline gives µ*_*S*_ ≥ *γ* − *D*(*π/*2*l*)^2^ *for l* ≤ *L, so a sanctuary is guaranteed once* 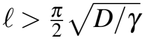, *where D is the cell diffusivity. With constant rates, survival over an infinite horizon is positive exactly when the principal eigenvalue µ*_1_ *of the whole unit is positive*.

*Proof for finitely many sites*. Index states by pairs of a type and a site, write *β*_∗_, *δ*_∗_ for the rates in the most hostile environment and *u*_∗_ for the survival vector they give, with *u*_∗_ = 1 at the horizon, and extend *ω*_*S*_ by zero outside *S*.

By the monotonicity assumptions every admissible schedule has *β* ≥ *β*_∗_ and *δ* ≤ *δ*_∗_ at all times and sites, and the same terminal value 1, so Corollary 25 gives *u* ≥ *u*_∗_. Its proof applies to states that are type and site pairs, with movement as extra nonnegative off-diagonal terms.

Put 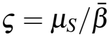. At a state where *ω*_*S*_ = 1 the eigenvalue equation reads *µ*_*S*_ = (*A*_∗,*S*_*ω*_*S*_)_*i*_, which is at most the *i*th row sum of *A*_∗,*S*_, and that row sum is at most 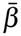 because *M* is row-stochastic, so *µ*_*S*_ 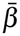 and *ς* ≤ 1, using that the off-diagonal entries are nonnegative and the other entries of *ω*_*S*_ are at most 1. Let *v* = *ςω*_*S*_. In reversed time *τ* the survival vector solves *∂*_*τ*_*u* = *G*_∗_(*u*) = *A*_∗_*u* − *β*_∗_ ∘ *u* ∘ *Mu*, where *A*_∗_ is the full backward mean operator. On *S*, since *v* vanishes outside *S*, the terms for cells leaving *S* appear as −*σ*_*i j*_*v*_*i*_, so (*A*_∗_*v*)_*i*_ = *ςµ*_*S*_*ω*_*S*_(*i*). Outside *S*, (*A*_∗_*v*)_*i*_ = ∑ _*j*∈*S*_(*A*_∗_)_*i j*_*v* _*j*_ ≥ 0 because the off-diagonal entries are nonnegative. Also 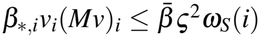, because *ω*_*S*_ ≤ 1 and *M* is row-stochastic. Hence 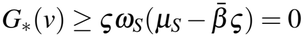 on *S* and *G*_∗_(*v*) ≥ 0 outside it, so the constant function *v* is a subsolution. Since *v* ≤ 1 = *u*_∗_(0), Theorem 23 in reversed time, with the coordinates of *u* in *G*_∗_ clipped to [0, 1] as in the proof of Corollary 25, gives *u*_∗_ ≥ *v*. Together with *u* ≥ *u*_∗_ this is the first inequality. Finally *w* = −log(1 − *u*) ≥ *u*, so *R* = ∑_*i*_ *n*_*i*_*w*_*i*_ ≥ *ς* ∑_*i*_ *n*_*i*_*ω*_*S*_(*i*). For constant rates and an infinite horizon the floor with *S* the whole unit gives positive survival when *µ*_1_ *>* 0. In the other direction the mean population grows like 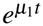, so for *µ*_1_ *<* 0 Markov’s inequality gives extinction with probability one, and at *µ*_1_ = 0 extinction is almost sure by the standard result for critical irreducible multitype Markov branching processes.

*Proof of the width bound*. For one type in a vascular unit, with half-width *l* ≤ *L*, the region is a set on which the operator is 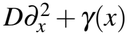 with *γ*(*x*) ≥ *γ*, with no flux at the midline and cells removed at the edge. This operator is self-adjoint, so its principal eigenvalue is the supremum of the Rayleigh quotient over functions that vanish at the edge. With the midline at *y* = 0 and the edge at *y* = *l*, the test function cos(*πy/*(2*l*)) gives *∫* |*ϕ* ^′^|^2^*/∫ ϕ* ^2^ = (*π/*2*l*)^2^, hence *µ*_*S*_ ≥ *γ* − *D*(*π/*2*l*)^2^, which is positive when 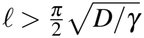.

*Sketch of proof*. In the continuum the floor uses the comparison principle for cooperative parabolic systems, with the zero extension of the positive eigenfunction as a weak subsolution, and the infinite-horizon threshold uses the Krein-Rutman theorem for the positive compact solution operator.

##### Remark 54.

The floor extends to survival forever when the post-treatment environment is no worse for the cells than the worst case. If *µ*_1_ ≤ 0 for constant rates, survival over an infinite horizon is zero everywhere in the unit. Higher motility raises the region width a sanctuary needs, and the width bound is sufficient, not necessary. Persistence criteria of eigenvalue type have been derived for deterministic growth–migration models on habitat networks [19], whereas the floor bounds the survival probability of a branching lineage.^17^

#### A.3.6 Dose needed to clear a sanctuary

##### Theorem 55

(Clearing dose) *Assume the hypotheses of Theorem 53, a quasi-steady drug profile in a vascular unit of half-width L with penetration length λ, and a single type whose net rate is continuous and strictly decreasing in concentration, with D*_drug_ *the drug diffusivity and* 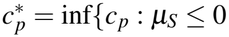 *for every set S in the unit under the worst-case environment*}. *Assume the drug-free net rate exceeds Dπ*^2^*/*(4*λ* ^2^). *Under linear uptake the plasma level* 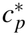 *that removes every sanctuary satisfies*

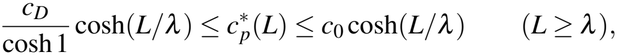

*where c*_0_ *is the concentration at which the net rate vanishes and c*_*D*_ *the concentration at which it equals Dπ*^2^*/*(4*λ* ^2^), *so the clearing dose grows like e*^*L/λ*^ . *Under saturable uptake* ϒ *that is nondecreasing, positive and bounded by* ϒ_max_, *the clearing dose is quadratic in depth*,

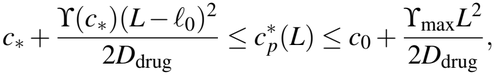

*with L > ℓ*_0_ ≥ *λ, ℓ*_0_ *a fixed region half-width and c*_*_ *the concentration at which the net rate equals Dπ*^2^*/*(4*ℓ*_0_^2^).

*Proof*. Only the eigenvalue bounds of Theorem 53 are used. For a set *S, μ*_*S*_ is at most the largest net rate on *S*, because the diffusion term lowers the Rayleigh quotient, so no sanctuary exists where the net rate is nonpositive everywhere. Under linear uptake the quasi-steady profile is *c*(*x*) = *c*_*p*_ cosh((*L* − *x*)/*λ*)/cosh(*L*/*λ*). If *c*_*p*_ ≥ *c*_0_ cosh(*L*/*λ*), then *c* ≥ *c*_0_ everywhere and the net rate is nonpositive at every site. If *c*_*p*_ < *c*_*D*_ cosh(*L*/*λ*)/cosh 1, then *c* < *c*_*D*_ in the region of half-width *λ* at the midline, the net rate there exceeds *Dπ*^2^/(4*λ*^2^), and the width bound of Theorem 53 gives *μ*_*S*_ > 0. Under saturable uptake the profile solves *D*_drug_*c*^″^ = ϒ(*c*) with *c*(0) = *c*_*p*_ and *c*^′^(*L*) = 0. Since ϒ ≥ 0, *c*^″^ ≥ 0 and so *c*^′^ ≤ 0, and the profile falls with depth. From ϒ ≤ ϒ_max_ we get *c*^′^(*x*) ≥ −ϒ_max_(*L* − *x*)/*D*_drug_, hence *c*(*L*) ≥ *c*_*p*_ − ϒ_max_*L*^2^/(2*D*_drug_). If *c*_*p*_ ≥ *c*_0_ + ϒ_max_*L*^2^/(2*D*_drug_), the net rate is nonpositive everywhere, which is the upper bound. For the lower bound, suppose *c*(*L* − *ℓ*_0_) ≥ *c*_*_. Then *c* ≥ *c*_*_ on [0, *L* − *ℓ*_0_], so *c*^″^ ≥ ϒ(*c*_*_)/*D*_drug_ there, *c*^′^(*x*) ≤ −ϒ(*c*_*_)(*L* − *ℓ*_0_ − *x*)/*D*_drug_ for *x* ≤ *L* − *ℓ*_0_, and integrating gives *c*_*p*_ ≥ *c*(*L* − *ℓ*_0_) + ϒ(*c*_*_)(*L* − *ℓ*_0_)^2^/(2*D*_drug_) ≥ *c*_*_ + ϒ(*c*_*_)(*L* − *ℓ*_0_)^2^/(2*D*_drug_). Below that value *c* < *c*_*_ in the region of half-width *ℓ*_0_ at the midline, the net rate there exceeds 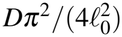, and the width bound gives a sanctuary. The constants of the linear-uptake bounds are not sharp.constants of the linear-uptake bounds are not sharp.

##### Remark 56.

Under linear uptake a dose cap set by normal tissue leaves sanctuaries in every unit deeper than a threshold that grows only logarithmically with the cap, whereas under saturable uptake extra dose reaches depth far more efficiently. A decay of doxorubicin to half its perivascular level at 40 to 50 *µ*m [32], read as *e*^−*x/λ*^, gives *λ* of 58 to 72 *µ*m.

#### A.3.7 Penetration as a convolution

##### Theorem 57

(Penetration). *(a) Take linear uptake at rate k*_u_ ≥ 0, *constant in time, in a unit whose vessel boundary is held at a bounded, measurable, periodic plasma concentration c*_*p*_(*t*), *and assume the response to a unit step in the boundary concentration converges to the steady profile as time grows. The periodic tissue concentration at depth x is*

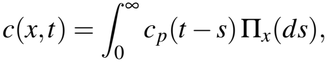

*where* Π_*x*_ *is a nonnegative measure of total mass h*(*x*) = cosh((*L* − *x*)*/λ* )*/* cosh(*L/λ* ). *At equal plasma mean every schedule therefore gives the same mean exposure* 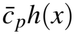 *at every depth, each Fourier mode of the plasma profile is transmitted with amplitude at most h*(*x*), *and c*(*x*, ·)*/h*(*x*) *over a period is dominated by c*_*p*_ *in convex order. (b) Take the equation* 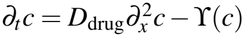 *with c*(0,*t*) = *c*_*p*_(*t*) *and ∂*_*x*_*c*(*L,t*) = 0, *concave uptake* ϒ *with* ϒ(0) = 0 *and* ϒ^′^ *>* 0, *λ defined from* ϒ^′^(0), ϒ^′^(*c*) → 0 *as c* → ∞, *and a continuous periodic plasma profile. Then the periodic solution exists, is unique and attracts every solution. Tissue exposure is a convex functional of the plasma profile, a pulsed profile gives mean exposure at least as large as the constant profile of equal plasma mean at every depth, and the quasi-steady map from plasma to tissue level is convex with slope rising from h*(*x*) *to 1. (c) The comparison between pulsed and constant delivery in (b) holds for every bounded measurable periodic plasma profile, including square pulses, where the tissue concentration is the limit of the solutions for continuous profiles that approach the profile in L*^1^. *(d) If* ϒ *is instead convex with* ϒ^′^(0) *>* 0, *tissue exposure is a concave functional of the plasma profile and a pulsed profile gives mean exposure at most that of the constant profile of equal plasma mean at every depth*.

*Proof of (a)*. Let *g*_*x*_(*t*) be the tissue concentration at depth *x* and time *t* after a unit step in the boundary concentration at time 0, from empty tissue. At time *s* the solution started at time 0 and the solution started from zero at time *s* have the same boundary value, and the first starts from a nonnegative profile, so *g*_*x*_(*t* + *s*) ≥ *g*_*x*_(*t*) by the parabolic maximum principle. Hence *g*_*x*_ is nondecreasing and bounded, and by assumption it rises from 0 to *h*(*x*), with *h* ≡ 1 when *k*_u_ = 0. For *x >* 0 it is continuously differentiable for *t >* 0 by interior regularity, so 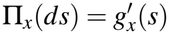 *ds* is a nonnegative measure of total mass *h*(*x*). At the vessel the concentration is *c*_*p*_ and Π_0_ is the unit mass at 0.

For a boundary function *p* of class *C*^1^, the superposition 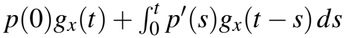 solves the equation from empty tissue, because each *g*_*x*_(· − *s*) does, and its boundary value is *p*(*t*). Integration by parts turns it into *∫*_[0,*t*]_ *p*(*t* − *s*) Π_*x*_(*ds*). Both sides depend continuously on *p* in the maximum norm, the left by the maximum principle and the right because Π_*x*_ has finite mass, so the formula holds for continuous *p*. For bounded measurable *p* the concentration is defined by the formula. Now let *p* = *c*_*p*_ extended periodically to all times and start from empty tissue at time −*nT*_*d*_. The concentration at time *t* is 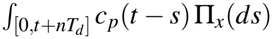 . The difference *w* of two solutions with the same boundary data vanishes at the vessel, has no flux at the midline and satisfies 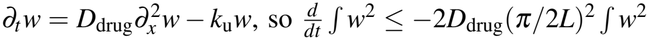 and it decays exponentially. The solutions started at −*nT*_*d*_ therefore converge to the unique periodic solution, and by dominated convergence that solution is 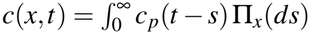.

Integrating over a period and using Fubini’s theorem, the mean exposure is

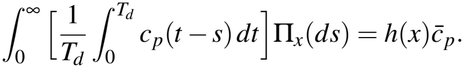

A Fourier mode *e*^*iωt*^ of the plasma profile is multiplied by 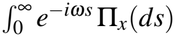, which has modulus at most *∫*Π_*x*_ (*ds*) = *h*(*x*). The measure *Q*_*x*_ = Π_*x*_*/h*(*x*) is a probability measure and *c*(*x,t*)*/h*(*x*) = *∫c*_*p*_ (*t* − *s*) *Q*_*x*_ (*ds*), so for every convex *ϕ* Jensen’s inequality gives *ϕ*(*c*(*x,t*)*/h*(*x*)) ≤ *∫ ϕ*(*c*_*p*_(*t* − *s*)) *Q*_*x*_(*ds*). Averaging over a period and using periodicity gives

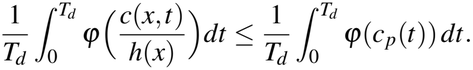

The two profiles have the same mean 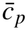, which is the convex-order statement. □

*Proof of (b)*. The difference *w* of two solutions with the same boundary data satisfies 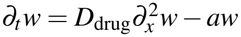 with *a* = ϒ^′^(*ξ* ) at an intermediate value *ξ*, and *a* is bounded below by a positive constant on the bounded range of the solutions, so *w* decays exponentially. A contraction argument for the map over one period then gives the periodic solution, which is unique and attracts every solution. Let *c*_1_, *c*_2_ be the periodic solutions for plasma profiles *p*_1_, *p*_2_ and *v* = *θc*_1_ + (1 − *θ* )*c*_2_. Concavity of ϒ gives 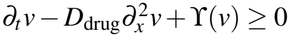, so *v* is a supersolution with the boundary data of *θ p*_1_ + (1 − *θ* )*p*_2_. The solution from the initial value *v*(0) with those boundary data lies below *v* by comparison and approaches the periodic solution for that profile, so the periodic solution *c*_*θ*_ satisfies *c*_*θ*_ ≤ *θc*_1_ + (1 − *θ* )*c*_2_. The map from plasma profile to tissue concentration is therefore convex. Apply this to the shifts *p*_*s*_(*t*) = *p*(*t* + *s*), whose average over a period is the constant 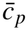. By uniqueness the periodic solution for *p*_*s*_ is *c*(*x,t* + *s*), and convexity extends from finite averages to the average over *s* because the map is Lipschitz in the maximum norm. Hence 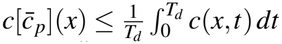, which is the stated inequality at every depth. For the quasi-steady map *C*(*x*; *p*) solving *D*_drug_*C*^′′^ = ϒ(*C*) with *C*(0) = *p* and *C*^′^(*L*) = 0, differentiating in *p* gives 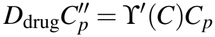 with *C*_*p*_(0) = 1, so *C*_*p*_ ≥ 0, 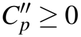 and, with 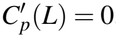, *C*_*p*_ decreases in *x* and is at most 1. A second derivative gives 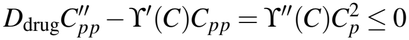 with *C*_*pp*_(0) = 0 and 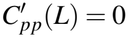, and the maximum principle gives *C*_*pp*_ ≥ 0, so the map is convex in *p*. At *p* = 0 the slope is *h*(*x*). Finally, comparison with the linear problem gives *C*(*x*; *p*) ≥ *ph*(*x*) ≥ *p/* cosh(*L/λ* ), so ϒ^′^(*C*) → 0 uniformly in *x* as *p* → ∞, hence 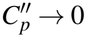 uniformly and, since 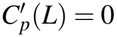, *C*_*p*_ → 1 uniformly.

*Proof of (c)*. Let *p*_1_, *p*_2_ be continuous and periodic, and *c*_*i*_ the periodic solutions. The difference *w* = *c*_1_ −*c*_2_ solves 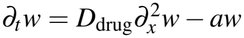 with *a* ≥ 0, *w*(0,*t*) = *δ p* = *p*_1_ − *p*_2_ and *∂*_*x*_*w*(*L,t*) = 0. Let 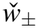 solve the heat equation with the same boundary conditions, boundary value (*δ p*)^±^ and initial value *w*(·, 0)^±^, and put 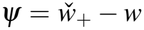. Then 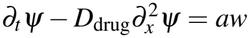, with *ψ*(0,*t*) = (*δ p*)^−^ ≥ 0, *∂*_*x*_*ψ*(*L,t*) = 0 and *ψ*(·, 0) ≥ 0. On {*ψ <* 0} we have 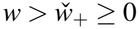, so *aw* ≥ 0 there, and with 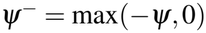, which vanishes at *x* = 0,

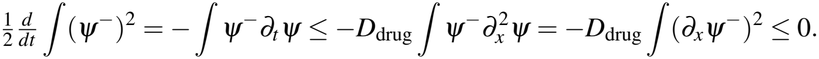

Hence 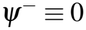 and 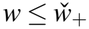. By symmetry 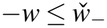 so 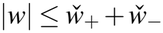, which is the heat solution with boundary value |*δ p*|. Start both periodic solutions from empty tissue at time −*nT*_*d*_ and let *n* → ∞. The heat solution converges to the periodic solution for the boundary value |*δ p*| . Averaging the heat equation over a period shows that the period mean *m*(*x*) of this solution satisfies *m*^′′^ = 0, *m*(0) equal to the period mean of |*δ p*| and *m*^′^(*L*) = 0, so *m* is constant and equal to that mean. Therefore

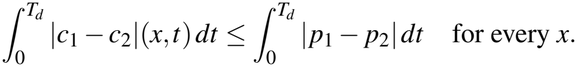

Now let *p* be bounded and measurable, and take continuous periodic *p*_*n*_ with 0 ≤ *p*_*n*_ ≤ sup *p* and *p*_*n*_ → *p* in *L*^1^(0, *T*_*d*_). By the inequality the periodic solutions for *p*_*n*_ form a Cauchy sequence in *L*^1^(0, *T*_*d*_) at every depth, uniformly in *x*. The limit does not depend on the sequence and defines the tissue concentration for *p*. It is also the weak solution, because ϒ(*c*_*n*_) → ϒ(*c*) in *L*^1^ and the weak form involves the boundary value only through *∫p∂*_*x*_*ϕ*(0, ·). The mean inequality of (b) holds for each *p*_*n*_, the steady profile 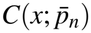 converges to 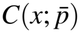 because the steady map is Lipschitz with constant 1 in the maximum norm, and the period means of *c*_*n*_(*x*, ·) converge to that of *c*(*x*, ·), so the inequality holds for *p*. □

*Proof of (d)*. Under convex uptake ϒ^′^ ≥ ϒ^′^(0) *>* 0, so the existence, uniqueness and attraction argument of (b) applies unchanged. For *v* = *θc*_1_ + (1 − *θ* )*c*_2_ convexity gives 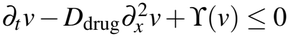, so *v* is a subsolution, the periodic solution for *θ p*_1_ + (1 − *θ* )*p*_2_ lies above it, and the map from plasma profile to tissue concentration is concave. Averaging over the shifts *p*_*s*_ as in (b) reverses the inequality between the period mean of *c*(*x*, ·) and the constant-delivery profile 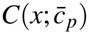, and the extension to measurable profiles in (c) carries over.

Finite-difference solutions with implicit Euler steps and Newton iteration agree with these statements. With saturable uptake 2*c/*(0.5 + *c*), square pulses of height 1 to 8 and duty 0.1 to 0.5 give, in each case computed, a pulsed mean above the constant-delivery mean at every interior node on three grids, and convex uptake 0.5*c* + 0.4*c*^2^ gives the reverse. The gap converges at first order in the step, changing by 0.14% between the two finest grids for height 8 and duty 0.25. The smallest gap over depth falls in proportion to the grid spacing because it sits at the node nearest the vessel, where the gap vanishes.

##### Proposition 58

(Fast relaxation). *Take linear uptake, multiply D*_drug_ *and k*_u_ *by a factor ϑ >* 1, *which leaves h unchanged and speeds up relaxation by ϑ, and let c*_*ϑ*_ *be the concentration from empty tissue under a bounded measurable plasma profile p on* [0, *T* ]. *Then* 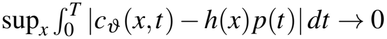 *as ϑ* → ∞. *For a rare lineage that stays at depth x, with division, death and mutation rates that are Lipschitz in the local concentration, the probability of establishing before T under c*_*ϑ*_ *differs from that under the plasma profile h*(*x*)*p by at most* 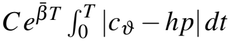.

*Proof*. Let *g*_*x*_ be the unit step response for *ϑ* = 1. The equation for *ϑ* is a rescaling of time, so its step response is *g*_*x*_(*ϑt*), and by the proof of part (a), with *p* = 0 for *t <* 0, 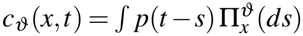 where 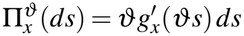 has mass *h*(*x*). Hence

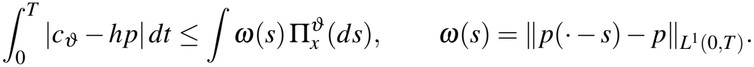

The function *ω* is at most 2*T* sup *p* and tends to 0 as *s* → 0. Given *ε >* 0 choose *s*_0_ with *ω* ≤ *ε* on [0, *s*_0_]. The bound is at most 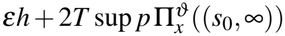, and 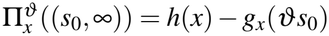. For each *t >* 0 the function *g*_·_(*t*) is continuous in *x* and increases with *t* to the continuous limit *h*, so by Dini’s theorem the convergence is uniform in *x* and the last term vanishes as *ϑ* → ∞. For the lineage, run it under the two concentration profiles from the same clocks and marks, as in the proof of Theorem 43. The two copies differ only if a mark falls between the rate profiles, which at time *s* has probability at most *C* |*c*_*ϑ*_ − *hp*| (*s*) per living cell, and the expected number of living cells is at most 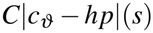. Integrating over *s* gives the bound. □

Under linear uptake, then, a lineage at depth *x* meets the plasma schedule scaled by *h*(*x*) once tissue relaxes quickly against the dosing interval, so ranking schedules at that depth is the well-mixed ranking at amplitude *h*(*x*) whenever the well-mixed gap exceeds the bound. With saturable uptake the scaling by *h*(*x*) is replaced by the steady profile *C*(*x*; *p*). In computations with ϒ = 2*c/*(0.5 + *c*) and a sinusoidal plasma profile of period 8, 32 and 128, the largest distance between *c* and *C*(*x*; *p*(*t*)) was 0.77, 0.24 and 0.06, whereas the distance to *h*(*x*)*p*(*t*) stayed between 1.5 and 1.8.

#### Numerical observation 59

Higher mean exposure at depth does not imply higher mean kill there. With saturable uptake and kill saturating in concentration, computations show that pulsing lowered mean kill at the midline in one case and raised it in others, the sign following the balance between the convexity of penetration and the concavity of kill.

### A.4 Immune compartment, pharmacokinetics and toxicity

#### A.4.1 Immune equations

Immune and toxicity equations are written in days and coupled to the tumour model through the time map Θ. The immune state is driven by the bulk and by treatment, and rare clones do not feed back on it. Its inputs are the cytotoxic exposure *c*_*k*_(*t*), the lymphotoxic exposure *c*_*L*_ = *ξ*_L_*c*_*k*_, checkpoint receptor occupancy Φ(*t*) ∈ [0, 1) and antigen load Ω(*t*), held at Ω = 1 in all computations here. The states are progenitor T cells *P*, which self-renew, feed the effector lineage and expand under PD-1 blockade, functional effectors *E*, reversibly dysfunctional cells *X*, terminally exhausted cells *Z*, a suppressor pool *Y* of regulatory T cells and myeloid suppressor cells, and a priming signal *H* from drug-killed cells. With stimulation Σ = Ω*/*(*K*_Ω_ + Ω) + *H*, depletion 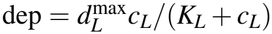, suppressor depletion *h*_*Y*_ = *c*_*L*_*/*(*K*_*Yc*_ + *c*_*L*_) and conversion rate conv = *k*_cv_(1 + *c*_Φ_Φ)Σ,

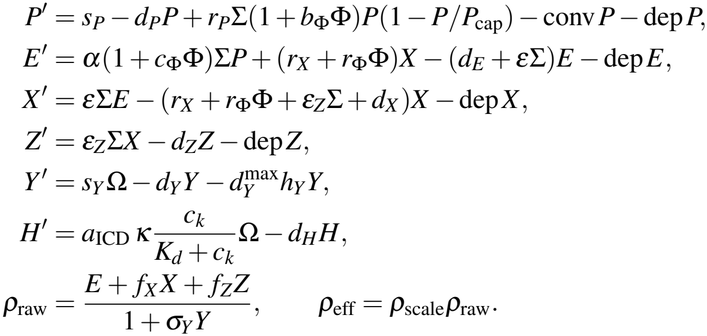

The immune states only partly match published subsets of exhausted CD8 T cells. Progenitors *P* correspond to the TCF1-positive, Ly108-positive subsets, which expanded most under PD-L1 blockade in mice, and the terminal pool *Z* to the Ly108-negative, CD69-positive subset, which divided little and expanded least [5]. Terminal cells still killed targets in vitro, and neither Ly108-negative subset gave rise to Ly108-positive cells [5]. The state *X* has no distinct counterpart and stands for dysfunction that can in principle reverse. In mice, PD-1 blockade reengaged effector programs in exhausted cells without changing their epigenetic profile, and the cells became exhausted again [29]. The weights *f*_*X*_ and *f*_*Z*_ are assumed, and *f*_*Z*_ is the larger because terminal cells retained killing.

Progenitors are removed by conversion at the calibrated rate conv, and each converting progenitor yields about six effectors through divisions during differentiation, so the two terms carry the different constants *k*_cv_ and *α*. The constant *ρ*_scale_ makes *ρ*_eff_ = 0.5 at the untreated equilibrium (about 8.2 at the constants of Table 4), and *ρ*_eff_ replaces *ρ* in the immune kill term of Appendix A.1. Effector death, blockade-driven progenitor expansion and conversion are taken from published measurements, mostly in mice, and the remaining constants are scenario values (Table 4). Exhaustion enters through *ρ*_eff_, so the same number of tumour-specific T cells kills less when exhausted.

**Table 4.**
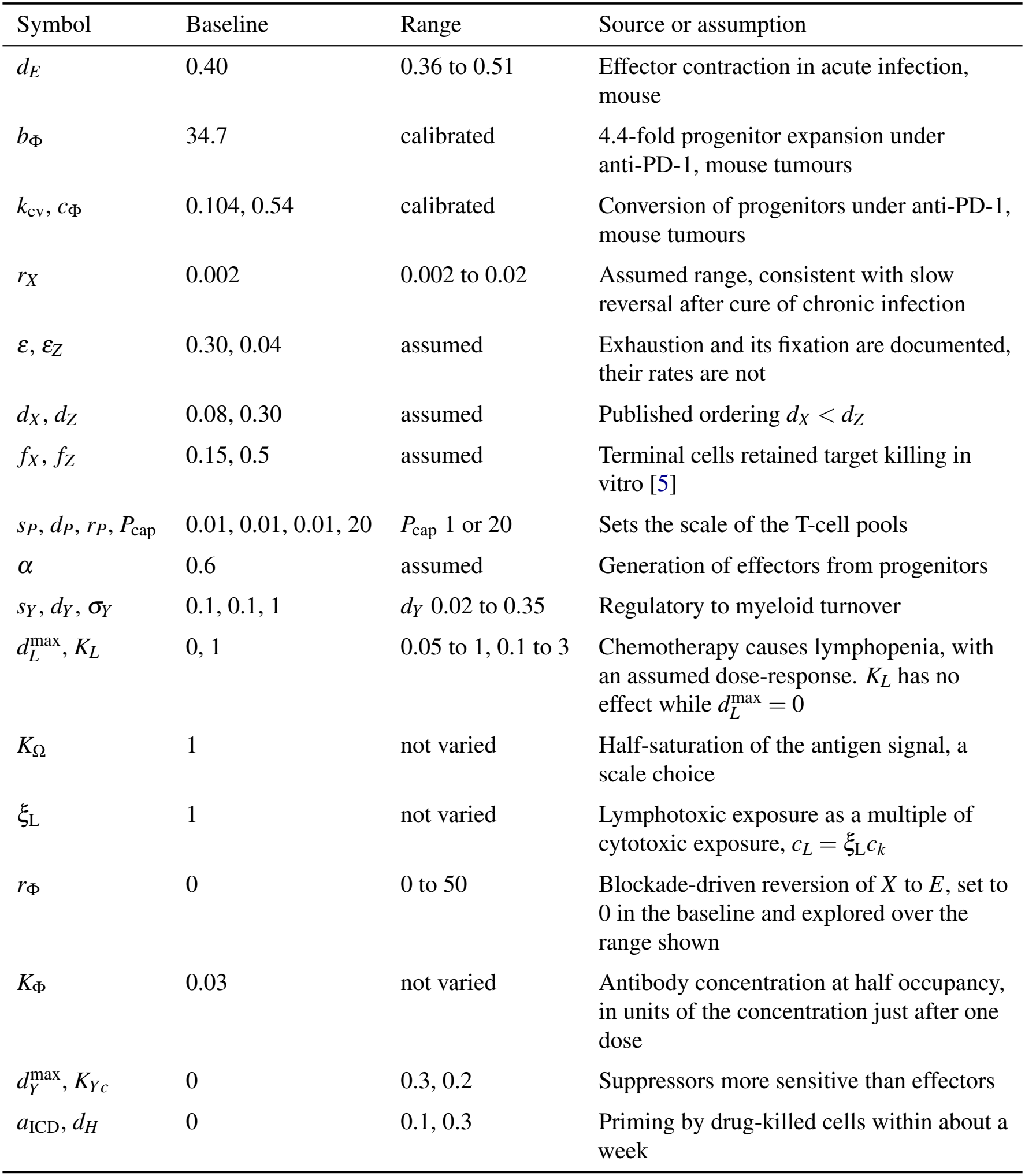
Immune parameters, per day. Ranges give the values explored. Where a row gives one baseline for two symbols, the first is zero and switches the mechanism off, so the second has no effect.

| Symbol | Baseline | Range | Source or assumption |
|---|---|---|---|
| *d<sub>E</sub>* | 0.40 | 0.36 to 0.51 | Effector contraction in acute infection, mouse |
| *b*<sub>Φ</sub> | 34.7 | calibrated | 4.4-fold progenitor expansion under anti-PD-1, mouse tumours |
| *k*<sub>cv</sub>, *c*<sub>Φ</sub> | 0.104, 0.54 | calibrated | Conversion of progenitors under anti-PD-1, mouse tumours |
| *r<sub>X</sub>* | 0.002 | 0.002 to 0.02 | Assumed range, consistent with slow reversal after cure of chronic infection |
| *ε*, *ε<sub>Z</sub>* | 0.30, 0.04 | assumed | Exhaustion and its fixation are documented, their rates are not |
| *d<sub>X</sub>*, *d<sub>Z</sub>* | 0.08, 0.30 | assumed | Published ordering *d<sub>X</sub>* < *d<sub>Z</sub>* |
| *f<sub>X</sub>*, *f<sub>Z</sub>* | 0.15, 0.5 | assumed | Terminal cells retained target killing in vitro [5] |
| *s<sub>P</sub>*, *d<sub>P</sub>*, *r<sub>P</sub>*, *P*<sub>cap</sub> | 0.01, 0.01, 0.01, 20 | *P*<sub>cap</sub> 1 or 20 | Sets the scale of the T-cell pools |
| *α* | 0.6 | assumed | Generation of effectors from progenitors |
| *s<sub>Y</sub>*, *d<sub>Y</sub>*, *σ<sub>Y</sub>* | 0.1, 0.1, 1 | *d<sub>Y</sub>* 0.02 to 0.35 | Regulatory to myeloid turnover |
| *d<sub>L</sub>*<sup>max</sup>, *K<sub>L</sub>* | 0, 1 | 0.05 to 1, 0.1 to 3 | Chemotherapy causes lymphopenia, with an assumed dose-response. *K<sub>L</sub>* has no effect while *d<sub>L</sub>*<sup>max</sup> = 0 |
| *K*<sub>Ω</sub> | 1 | not varied | Half-saturation of the antigen signal, a scale choice |
| *ξ*<sub>L</sub> | 1 | not varied | Lymphotoxic exposure as a multiple of cytotoxic exposure, *c<sub>L</sub>* = *ξ*<sub>L</sub>*c<sub>k</sub>* |
| *r*<sub>Φ</sub> | 0 | 0 to 50 | Blockade-driven reversion of *X* to *E*, set to 0 in the baseline and explored over the range shown |
| *K*<sub>Φ</sub> | 0.03 | not varied | Antibody concentration at half occupancy, in units of the concentration just after one dose |
| *d<sub>Y</sub>*<sup>max</sup>, *K<sub>Yc</sub>* | 0 | 0.3, 0.2 | Suppressors more sensitive than effectors |
| *a*<sub>ICD</sub>, *d<sub>H</sub>* | 0 | 0.1, 0.3 | Priming by drug-killed cells within about a week |

#### A.4.2 Time maps

Table 5 lists the derived quantities at the two values of Θ used for recovery-dependent results.

**Table 5.**
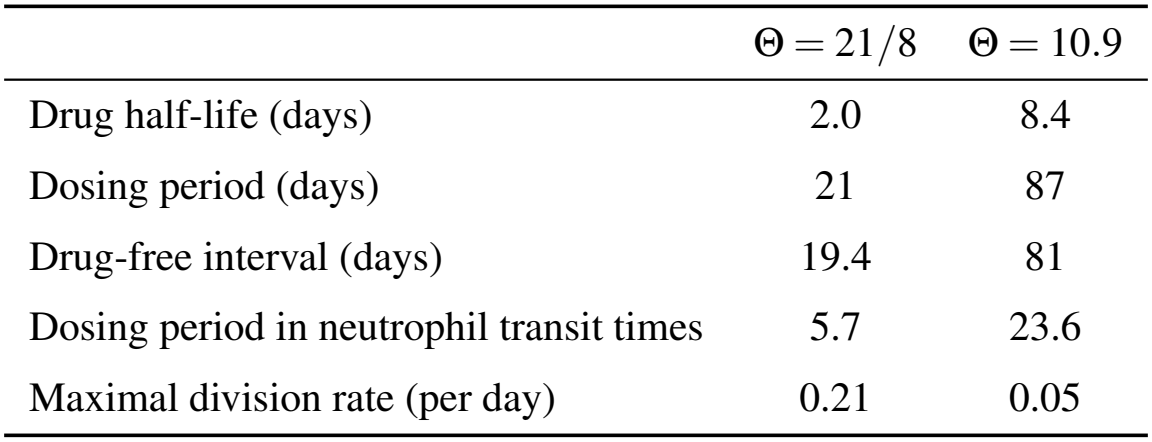
Quantities implied by the two values of Θ, the number of days per model unit. The neutrophil transit time is 88.7 hours, or 3.70 days.

|  | Θ = 21/8 | Θ = 10.9 |
|---|---|---|
| Drug half-life (days) | 2.0 | 8.4 |
| Dosing period (days) | 21 | 87 |
| Drug-free interval (days) | 19.4 | 81 |
| Dosing period in neutrophil transit times | 5.7 | 23.6 |
| Maximal division rate (per day) | 0.21 | 0.05 |

**Table 6.** Immune recovery after one reference pulse with lymphodepletion 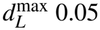 to 1 per day and *K*_*L*_ 0.3 to 3.

| Quantity | Θ = 21/8 (cycle 21 days) | Θ = 10.9 (cycle 87 days) |
|---|---|---|
| Return of *ρ*<sub>eff</sub> to 90%, from pulse start | 24 to 60 days | 52 to 125 days |
| Period | 21 days | 87.2 days |
| Drug-free interval | 19.4 days | 80.7 days |
| Settings not recovered before the next dose | all with a dip above 10% | 8 of 12 |
| Recovery of dysfunctional T cells, 1/*r<sub>X</sub>* (assumed) | 50 to 500 days, longer than the interval | 50 to 500 days, longer than the interval unless *r<sub>X</sub>* exceeds about 0.012 per day |

**Table 7.** Recovery after one reference pulse with Θ = 10.9. Recovery is counted from the start of the pulse, which lasts 6.5 days of the 87.2-day period. Minimum immune pressure is relative to the baseline value 0.5, and *K*_*L*_ is in units of the cytostatic half-effect, so a large *K*_*L*_ means depletion close to linear in concentration.

| *d*<sub>*L*</sub><sup>max</sup> (per day) | *K*<sub>*L*</sub> | Minimum pressure | Day of minimum | Recovery to 90% (days) | Before next dose |
|---|---|---|---|---|---|
| 0.05 | 0.3 | 0.56 | 27.2 | 83.8 | yes |
| 0.05 | 1 | 0.66 | 23.4 | 68.3 | yes |
| 0.05 | 3 | 0.78 | 21.1 | 52.0 | yes |
| 0.2 | 0.3 | 0.18 | 20.4 | 104.2 | no |
| 0.2 | 1 | 0.25 | 18.9 | 89.6 | no |
| 0.2 | 3 | 0.41 | 18.7 | 76.0 | yes |
| 0.5 | 0.3 | 0.054 | 14.0 | 116.1 | no |
| 0.5 | 1 | 0.080 | 14.1 | 101.5 | no |
| 0.5 | 3 | 0.16 | 15.2 | 88.2 | no |
| 1.0 | 0.3 | 0.018 | 9.8 | 124.7 | no |
| 1.0 | 1 | 0.026 | 10.4 | 110.1 | no |
| 1.0 | 3 | 0.056 | 12.0 | 96.8 | no |

**Table 8.** Antibody start date. Survival of a rare drug-resistant, immune-visible lineage present at the start of eight three-weekly chemotherapy cycles, relative to concurrent start, over 16 regimes (Θ 21/8 or 10.9, 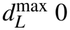 or 0.2, *a*_ICD_ 0 or 0.1, *P*_cap_ 1 or 20). Antibody half-life 16 days, immune state started at untreated equilibrium 42 days before chemotherapy.

| Antibody start | Ratio range | Direction |
|---|---|---|
| 21 days before chemotherapy | 0.41 to 0.90 | earlier is better |
| with *P*<sub>cap</sub> = 20 | 0.41 to 0.83 |  |
| with *P*<sub>cap</sub> = 1 | 0.61 to 0.90 |  |
| 42 days before chemotherapy | 0.35 to 0.90 | diminishing returns |
| 42 days after chemotherapy start | 2.1 to 6.2 | delay is worse |
| 105 days after, relative to 42 days after | 1.06 to 2.25 | later is worse |
| Chemotherapy alone | 2.6 to 31 |  |

#### A.4.3 Pharmacokinetics and toxicity

The reference drug follows one-compartment kinetics with *K*_el_ = 0.9 per model unit (half-lives in Table 5). A doxorubicin-like single dose for the bone-marrow model uses two-compartment kinetics with a distribution half-life of about 5 minutes, a terminal half-life of 20 or 48 hours and a terminal fraction of the exposure of 0.2, 0.5 or 0.8. An anti-PD-1 antibody has a serum half-life of about 16 days, and occupancy Φ = *C*_ab_*/*(*C*_ab_ + *K*_Φ_) with *K*_Φ_ small enough that occupancy stays above 0.7 for about two months after one dose. On a two- to three-weekly schedule Φ is therefore nearly constant.

Neutropenia follows the transit-compartment model of Friberg and colleagues [16],

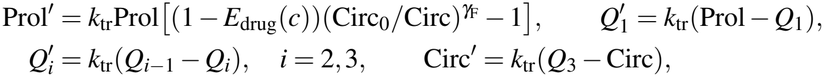

with *k*_tr_ = 4*/*MTT and three transit compartments. The neutrophil mean transit time MTT is 88.7 hours with feedback exponent *γ*_F_ = 0.161, values attributed to Friberg and colleagues for docetaxel [33], and a leukocyte value of 125 hours with *γ*_F_ = 0.17 is used only for comparison. Here Circ_0_ is the baseline count, which cancels from the equations once counts are measured in units of it. The drug effect is linear, *E*_drug_ = *k*_lin_ *c*, or saturating, *E*_drug_ = *E*_max_*c/*(*EC*_50_ + *c*) with half-effect concentration *EC*_50_, with the slope *k*_lin_ or *E*_max_ set so that the reference pulse gives a nadir of 0.2 of baseline. No measurement fixes the strength of the effect, so it is tied to the reference pulse, and a nadir of 0.2 makes that pulse a severe regimen against which milder limits can be compared. Here the nadir is the minimum of circulating neutrophils over the periodic orbit. Toxicity-constrained schedules respect a dose cap of twice the peak of the reference pulse and a lower bound on this nadir. They use the one-compartment reference drug, whose concentration scale is fixed by Table 3, whereas the two-compartment kinetics enter only the single-dose and six-cycle checks, where the effect slope is set by the stated nadir. The half-saturation concentration of the saturating effect is a free parameter, and Fig. 8 shows how the ranking of constant infusion and two boluses depends on it.

#### A.4.4 Properties of the immune layer

##### Proposition 60

(Baseline limit). *If depletion, suppressor depletion and priming are switched off*, Φ ≡ 0, Ω ≡ 1, *and the immune state starts at its equilibrium, then ρ*_eff_ ≡ 0.5 *and the rates equal those of the baseline model*.

*Proof*. Under these conditions the right side does not depend on time and vanishes at the equilibrium, so the constant function solves the initial value problem, and by uniqueness of solutions of a locally Lipschitz system it is the solution. Then *ρ*_eff_ = *ρ*_scale_*ρ*_raw_ = 0.5, and substitution gives the baseline rates. □

##### Proposition 61

(Positivity, bounds and equilibrium). *For measurable bounded inputs and an absolutely continuous solution on* 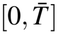 *from a nonnegative initial state, every immune population stays nonnegative and bounded, so* 0 ≤*ρ*_eff_ ≤*ρ*_max_, *where ρ*_max_ *depends on the parameters, on a bound on the inputs, on the horizon and on a bound on the initial state. Solutions exist on every finite interval. For constant inputs with* Ω *>* 0, *s*_*P*_ *>* 0, *P*_cap_ *<* ∞, *r*_*P*_ *>* 0, *d*_*E*_, *d*_*X*_, *d*_*Z*_ *>* 0, *d*_*H*_ *>* 0 *and* 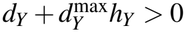 *there is exactly one equilibrium in the nonnegative orthant*.

*Proof*. The equations for *H* and *Y* are scalar and linear with explicit nonnegative solutions. The (*P, E, X, Z*) subsystem has nonnegative off-diagonal partial derivatives. Its right side is polynomial and so only locally Lipschitz, but clipping each coordinate to [ −*C, C* ] with *C* above the supremum of the solution gives a globally Lipschitz cooperative field that agrees with it on the solution. The subsolution form of Theorem 23 with *v* ≡ 0 then gives positivity. Bounds follow by comparison with the decoupled equations for *P* and for *S* = *E* + *X* + *Z*, whose transfers cancel, and *ρ*_eff_ ≤ *ρ*_scale_*S* because *f*_*X*_, *f*_*Z*_ ≤ 1, so the bounds depend on *P*(0), *S*(0), *H*(0) and *Y* (0). A large initial effector pool with *Y* (0) = 0 gives an arbitrarily large initial pressure, so no bound can be uniform in the initial state. At an equilibrium *H*^∗^ and *Y* ^∗^ are fixed by their scalar equations, which needs *d*_*H*_ *>* 0 and 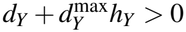, and so is the stimulation Σ^∗^. If *a*_ICD_ = 0 and *d*_*H*_ = 0, then *H* is constant and the equilibrium is unique only on each level set of *H*, in particular on *H* = 0, which a run from the untreated equilibrium never leaves. Then *P*^*^ is the unique positive root of a concave quadratic with positive value at zero. With *r* = *r*_*X*_ + *r*_Φ_Φ and depletion rate dep, the pair (*E*^*^, *X* ^*^) solves a 2×2 linear system whose matrix has positive diagonal and nonpositive off-diagonal entries, and whose determinant is (*d*_*E*_ + dep)(*r* + *ε*_*Z*_Σ^*^ + *d*_*X*_ + dep) + *ε*Σ^*^(*ε*_*Z*_Σ^*^ + *d*_*X*_ + dep) *>* 0, so the matrix is a nonsingular M-matrix with nonnegative inverse and the solution is nonnegative, and *Z*^*^ follows from *d*_*Z*_ + dep *>* 0. Global existence on every finite interval follows from the a priori bounds by the Carathéodory continuation theorem, since the right side is measurable in time, continuous in the state and bounded on bounded sets by an integrable function, so a solution that stays in a bounded set extends to the whole interval. That the equilibrium attracts every solution is supported by numerical observation and is stated as Remark 62.

##### Remark 62.

For constant inputs with Ω *>* 0 and *s*_*P*_ *>* 0, numerical solutions from every tried nonnegative initial state converge to the unique nonnegative equilibrium of the immune layer. Global attraction is not proved.

##### Proposition 63

(Direction of the chemotherapy effect). *Consider two runs on a finite horizon with the same initial immune state and the same* Φ *and* Ω, *without priming and without suppressor depletion, and with lymphotoxic exposures satisfying* 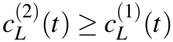 *for all t. Then the second run never increases any T-cell population or the effective immune pressure above the first, and at fixed drug kill it gives higher or equal survival to every visible genotype on a finite horizon*.

*Proof*. With priming off, Σ is the same input in both runs. The two right sides of the (*P, E, X, Z*) subsystem differ by (dep^(2)^ − dep^(1)^)*v*, which has a fixed sign on the nonnegative orthant because depletion is nondecreasing in exposure, and Theorem 23, with the clipping used in the proof of Proposition 61, orders the solutions. With *Y* independent of exposure the same order holds for *ρ*_eff_, and Theorem 23 applied to the backward equation orders the survivals.

##### Remark 64.

Priming or selective suppressor depletion can each raise *ρ*_eff_ under treatment, and then the direction is no longer fixed.

#### A.4.5 Scenario results

The values in this subsection compare schedules at scenario parameters, with fixed antigen, saturating immune kill and mouse and human rates combined, and they are not clinical risks.

Recovery finishes within the period when the dip stays at or above about 40% of the baseline level and fails when it falls to 25% or lower. The weakest depletion rate always recovers in time, the moderate rate does so only when depletion is close to linear, and rates of 0.5 per day and above never do, the case at 0.5 per day with *K*_*L*_ = 3 missing by one day.

At equal exposure, lymphodepletion raised the phase-mean survival of the drug-resistant visible genotype (1, 1, 0) by 2.4 to 3 times for near-linear depletion (*K*_*L*_ = 3), 12 to 17 times for *K*_*L*_ = 1 and 42 to 87 times for saturating depletion (*K*_*L*_ = 0.1), relative to the baseline model. Pulsing beat constant dosing for this genotype when depletion saturated at low concentration, and with *K*_*L*_ = 1 the order depended on Θ, since survival under pulsing was 0.0905 against 0.0681 for constant dosing at Θ = 21*/*8 and 0.0629 against 0.0681 at Θ = 10.9. In the baseline model, pre-existing immune-evading populations were unaffected by every immune arrangement to five digits, and with the dynamic immune compartment they changed by at most 0.24%.^18^

For the baseline model with prescribed immune pressure, an immune window of one unit placed at offset *t*_0_ after drug onset gave the lowest survival in the middle of the drug-free interval (*t*_0_ = 4) for both (0, 0, 0) and (1, 1, 0), at survival ratios of 1.07 and 1.27 relative to constant added pressure, so no offset of the window beat constant pressure. At background pressure 0.1 the best offsets were 4.5 and 2.5.

Under linear toxicity the best schedule in Table 9 comes from a scan of schedule families followed by local optimisation, so it is not shown to be global.

**Table 9.** Toxicity-constrained schedules. Phase-averaged de novo escape of fully sensitive cells, neutrophil transit time 88.7 hours, dose cap 6.4. Constraining a smoothed minimum instead gives two-bolus advantages of 2.14, 2.07 and 1.06 at 0.2, 0.3 and 0.5 with Θ = 21*/*8. Saturating suppression uses *EC*_50_ = 0.1 in model concentration units, about 3% of the peak of the reference pulse at 3.2, and *E*_max_ chosen so that the reference pulse gives a nadir of 0.2 (0.268 at Θ = 21*/*8 and 0.215 at Θ = 10.9). The two-bolus schedule is two equal pulses of duration 0.5 model units, half a period apart.

| Bone-marrow effect | Θ | Result at nadir limits 0.1 to 0.5 |
|---|---|---|
| Linear | 21/8 | Constant infusion best at 0.1, 0.2, 0.3 and 0.5 |
| Saturating | 21/8 | Two boluses per period better than constant by 1.535, 1.933 and 1.034 at 0.2, 0.3 and 0.5. At 0.1 the constraint does not bind, since no exposure lowers the nadir below 0.142 |
| Saturating | 10.9 | Constant better by about 1.6 × 10<sup>4</sup> at 0.3 and 3.2 at 0.5. Neither schedule reaches nadir 0.2 at the cap, where their best nadirs are 0.229 for constant infusion and 0.222 for two boluses |

For a single doxorubicin-like dose the nadir fell on days 7.8 to 10.1 with a transit time of 88.7 hours, across 24 combinations of kinetics and nadir depth. Over six 21-day cycles at equal exposure, with the slope set so that one bolus gives a nadir of 0.10, continuous infusion gave a nadir of 0.352 under a linear effect and 0.036 to 0.037 under a saturating effect. Under linear suppression at nadir 0.2, the neutrophil transit time allowed 1.34 times the mean exposure allowed by the leukocyte value.

### A.5 Numerical methods

Survival probabilities and weights come from integrating the backward equation (3) with the classical fourth-order Runge-Kutta method at step 0.02 or smaller, on a grid aligned with the dosing bins, and halving the step changed the results by less than 10^−6^ in relative terms. Periodic survival is the limit of backward integration over successive periods started from *u* = 1. Three conventions fix where survival is read. The start convention begins treatment at zero concentration and reads survival at time zero, the periodic convention reads it at the onset of a pulse on the periodic pharmacokinetic orbit, and the phase-averaged convention averages it uniformly over the start phase by the trapezoid rule. One-genotype comparisons use spectral quadrature with 2048 to 8192 points.

Optimal schedules are sought over 16 dosing bins per 8-unit period by sequential quadratic programming with exact complex-step gradients and tolerance 10^−12^, under a linear equality constraint on exposure per period, peak caps at every integration node and, where toxicity is limited, pointwise bounds at every node of the periodic neutrophil orbit. Each search starts from the constant schedule, a pulse at onset and three random schedules rescaled to the budget, drawn with seeds 7 and 11 across the searches. Sequential quadratic programming is a local method, so the schedules reported are the best found from these starts and are not certified to be global optima.

Simulations of the branching process use the Gillespie algorithm with thinning and estimate survival by exact conditional survival, with seeds 501 to 506 and 701 to 703, and two-phase compositions are sampled with seeds 9102 and 9103. The spatial model is discretised by the method of lines, the immune and bone-marrow equations are integrated with stiff solvers at relative tolerance 10^−10^ or finer, and all other computations are deterministic. Table 10 gives the values quoted in the main text.

**Table 10.**
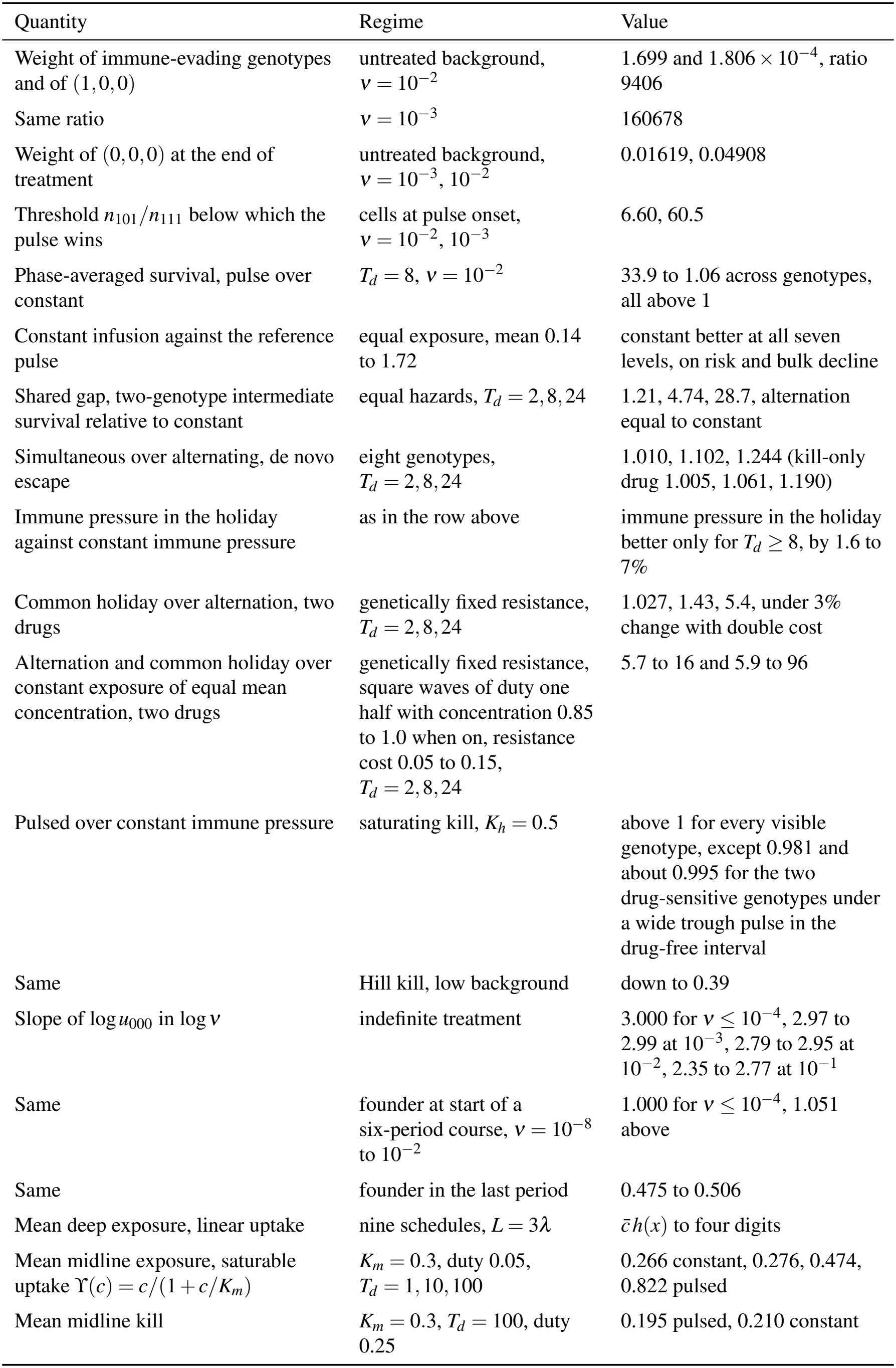
Numerical values quoted in the main text, at baseline parameters unless stated otherwise.

**Table 11.** Published settings, what the model predicts for each and the measurement that would be needed to test it. The reported effect sizes are not listed.

| Setting | Design | Model prediction | Missing measurement |
|---|---|---|---|
| Stopping tyrosine kinase inhibitors in chronic myeloid leukaemia (EURO-SKI) | Treatment stopped after different prior durations | Longer treatment leaves fewer residual cells and less relapse, reproduced in the crowding variant as a near-structural consequence of the model | Residual composition at the stop |
| Dose-dense adjuvant chemotherapy [7] | Two-weekly against three-weekly dosing with the same drugs and number of cycles | A benefit where kill is concave or most risk lies in cells present at the start, not reproduced in any variant | Baseline composition and kill curvature at fixed exposure |
| Bolus against infused doxorubicin in soft-tissue sarcoma [**?** ] | Adjuvant doxorubicin randomised to a bolus or a 72-hour infusion, with cardiac function and disease outcome both recorded | No prediction, because doxorubicin has no single kill rate to compare the arms with: its schedule dependence changes sign with the resistance mechanism of the cell line [**?** ], and bolus and continuous exposure trigger different cellular responses [**?** ] | A drug whose kill rate keeps its shape as the exposure lengthens, and arms matched on the dose received |
| Intermittent targeted therapy and androgen deprivation [3, 9, 20] | Intermittent groups received less drug than continuous groups | No equal-exposure contrast to predict | Exposure-matched groups and the concentration scale of oral drugs |
| Prostate PSA kinetics | Rates of PSA decline and regrowth | Fixes the time scale and kill potency | Drug elimination in real time |
| Neoadjuvant against adjuvant anti-PD-1 [27] | Same number of doses, three before surgery, with surgery about three doses later | Not modelled, since the model has no surgery | Progenitor and exhausted T-cell counts by group |
| Phased ipilimumab [22] | Each schedule compared only with chemotherapy alone at equal antibody dose | Outside the model, which treats anti-PD-1 blockade | A head-to-head comparison of the two schedules |
| Circulating tumour DNA series [1, 13, 26, 34] | Composition tracked without a schedule comparison | Composition orders relapse risk within equal burden, and one detected proportion does not fix both a detection threshold and the product of size and mutation rate | Schedule groups with composition recorded, and the assay detection threshold |

### A.6 Comparison with trials

Table 11 compares the direction of each published effect with the baseline model and three variants (crowding feedback from the bulk, drug resistance that partly confers immune evasion, and a range of resistance costs), none including the dynamic immune compartment. The targets are directions only, compared against a calibration fixed beforehand. Prostate PSA kinetics fixed the time scale of about 11 days per model unit and a kill potency, two parameters against two medians, so that value is a calibration rather than a test.

## Footnotes

1 We refer to Alarcon and Jensen’s work for the invasion analysis. Their model of a drug-protected quiescent cell type uses a dominant eigenvalue with left and right eigenvectors, although it does not use the term reproductive value or schedule

2 These studies provide context for the questions and are not evidence for our results

3 Radiotherapy fractionation follows the same logic through the *α/β* ratio [25], although periodic modulation of division can break simple averaging [8]

4 Moreno-Gamez and colleagues showed that regions reached by only one drug of a combination speed multidrug resistance, although they studied combination therapy in infections and not low-dose pockets in tumours

5 A review reported that cancer cells lose their ability to present antigens through the MHC class I but not their ability to grow [12]. In melanomas that relapsed after an initial response to anti-PD-1 therapy, Zaretsky and colleagues found a truncating mutation in the gene for beta-2 microglobulin that removed MHC class I from the cell surface [44]. The same review also describes natural killer cells killing tumour cells that have lost MHC class I, so the escape this trait confers is from the T-cell response rather than from the whole immune system

6 The size of this cost, given in Table 3, is a modelling choice rather than a measured value. Strobl and colleagues report that for tumours close to their carrying capacity a cost of resistance is not required for adaptive therapy to delay progression, and that cell turnover modulates how much the cost matters [**?** ]

7 Hafner and colleagues show that potency measured as a half-maximal concentration or a maximal effect depends on how many times the cells divide during the assay, and give metrics built on the growth rate instead [**?** ]. Shen and colleagues draw the same distinction for antiviral drugs, where potency at clinical concentrations is the log reduction rather than the inhibited fraction, and report that the slope of the curve separates drug classes [**?** ]

8 The doxorubicin-like drug combines doxorubicin plasma kinetics with docetaxel bone-marrow kinetics. Its predicted nadir at 8 to 10 days is compared with the doxorubicin label value of 10 to 14 days [30] but not fitted to it

9 In a meta-analysis of randomised trials in metastatic breast cancer, weekly docetaxel administration lowered grade 3 or 4 neutropenia (relative risk 0.16) and febrile neutropenia (0.21) relative to three-weekly dosing, with no significant difference in progression-free survival [40]

10 Halle and colleagues are cited as an analogous case in virus-infected mice, where infected cells contacted by more than two cytotoxic T cells were more likely to die. They did not measure tumour-cell kill against effector density.

11 The two-drug figure moved by about 3% or less with the cost of double resistance.

12 Computations suggest the shift is at most about the rare mass per site divided by the local cell number, a bound we have not proved, and that this fraction does not shrink as the tumour grows at fixed *ν*

13 This needs every intermediate genotype to be strictly subcritical in the long run after treatment, and for the lower bound the entry path must have probability of order *ν* per step and the bulk must stay present. Establishment means survival forever under a fixed post-treatment environment or reaching a fixed number of target cells before the horizon, and these are different events

14 The floor assumes that kill rises and division falls with local concentration, that every admissible concentration lies below the field set by the maximal tolerated dose, that immune pressure has a known upper bound and that division is positive at every site. The proof covers finitely many sites and the width threshold of the region while the continuum version is only sketched (Appendix A.3.5)

15 For doxorubicin, a fall of concentration to half the perivascular level at 40 to 50 *µ*m in mouse tumours and a human xenograft [32] corresponds to a penetration length of 58 to 72 *µ*m

16 The transit time is a docetaxel value from a secondary source [33]

17 At a glioma-like motility of 1.3 × 10^5^ *µ*m^2^ per day this gives the 1.8 mm half-width noted in Section 3.5.2. The value only illustrates the scale, since the motility is from glioma and the growth rate is uncalibrated.

18 Between progenitor caps of 1 and 20, establishment probabilities changed by at most about 30% in the schedule comparisons and by up to 37% in the antibody lead-in groups, although mean effector density changed about tenfold, because immune kill saturates.

